# Mapping Extracellular Vesicle Communication Across Human Single-Cell Atlases with EVChat

**DOI:** 10.64898/2026.12.08.772438

**Authors:** Amir Asiaee, James P. Long, Heather H. Pua

**Affiliations:** Department of Biostatistics, Vanderbilt University Medical Center, Nashville, TN, USA; Department of Biostatistics, The University of Texas MD Anderson Cancer Center, Houston, TX, USA; Department of Pathology, Microbiology and Immunology, Vanderbilt University Medical Center, Nashville, TN, USA; Center for Extracellular Vesicle Research, Vanderbilt University, Nashville, TN, USA

**Keywords:** extracellular vesicles, exosomes, proteomics, intercellular communication, tumor microenvironment, single-cell atlas, fetal bovine serum

## Abstract

Identifying the cellular targets of extracellular vesicles (EVs) is essential to understanding their effects in health and disease, yet general tools to predict signaling from measured EV proteomes are lacking. We developed EVChat to compute ligand–receptor compatibility scores (*Z*) between EV proteomes and 656 healthy human and 47 lung-tumor cell types from CELLxGENE using CellChatDB. Because EVs are acellular, EVChat separately evaluates EV ligand signaling to recipient receptors and EV receptor docking onto recipient ligands. Replacing whole-cell lysates with paired EV proteomes altered predicted targets across 73% of healthy cell types in bladder cancer (478/656, 5% FDR). Relative to parent cells, bladder EVs shifted toward endothelial (+6.2 replicate SD) and epithelial (+6.0 SD) cells and away from T and NK cells (− 8.4 SD). Full-panel rankings correlated across carcinomas (*ρ* = 0.77), although colorectal T/NK direction reversed on 27 shared pairs; bladder shifts persisted after depth matching and membrane restriction, and curated pairings exceeded shuffled pairings in discovery count. After controlling for bovine serum carryover, proteome depth, and EV marker enrichment, solid-tumor EVs favored macrophages over endothelium relative to non-tumor EVs (Δ*Z* = +2.75, *p* = 2.1 × 10^−5^). Conversely, primary human T-cell EVs predicted dendritic-cell docking that rose after activation (Δ*Z* = +7.21, attenuated by depth adjustment). EVChat provides an open-source framework to prioritize EV targets and receptors across proteomics datasets.

**Graphical Abstract:** EVChat scores extracellular vesicle (EV) mass-spectrometry proteomes against 656 human cell types in CELLxGENE in ligand-signaling and receptor-docking modes while controlling for bovine-serum homologs and a coupled proteome detection-depth and core-EV axis. Replacing whole-cell with EV proteomes alters predicted interactions across 73% of cell types in bladder cancer, with full-panel carcinoma EVs shifting away from T/NK cells and single-line SEC-purified leukemia EVs shifting toward them (colorectal polarity reverses on the 27 interactions shared across cohorts). In cross-lineage comparisons, solid-tumor EVs favor tissue macrophages over endothelium, whereas activated human T-cell EVs predict dendritic-cell docking (+7.21 *Z*-units; +3.23, *p* = 0.555 after adjusting for detected-gene depth).

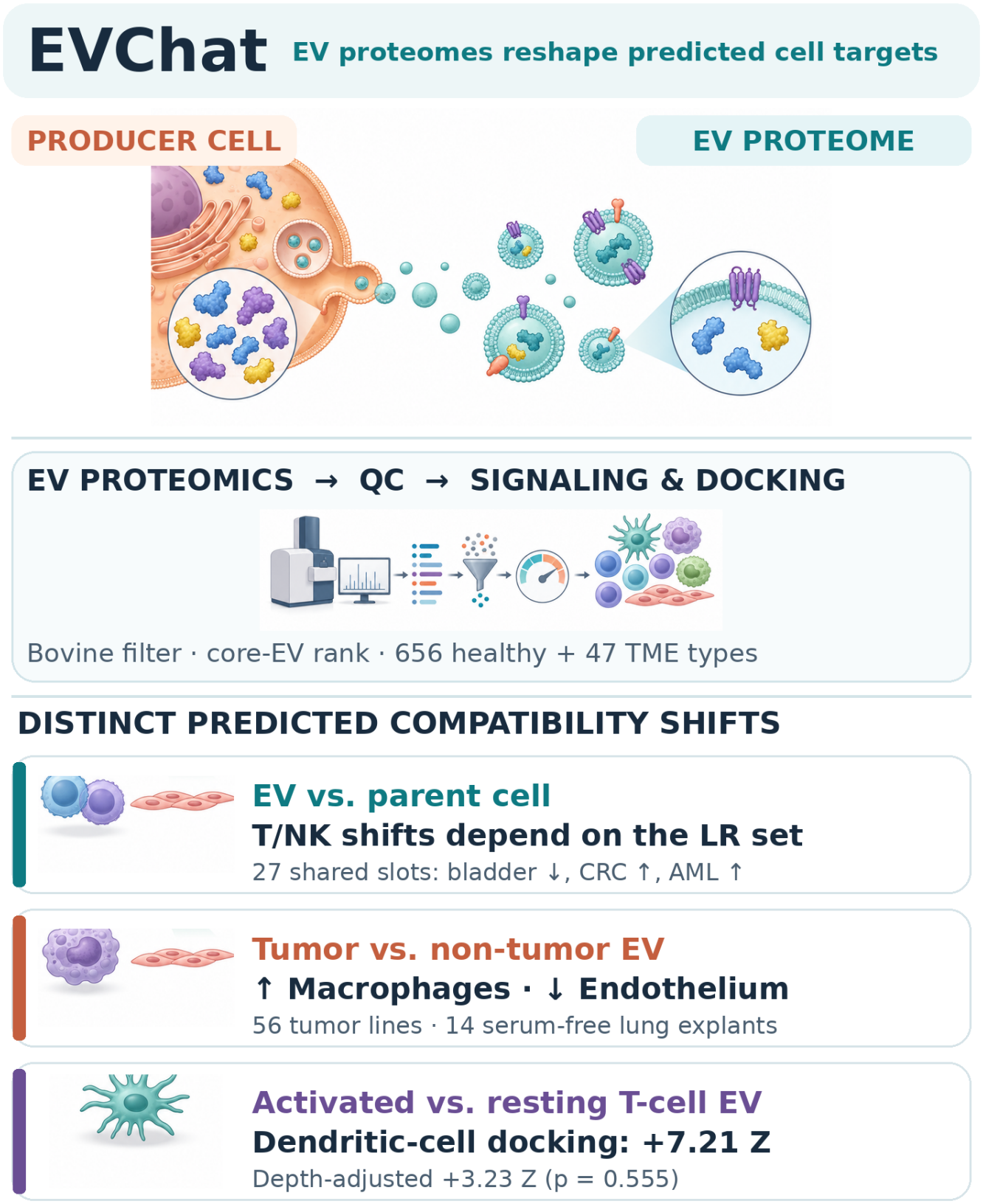

**Graphical Abstract:** Overview of EVChat multi-cohort EV versus cellular communication scoring and confounder resolution (displayed at reading scale; standalone 50 *×* 60 mm 300-dpi asset supplied separately for *JEV* TOC upload).

## 1 Introduction

Extracellular vesicles (EVs) are lipid bilayer enclosed particles that carry molecular signals between cells across tissues and biological fluids (Welsh et al., 2024; van Niel et al., 2022). Experimental studies show that EV communication depends strongly on the donor cell type and state. For example, epithelial tumor EVs condition vascular niches and reprogram macrophages (Hoshino et al., 2015; Rodrigues et al., 2019; Hoshino et al., 2020; Lin et al., 2024), whereas T-cell EVs activate immune responses by stimulating macrophages, eosinophils, and dendritic cells (Hansen et al., 2023; Bunn et al., 2025; Céspedes et al., 2022; Hu et al., 2026). Within these interactions, surface-exposed EV proteins mediate docking and receptor signaling on recipient cells, while luminal proteins act after vesicle uptake. Mass-spectrometry proteomics can now survey these protein cargos systematically. Yet robust bioinformatic frameworks that use complete EV proteomes to predict and statistically test candidate target cells across tissues are not available. These analyses are necessary to accurately predict EV communication and integrate EVs into larger cellular communication networks in the body.

Computational tools combined with single-cell transcriptomic atlases have made intercellular communication inference routine across both cancer biology and immunology. Standard cell–cell communication tools, such as CellChat, pair sender and recipient profiles with curated databases of ligand–receptor (LR) complexes to prioritize candidate partnerships (Jin et al., 2021; Troulé et al., 2025; Dimitrov et al., 2022; Türei et al., 2021). Newer extensions also accept single-cell surface-protein measurements alongside transcripts (Dimitrov et al., 2024; Villemin et al., 2026). Yet extrapolating these whole-cell predictions to released EVs requires an untested proxy assumption: that the relative abundance of signaling proteins is sufficiently preserved between a parent cell and its EVs to predict the same recipient cells. However, comparative proteomics shows that cellular and EV protein repertoires diverge sharply (Kowal et al., 2016; Jeppesen et al., 2019; Kugeratski et al., 2021; Morales-Sanfrutos et al., 2026; Rai et al., 2025). Although EV proteins originate from the donor cell, endosomal sorting and plasma-membrane budding package cargos selectively. In addition, technical factors compound this biological divergence. EVs isolated from cell culture routinely co-isolate residual fetal bovine serum (FBS) proteins from culture media that can confound predictions (Pham et al., 2021; Urzì et al., 2022; Morales-Sanfrutos et al., 2026). Samples may also vary in vesicle purity and yield. Consequently, accurately predicting EV signaling depends on which ligands are selectively exported, how abundant those ligands are relative to co-isolated and non-signaling proteins, and which receptors recipient cells express.

To address this need, recent studies have paired EV proteomes with single-cell data in focused settings, including atherosclerotic-plaque EVs scored against endothelial receptors (Raju et al., 2025) and senescent-cancer EVs linked to tumor-microenvironment immunity (Ziglari et al., 2025). Other efforts have scored curated cargo lists or targeted EV panels against selected tissue receptors (Ren et al., 2026; Ding et al., 2026; Kim et al., 2026). Each study addresses one disease or pre-selected tissue rather than offering a reusable organism-wide screen. Dedicated EV software tools likewise cover different slices of the problem. EV-COMM catalogs previously published EV interactions from the literature (Chen et al., 2024), while miRTalk and mirCCC infer vesicular microRNA signaling from transcriptomes (Shao et al., 2025; Chen et al., 2026), and EV-Net propagates bulk EV protein lists through intracellular pathways to predict downstream gene regulation after a recipient cell population has already been chosen (Torrejón et al., 2026). Just as CellChat enabled single-cell biology to screen communication partners systematically across whole tissue atlases (Jin et al., 2021), EV biology needs a general proteomics platform that screens any measured EV proteome across single-cell receptor atlases and tests whether vesicular predictions diverge from whole-cell proxies.

We therefore developed EVChat, a computational platform that scores bulk EV and cellular proteomes against single-cell receptor atlases to predict candidate recipient cells across tissues and disease states (Figure 1A). Because EVs are acellular particles rather than living communicating partners, EVChat evaluates two complementary signaling channels across curated LR complexes. In primary ligand-signaling mode, EVChat pairs EV ligands with recipient cell receptors. In complementary receptor-docking mode, EVChat pairs EV surface receptors with recipient counter-ligands, which may induce adhesion but are presumed not to signal on recipient cells. We evaluated EVChat in four stages. First, we tested whether EV proteomes predict different targets than their parent cells using EV preparations from ten cancer cell lines isolated by differential ultracentrifugation or size-exclusion chromatography (Lourenço et al., 2026; Heck et al., 2023; Blöchl et al., 2025) scored against 656 healthy human cell types in the CELLxGENE Census (CZI Cell Science Program et al., 2025). Second, we ran sensitivity checks to confirm that EV-versus-cell differences reflect vesicular signaling rather than measurement artifacts, including matching whole-cell protein counts to shallower EV depth (depth thinning), randomly shuffling LR pairings, and restricting ligands to membrane-anchored surface proteins. Third, we quantified and controlled two major cross-study confounders: bovine-serum carryover and a dominant axis combining proteome detection depth with canonical EV marker enrichment (Rodrigues et al., 2019; Hoshino et al., 2020). Finally, we applied this pipeline to compare EVs from distinct biological senders directly—contrasting solid-tumor EVs against non-tumor EVs across two CELLxGENE atlases, one healthy and one cataloging the primary lung-adenocarcinoma tumor microenvironment (TME). Then we tested whether EVChat generalizes beyond cancer to the immune system by scoring resting and activated primary human T-cell EVs (Hu et al., 2026) against the healthy atlas and comparing them with solid-tumor EVs. Together, these studies demonstrate that selective cargo packaging in EVs predicts distinct target interactions, and that EVChat provides a rigorous platform to interrogate EV communication across the body.

## 2 Results

### 2.1 EVChat Reveals That EV and Whole-Cell Proteomes Predict Different Communication Partners

To test whether replacing a producer cell’s proteome with its isolated EV proteome alters predicted target cells, we built the four-stage EVChat workflow (Figure 1A). First, within each sender sample, EVChat converts detected proteins to abundance percentile ranks (from 0 to 1), so samples of different proteome depth share a common scale, and applies proteome quality-control filters. Second, EVChat pairs sender proteins against curated human LR complexes in CellChatDB (Jin et al., 2021) (using the least abundant subunit for multi-protein complexes) in ligand-signaling or receptor-docking orientation. Third, EVChat integrates log-transformed recipient expression across 656 cell types (2,113 tissue-by-cell-type groups) in the CELLxGENE Census (CZI Cell Science Program et al., 2025). Fourth, EVChat computes communication scores and differential contrasts: it standardizes each ligand across samples within a cohort (or against an external reference) and each receptor across recipient groups, then measures whether a sender’s standardized ligand profile aligns with a recipient group’s standardized receptor profile better than expected by chance across all *P* LR pairs. Scaling that correlation by 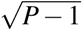 yields the LR compatibility score (*Z*), expressed in standard deviations above random LR pairing; note that EVChat scores physical LR pairing compatibility whether downstream signaling activates or inhibits the target cell. Alongside *Z*, we compute two complementary scores. Raw LR availability (*A*) averages ligand–receptor products directly to capture total cargo breadth. Relative LR log-specificity (*S*) subtracts each sender’s and recipient’s average log-availability to isolate relative preference without rewarding pairs absent in both sender and recipient. Group scores are averaged across tissues for each cell type. In paired cell-line datasets, we express each cell type’s EV-minus-cell difference in multiples of its pooled within-line replicate standard deviation across triplicate runs. We call this replicate-scaled effect size the *EV communication shift* (Δ). We test line-level shifts against zero via paired *t* tests and benchmark them against directional agreement across cell lines and between-line variation (equations in Materials and Methods and Section S1).

We first tested this workflow in a proteomics dataset profiling six human bladder cancer lines across triplicate differential ultracentrifugation (dUC; stepwise high-speed centrifugation) EV preparations and paired whole-cell lysates (36 samples total; Figure 1B) (Lourenço et al., 2026). After excluding a 642-symbol bovine-serum homolog list to remove culture-media carryover (evaluated systematically in Section 2.3), 455 LR interactions remained. Substituting EV proteomes for whole-cell lysates altered predicted communication across 73% of human recipient cell types (478 of 656) at a 5% Benjamini–Hochberg (BH) false discovery rate (paired *t* tests across the six lines; Table 1 and Figure 2A). Among these shifted cell types, 294 scored higher with EVs and 184 scored higher with whole cells. Across all 656 cell types, the median absolute EV communication shift reached 4.83 within-line replicate standard deviations (6.10 among significant cell types). Comparable shifts appeared before bovine-serum exclusion and under log-specificity *S* (Table 1). This EV-versus-cell shift also far exceeded biological heterogeneity among cell lines (Figure 2B). Overall, 64% of recipient cell types (420 of 656) shifted in the same direction across all six bladder lines, with a median pairwise Spearman correlation of *ρ* = +0.83 across lines. Comparing the average shift profiles of the two non-invasive luminal papillary lines against the four muscle-invasive lines gave even tighter agreement (*ρ* = +0.93, 94.1% directional agreement; 0.83 summarizes correlations between individual lines, whereas 0.93 compares subtype averages). Across significant discoveries, the EV-versus-cell shift exceeded the standard deviation of line-to-line differences on the same scale by 2.4-fold at the median (Figure 2B and Data S1).

**Figure 1:**
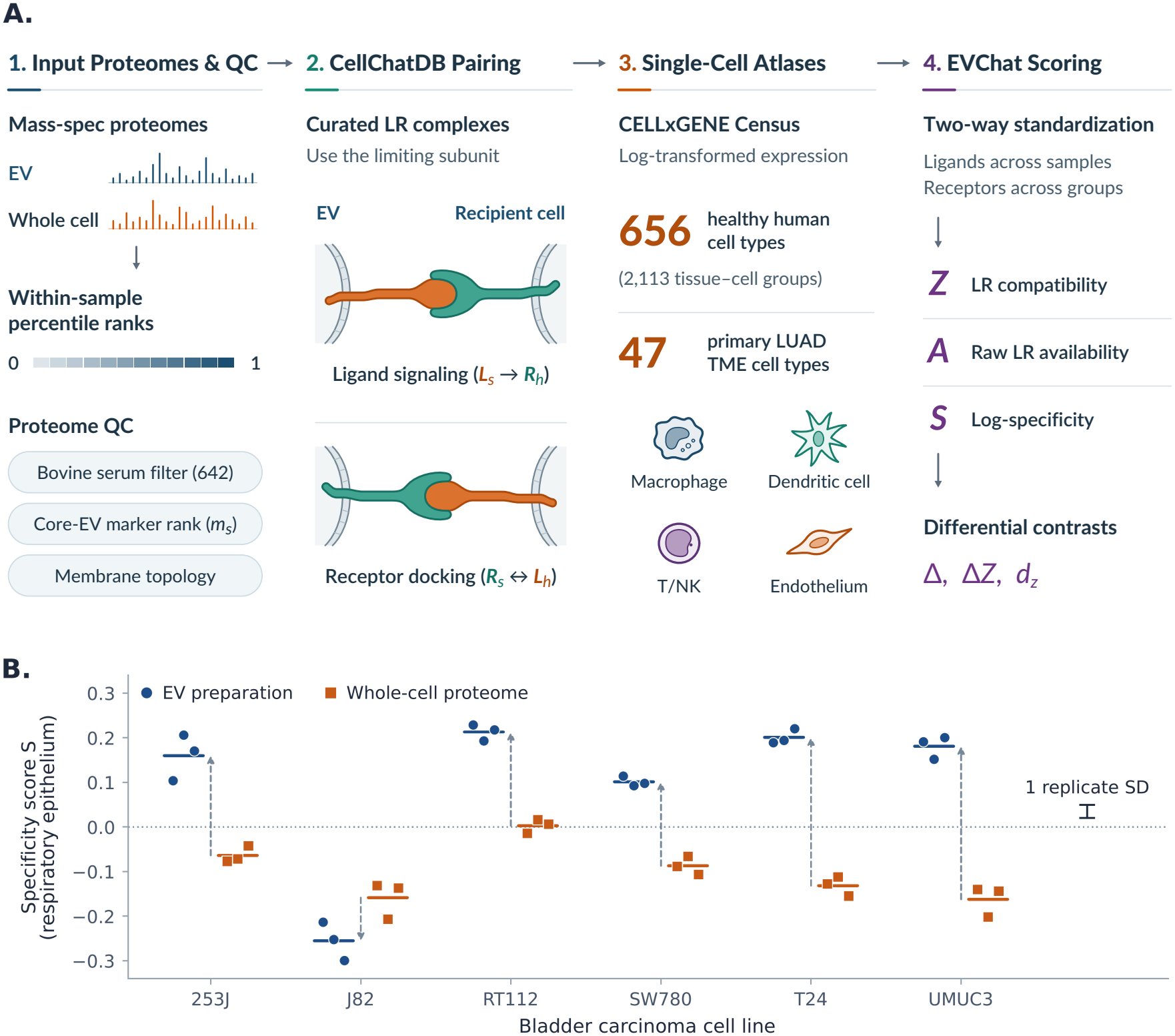
EVChat computational pipeline and replicate-scaled intercellular communication scoring. **A.** Step-by-step EVChat workflow. Stage 1 converts EV and whole-cell proteomes to within-sample abundance percentile ranks (0–1) and applies proteome quality-control filters (642-symbol bovine-serum exclusion, core-EV marker rank *m_s_*, and UniProt membrane topology). Stage 2 pairs sender proteins against curated CellChatDB LR complexes in two mirrored orientations between EV and recipient cell: primary ligand-signaling mode (*L_s_ →R_h_*, EV ligand to recipient receptor) and complementary receptor-docking mode (*R_s_↔L_h_*, EV receptor directly docking onto recipient counter-ligand). Stage 3 integrates log-transformed recipient expression across 656 healthy human cell types (2,113 tissue-by-cell-type groups) and 47 primary lung-adenocarcinoma TME cell types in the CELLxGENE Census. Stage 4 computes three complementary scores and differential contrasts (Δ, Δ*Z*, *d_z_*): LR compatibility (*Z*, via two-way standardization), raw LR availability (*A*, averaging unstandardized ligand–receptor products), and relative log-specificity (*S*, two-way centered log-availability). **B.** Single-recipient worked example from the Lourenço bladder carcinoma panel illustrating how within-line replicate noise is defined before all 656 recipient cell types are analyzed together in Figure 2: paired log-specificity scores *S* (455 LR interactions) for lower respiratory tract epithelial cells across all six bladder carcinoma lines, showing individual triplicate EV preparations (navy circles), triplicate whole-cell proteomes (orange squares), sample-type means (horizontal bars), line-specific EV-minus-cell shifts (dashed arrows), and 1 pooled within-line replicate standard deviation (SD, right bracket).

Because all six bladder lines came from a single cancer type and laboratory, we next tested whether the shift in targeting predictions between EVs and parental cells replicates in an independent cancer type and laboratory, even in a lower-powered (*n* = 3 lines) cohort. We analyzed proteomes from EVs prepared by dUC from three human colorectal carcinoma lines with paired whole-cell lysates in triplicate (18 samples total; Figure 2C) (Heck et al., 2023). Because only three cell lines provide limited statistical power for per-cell-type significance testing, only 4 of 656 colorectal cell types individually passed 5% BH (making the BH threshold line higher in Figure 2C than in bladder). Remarkably, however, across 266 LR interactions, the overall pattern of recipient cell-type shifts correlated strongly between these two biologically distinct carcinomas (*ρ* = +0.77, 88.3% directional agreement; Figure 2D and Table 2). Restricting to the 168 LR interactions shared by both cohorts raised agreement to *ρ* = +0.83 (95.1% directional agreement), whereas removing those 168 shared interactions left no positive correlation (*ρ* =-0.16; binary presence-versus-absence detection alone still recovered *ρ* = +0.75, Section S4). To investigate patterns of shared EV interactions across the 656 cell types, we grouped target cells into eight major lineages: endothelial, epithelial, fibroblast/stromal/muscle, myeloid, T and NK, B and plasma, neural and glial, and other. Across each cohort’s full interaction set, all eight lineages shifted in the same direction in both epithelial cancers (Figure 2F and Table S8). Specifically, carcinoma EVs gained predicted compatibility with endothelial (+6.2 SD in bladder, +3.9 SD in colorectal) and epithelial (+6.0 SD in bladder, +7.6 SD in colorectal) cells, while shifting sharply away from T and natural killer (NK) lymphocytes (-8.4 SD in bladder, -5.1 SD in colorectal). To confirm that pan-body averaging across 30 organs did not mask local tissue biology, we also examined the 14 tissue-specific cell groups of the healthy human urinary bladder itself: 11 of 14 groups shifted at 5% BH, reproducing the same vascular-versus-lymphocyte split with resident T cells as the sole negative shift (-5.8 SD) contrasting with gains in lymphatic endothelium (+9.2 SD) and urothelial layers (+4.6 to +6.8 SD).

The strong shift of carcinoma EVs toward endothelial and epithelial cells and away from T and NK cells was a striking observation. To test whether lymphocyte avoidance occurs in EVs from a tumor cell line of non-epithelial origin isolated by a different methodology, we analyzed acute myeloid leukemia (AML) EVs purified by size-exclusion chromatography (SEC) alongside paired parent MOLM-14 suspension cells (1,656 non-bovine genes, 62 LR pairs; Figure 2E, Table S14, and Data S6) (Blöchl et al., 2025). Similar to carcinoma cell lines, SEC-purified leukemia EVs diverged from parent cells across 77% of recipient cell types (506 of 656; median 10.39 SD), showing shifts toward endothelial cells and away from myeloid and B cells relative to parent cells (a parallel comparison against unfractionated conditioned medium is provided in Table S14 and Data S6). However, unlike epithelial carcinoma EVs, myeloid leukemia EVs shifted strongly toward T and NK lymphocytes relative to parent cells (+11.0 SD; Figure 2F). Recalculating all three EV-versus-cell comparisons strictly on the 27 LR interactions shared across bladder, colorectal, and AML kept bladder negative (-2.96 SD) and AML strongly positive (+14.83 SD), whereas colorectal reversed to positive (+5.59 SD; open diamonds in Figure 2F and Table S14). Thus, EV proteome-predicted interactions diverge sharply from parent cells across both dUC and SEC workflows, while cross-cohort T and NK direction depends on interaction coverage (lineage and isolation-method nuances are discussed in Section 3).

Finally, we checked two practical properties of EVChat scoring before moving to sensitivity controls. First, because cell types with broad receptor repertoires score high in raw availability *A* regardless of sender, subtracting each cell type’s baseline receptor breadth via *Z* or *S* is essential to expose relative EV-versus-cell preferences: across bladder lines, median EV-versus-whole-cell rank correlation was +0.94 for raw availability *A*, *−*0.55 for *Z*, and *−*0.24 for *S* (on 375 common pairs, external sender calibration changed the *Z* correlation from *−*0.48 to +0.14, Section S4.2). Second, because users may need to score a single newly profiled EV sample rather than a multi-line batch, standardizing each bladder profile individually against fixed ligand parameters from an external 108-profile human EV proteomics compendium (Hoshino et al., 2020) reproduced within-cohort EV-minus-cell contrasts closely (*ρ* = +0.94, 91.6% sign agreement; Section S1.7 and Table S17), confirming that EVChat can score individual new samples without re-running an entire cohort.

**Figure 2:**
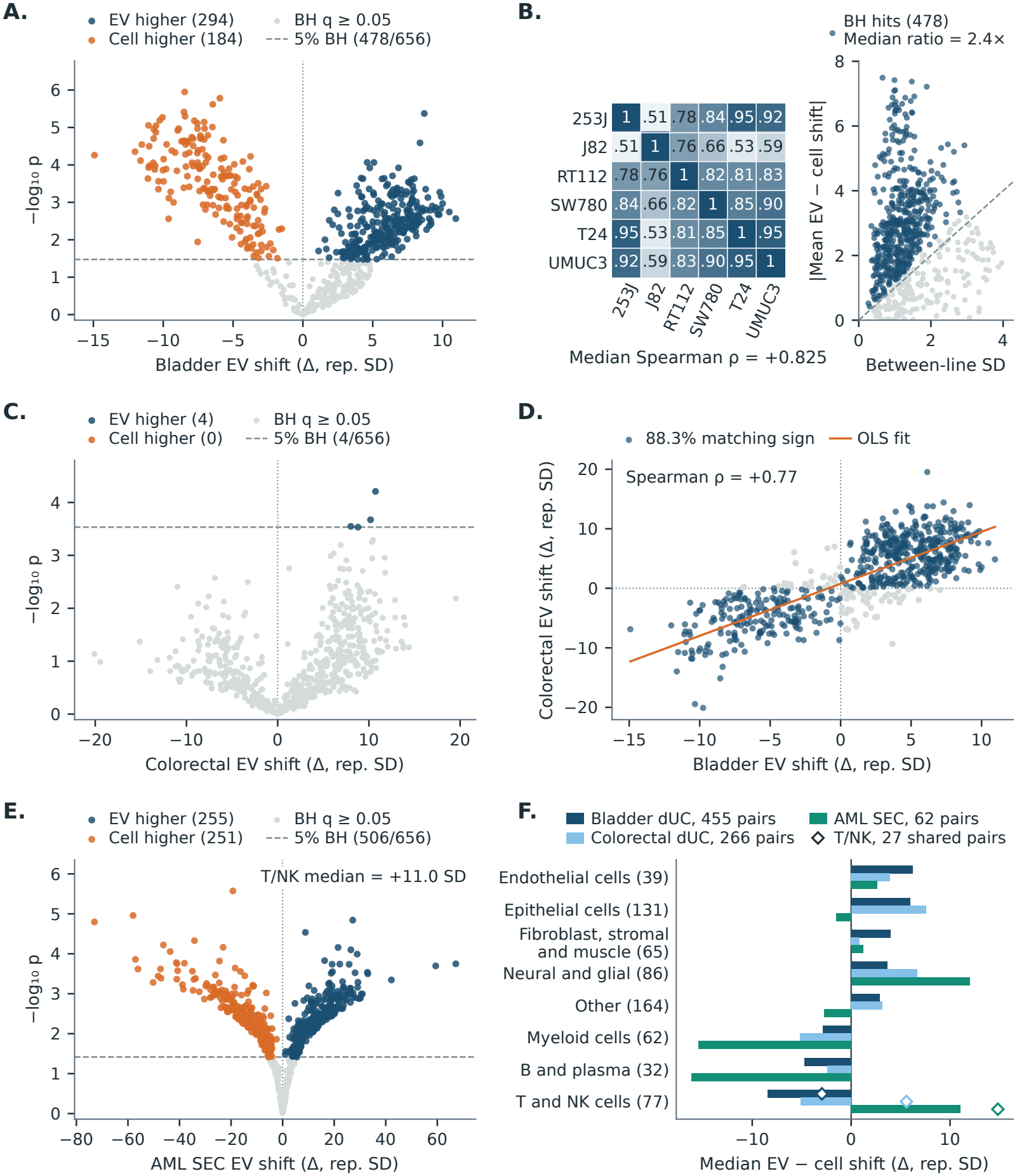
EV preparations diverge reproducibly from parent whole-cell proteomes across carcinoma and myeloid leukemia cohorts. **A.** Bladder carcinoma EV communication shifts (Δ, EV-minus-cell difference in *Z* divided by pooled within-line replicate SD) across all 656 CELLxGENE recipient cell types (455 bovine-excluded LR interactions; 478 of 656 [73%] pass 5% BH FDR: 294 higher in EVs in navy, 184 higher in whole cells in orange). **B.** Bladder line-to-line consistency and dominance over biological heterogeneity. Left: pairwise Spearman correlation matrix of line-specific shifts across the six papillary and muscle-invasive bladder lines (median off-diagonal *ρ* = +0.83, papillary-versus-invasive *ρ* = +0.93). Right: absolute EV-minus-cell shift versus between-line SD across all 656 recipients, showing that EV-versus-cell divergence exceeds between-line variation by 2.4-fold at the median across the 478 discoveries (dashed line *y* = *x*). **C.** Parallel EV-versus-cell volcano plot for the independent Heck colorectal carcinoma panel (three lines, 266 bovine-excluded LR interactions; 4 recipients pass 5% BH in this three-line cohort while preserving broad directional divergence). **D.** Cross-laboratory epithelial carcinoma replication between bladder and colorectal shifts across all 656 recipient cell types (Spearman *ρ* = +0.77, 88.3% matching sign in navy; orange line shows linear fit). **E.** Parallel EV-versus-cell volcano plot for size-exclusion-chromatography (SEC)-purified acute myeloid leukemia (AML) EVs versus parent MOLM-14 suspension cells (Blöchl panel, 62 LR interactions; 506 of 656 pass 5% BH, shifting strongly toward T and NK cells). **F.** Median EV-minus-cell communication shifts (Δ) across the eight major recipient lineages (cell-type counts in parentheses) for bladder dUC (navy), colorectal dUC (light blue), and AML SEC (teal). Open diamonds on the T and NK row mark EV-minus-cell medians recalculated strictly on the 27 interactions shared across all three cohorts (*−*2.96 bladder, +5.59 colorectal, +14.83 AML).

**Table 1:** Predicted communication shifts between paired EV preparations and whole-cell proteomes across filtering, depth, and scoring choices in the Lourenço bladder carcinoma panel. Shifted cell types report the count and percentage of CELLxGENE recipient cell types (of 656 tested) passing a 5% Benjamini–Hochberg threshold. Median |Δ| is the median absolute EV-minus-cell difference across all 656 cell types in pooled within-line replicate standard deviations. The final column reports significant cell-type counts when the source study’s High identification flag and replicate-completeness filter are omitted. Depth thinning summarizes 20 random whole-cell thinning draws matched to line-specific EV depth (430–455 interactions per draw; median 390.5 discoveries).

| Analysis | Score | Interactions | Shifted (%) | Median \|Δ\| | No High/comp. |
|---|---|---|---|---|---|
| All detected proteins | Standardized *Z* | 638 | 458 (70%) | 5.31 | 537 |
| Bovine-reference exclusion | Standardized *Z* | 455 | 478 (73%) | 4.83 | 498 |
| Detected in all 36 runs | Standardized *Z* | 16 | 454 (69%) | 4.44 | 447 |
| Per line & arm (≥ 1 rep.) | Standardized *Z* | 24 | 418 (64%) | 4.40 | 381 |
| Depth thinning (20 draws) | Standardized *Z* | 430–455 | 306–435 (med 390.5) | 2.58 | 446–496 |
| Bovine-reference exclusion | Specificity *S* | 455 | 447 (68%) | 4.51 | 426 |
| Membrane-anchored ligands | Standardized *Z* | 144 | 308 (47%) | 3.51 | 232 |
| Membrane-anchored ligands | Specificity *S* | 144 | 364 (55%) | 3.17 | 157 |

**Table 2:**
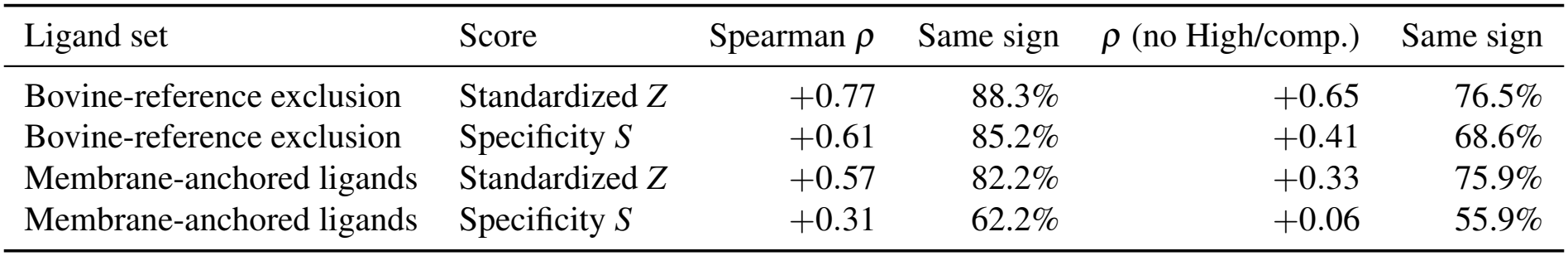
Cross-cohort replication of EV-minus-cell recipient shifts between the Lourenço bladder and Heck colorectal carcinoma panels. Spearman rank correlation (*ρ*) and directional sign agreement across all 656 shared CELLxGENE recipient cell types under standardized (*Z*) and specificity (*S*) scores, evaluated with the source-complete identification rule and without the bladder High identification flag and completeness step.

### 2.2 EV Communication Shifts Persist Across Depth, Randomization, and Membrane Sensitivity Analyses

Given the large shifts we observed between predicted EV and cellular communication, we next tested how five common technical challenges affect the computational analysis (Figure 3): shallower mass-spectrometry depth in EVs, low-confidence protein detections, correlated recipient cell types, generic receptor co-expression, and co-isolated soluble extracellular-matrix (ECM) proteins. Whole-cell lysates detected more total proteins than paired dUC EVs in both the Lourenço bladder (2.48-fold) and Heck colorectal (1.76-fold) samples (Figure 3A and Table S7). Despite this depth gap, bladder EVs and whole cells contained identical numbers of CellChatDB ligands (94 each, 76 shared; Figure 3A). To test whether lower total protein counts create artificial shifts, we randomly thinned each bladder whole-cell proteome to match its line’s mean EV protein count across 20 draws and re-ran EVChat. EVs still separated from whole cells across a median of 60% of recipient cell types (390.5 of 656; range 306–435; Figure 3B and Table S5). Matched whole-cell thinning across both cohorts retained a median cross-cohort correlation of *ρ* = +0.72 under uniform thinning and *ρ* = +0.50 under abundance-rank-weighted thinning (which preferentially drops low-abundance proteins) across 20 paired draws. To test whether shifts persist without missing values, we restricted ranking to the 383 proteins detected in all 36 bladder runs (16 LR pairs from BAG6, LAMC1, NAMPT, and PPIA). Even across those 16 universally detected pairs, 69% of cell types (454 of 656) still shifted; requiring at least one positive replicate per line and compartment (820 proteins, 24 LR pairs) yielded 64% (418 of 656; Table 1).

We also audited the bladder source study’s quality filter. That rule zeroes positive entries whose run-specific Found in Sample flag differs from High and requires quantification across all three replicates of at least one condition. Zeroing non-High entries removed 66,718 lower-evidence measurements (54.5% of positive EV entries versus 20.2% in whole cells), most of which were cross-run MS1 peak transfers— identifications carried over from another run without a confirming MS/MS fragmentation spectrum in that run (Cox et al., 2014) (Section S2). The High flag alone does not guarantee two peptide spectrum matches per retained run: 195 protein rows had fewer total spectra than twice their High-flagged runs, affecting two eligible sender ligands (COL4A3 and IL6). Removing those 13 interactions still left 472 of 656 discoveries. With the filter, 478 bladder recipient cell types shifted, compared with 498 without it (Table 1). We then asked whether applying this quality filter improved agreement with the independent colorectal cohort: bladder-to-colorectal correlation rose from *ρ* = +0.65 without the filter to +0.77 with it (Table 2).

We then checked whether correlated recipient cell types, multi-partner ligands, or interaction direction distorted the bladder results. Because the 656 human cell types share overlapping sets of receptors, we replaced standard BH adjustment with the conservative Benjamini–Yekutieli correction (Benjamini and Yekutieli, 2001), which still retained 40% of cell types (260 of 656). An exact nonparametric sign-flip test enumerating all 2^6^ = 64 line-sign combinations likewise retained the 64% of cell types (420 of 656) that shifted in the same direction across all six bladder lines (two-sided *p* = 2*/*64 = 0.031, *q* = 0.049). To verify that ligands with many receptor partners did not dominate rankings, we averaged recipient expression across all pairs sharing each unique sender ligand into one entry per ligand. Cell-type shift rankings remained nearly unchanged (*ρ* = +0.86; Table S17). As a directional check, we also ran EVChat in reverse receptor-docking mode, pairing bladder EV and parent-cell surface receptors against recipient partner ligands across the 390 eligible LR pairs. Strikingly, under standardized *Z*, reverse docking yielded zero significant EV-versus-cell shifts in bladder carcinoma (median |Δ| = 2.15, T and NK median −1.86 SD). On the exact same 390 pairs, however, complementary log-specificity *S* yielded 332 of 656 discoveries (median |Δ| = 3.14, T and NK median −6.27 SD; Table S11). Thus, while bladder carcinoma EV-versus-cell differences under *Z* arise primarily from EV ligands rather than EV receptors, scoring-rule sensitivity under *S*—and strong receptor-docking signals in primary human T-cell EVs (Section 2.5)—shows that vesicular receptors can still mediate context-dependent docking.

To verify that curated biological LR pairings add information beyond broad proteome differences, we performed two 499-draw within-class randomization tests (Table 3 and Figure 3B). Holding the measured proteomes and single-cell atlas fixed, we first reassigned recipient receptors randomly across sender ligands within each CellChatDB signaling class (secreted, ECM–receptor, or cell–cell contact). Because EVs and whole cells already differ globally across those three classes, shuffling individual receptor assignments within signaling class still produced a substantial class-level signal (47% shifted cell types, wide 95% null range 0–470, and cross-cohort *ρ* = +0.62 across the 168 shared pairs). By contrast, shuffling freely across all classes dropped bladder discoveries to a median of 8.1% (53 of 656 cell types) and cross-cohort agreement to *ρ* = +0.43. Curated CellChatDB pairings outperformed individual-pair shuffles on all five reported endpoints (all *p ≤* 0.020; Table 3). They raised bladder discovery count (73% versus 47% shuffled median), median shift (4.83 versus 3.46 SD), and six-line unanimity (64% versus 42%), as well as shared-set cross-cohort replication (*ρ* = +0.83 versus +0.62, 95.1% versus 75.3% directional agreement). To account for receptors repeated across multiple pairs, we also ran a stricter receptor-bundle null that permuted intact receptor-complex bundles within strata defined by class and receptor multiplicity (how many ligands share each receptor). Curated pairings stayed above this receptor-bundle null for bladder discovery count (*p* = 0.006), six-line unanimity (*p* = 0.014), shared-set cross-cohort *ρ* (*p* = 0.034), and directional agreement (*p* = 0.002). However, the bladder median shift lost significance at *p <* 0.05 (*p* = 0.072; Table 3). Specific biological LR pairing therefore adds information beyond broad class-level divergence, though effect-size magnitude is more sensitive to receptor multiplicity (receptors shared across multiple ligands).

**Table 3:** Information content of curated CellChatDB LR pairings versus 499 within-class randomized pairings. Measured EV and cellular proteomes from the Lourenço bladder and Heck colorectal panels and CELLxGENE recipient profiles are held fixed while recipient receptors are randomly reassigned within secreted, ECM–receptor, and cell–cell contact classes. Slot *p* permutes slots independently (with Slot med. and Slot 95% summarizing independent-slot draws); Bundle *p* permutes whole receptor-complex bundles within class and multiplicity (bundle-null 95% interval for bladder median |Δ| is 3.09–5.22). Cross-cohort rows evaluate the 168 LR interactions shared by both carcinoma cohorts under matched permutations.

| Analysis (# LR pairs) | Summary metric | Curated | Slot med. | Slot 95% | Slot *p* | Bundle *p* |
|---|---|---|---|---|---|---|
| Bladder (455) | Significant cell types | 478 (73%) | 309 (47%) | 0–470 | 0.016 | 0.006 |
| Bladder (455) | Median \|Δ\| (rep. SD) | 4.83 | 3.46 | 2.40–4.77 | 0.020 | 0.072 |
| Bladder (455) | Unanimous across 6 lines | 420 (64%) | 273 (42%) | 139–403 | 0.016 | 0.014 |
| Cross-cohort (168) | Spearman *ρ* | +0.83 | +0.62 | 0.15–0.81 | 0.008 | 0.034 |
| Cross-cohort (168) | Directional agreement | 95.1% | 75.3% | 51.4–89.2% | 0.002 | 0.002 |

To separate integral surface proteins from soluble secreted factors and co-isolated ECM proteins in the bladder EV dUC pellets, we compared three nested ligand filters (Table S4 and Figure 3C). These spanned all 455 non-bovine pairs, 272 pairs after removing the 183 ECM-class pairs, and 144 pairs restricted to UniProt-reviewed transmembrane or GPI-anchored (membrane-tethered) proteins. The membrane filter also removed 128 non-ECM pairs (110 secreted-signaling and 18 non-transmembrane cell–cell-contact pairs). Cutting from 455 to 144 pairs lowers statistical power (retaining 47% of cell types on full unthinned proteomes), so we compared median EV communication shifts across all eight recipient lineages. Removing the 183 ECM-class pairs alone cut epithelial gains from +5.96 to +1.87 SD while reducing endothelial gains more modestly from +6.23 to +5.04 SD. Further restricting to the 144 membrane-anchored pairs reduced epithelial gains to +1.80 SD and endothelial gains to +3.31 SD, showing that both ECM-class and additional non-ECM ligands contribute to EV communication enrichment for these two cell types. By contrast, transmembrane and GPI-anchored EV ligands increased stromal gains (+4.0 to +5.5 SD). They also preserved strong T and NK lymphocyte avoidance (− 8.41 all pairs, −7.80 without ECM, and −6.81 SD membrane-only; Table S8).

Finally, we checked whether any single abundant ligand drove the shift in interaction networks by summing signed per-pair shift contributions per sender ligand within each of the 14 healthy urinary bladder cell groups (Figure 3D and Data S5). Shifts proved broadly distributed across dozens of ligands. Aggregated at the ligand level, the inhibitory checkpoint ligand HLA-E accounted for the largest maximum single-ligand share across any bladder group at 11.03% (in urinary bladder T cells), followed by TGFB1 at 8.96%. Evaluated at the individual LR-pair level, no single pair exceeded 4.40% (TGFB1–TGFBR1/TGFBR2 in dendritic cells, with HLA-E at 2.29%).

### 2.3 Bovine Serum Carryover and a Proteome Detection-Depth / Core-EV Axis Confound Cross-Sample EV Analyses

Having used EVChat to show that EVs and their parent cells differ in predicted communication partners (Sections 2.1–2.2), we next wanted to compare the communication potential of EVs across diseases and cell lines. In order to directly compare EVs prepared from different sources or laboratories, we needed to test two routine experimental confounders that can distort protein abundance ranks and downstream target predictions (Figure 4): residual fetal bovine serum (FBS) proteins and a shared global trend linking proteome detection depth with mean within-sample EV detection, defined by a literature-curated canonical 17-marker core-EV panel (MISEV2023/canonical EV biogenesis markers ranked within each sample; full list in Materials and Methods, rank diagnostics in Table S14).

**Figure 3:**
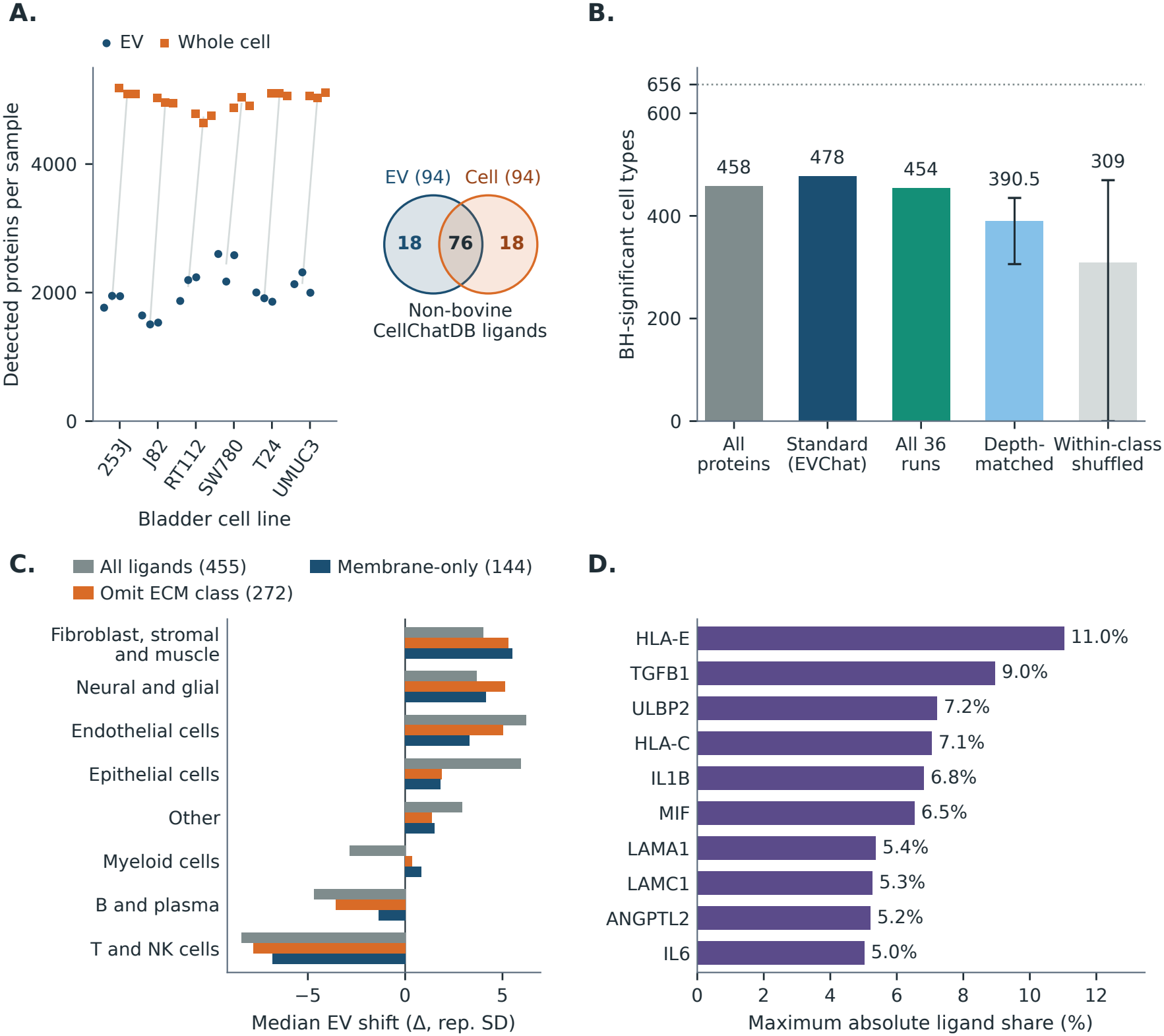
EV-versus-cell divergence survives proteome-depth and receptor-randomization controls while ECM removal and membrane-only scoring separate surface contacts from soluble cargo. A. Left: detected gene-level proteins per triplicate EV preparation (navy circles) and whole-cell lysate (orange squares) across six bladder carcinoma lines. Right: Venn diagram of non-bovine CellChatDB ligands detected in bladder EVs (94) and whole cells (94), showing 76 shared ligands alongside 18 EV-only and 18 cell-only ligands. B. Recipient cell types differing at 5% BH FDR (of 656) under standardized score *Z* across all detected proteins (458, 70%), the standard bovine-excluded EVChat workflow (478, 73%), strict complete cases detected in all 36 runs (454, 69%; 16 interactions), 20 random whole-cell depth-matched thinning draws (median 390.5, 60%; whiskers show range 306–435), and 499 within-class shuffled LR pairings (null median 309, 47%; whiskers show wide central 95% range 0–470). **C.** Median EV communication shifts (Δ, in pooled within-line replicate SDs) across the eight major recipient lineages for all ligands (455 non-bovine LR pairs, gray), omitting the 183 ECM-class pairs (272 pairs, orange), and restricting to 144 UniProt transmembrane or GPI-anchored surface-ligand pairs (navy), showing persistent T and NK avoidance while separating ECM-driven epithelial drops from non-ECM endothelial drops. **D.** Breadth check showing the top ten bladder ligands ranked by each ligand’s maximum aggregated percentage share of total absolute EV communication shift across the 14 healthy urinary bladder tissue cell types, led by HLA-E (11.0%) and TGFB1 (9.0%).

Standard human proteomics pipelines strip generic laboratory contaminants such as keratins and trypsin. However, conserved bovine serum proteins share identical short tryptic peptides with their human orthologs. In human-only database searches, those cow peptides map onto human gene symbols unless checked against a species-resolved bovine reference. Although the Lourenço bladder lines were cultured in FBS pre-spun at 100,000 × *g* to remove cow EVs (Lourenço et al., 2026), residual soluble serum proteins can still co-isolate with vesicles. In the bladder panel, 37 of 149 detected CellChatDB ligands matched the 642-symbol experimental bovine serum catalog derived from species-resolved proteomics by Morales-Sanfrutos et al. (2026). Within the sender proteomes, those 37 bovine-matching ligands ranked near the top of EV preparations relative to whole cells (mean percentile rank 0.66 versus 0.20). By contrast, the remaining 112 ligands showed minimal inflation (0.24 versus 0.20; Figure 4A and Table S6). Thirty-three of the 37 bovine-matching ligands ranked higher in EVs, led by matrix and complement proteins THBS1, FN1, VTN, and C3 at rank 0.99 (the top 1% abundance ceiling). Because human-only searches identify gene-symbol homologs rather than peptide species, we excluded detected proteins whose gene symbols matched the 642-symbol bovine-serum homolog catalog from downstream scoring. That filter pruned 183 of the 638 starting LR interactions (leaving the 455 pairs analyzed in Section 2.1), removing mainly ECM–receptor pairs that otherwise inflate predicted endothelial and stromal adhesion (Table S4).

To test whether these 37 ligands still pile up at the top of EV proteomes when cow serum is absent, we examined EVs purified from 14 paired human lung tumors and adjacent-normal lung explants cultured in serum-free medium (Hoshino et al., 2020). Although whole lung tissue explants differ biologically from cultured bladder lines (and endogenous matrix binding can vary by tissue), they provide a serum-free ceiling check. Across these explants, 455 of the 642 bovine catalog symbols and 32 of the 37 ligands identified in the serum-containing bladder tumor set remained detected from endogenous human orthologs, but the 0.99 serum-culture EV rank ceiling vanished. Across all 32 orthologs, mean EV abundance rank was 0.39 in tumor and 0.49 in adjacent-normal explants (Figure 4B). THBS1 illustrates the loss of the 0.99 bladder EV rank ceiling (averaging 0.32 in tumor versus 0.19 in adjacent normal), whereas cartilage oligomeric matrix protein (COMP) illustrates sparse detection in serum-free explants (1 of 14 tumor and 0 of 14 adjacent-normal explants; mean rank 0.035 versus 0.000). Because human blood plasma shares many circulating proteins with the bovine serum catalog, we also tested this exclusion filter on blood-plasma EVs from 13 mesothelioma patients versus 3 healthy controls across the 656 recipient cell types (Hoshino et al., 2020). Excluding the 642 symbols cut 5% BH discoveries from 9 to 0 under an equal-variance *t* test and from 7 to 4 under Welch’s unequal-variance *t* test, with only one predicted recipient cell type (pancreatic D cell) shared between the two Welch analyses before and after filtering (Section S6.2). In shallow plasma EV profiles, abundant circulating blood proteins can therefore alter apparent disease-specific vesicle signaling unless explicitly screened.

A second major confounder emerged when comparing EV proteomes across distinct cell lines: a dominant *proteome detection depth / core-EV axis* drove global proteomic variation. We evaluated 18 dUC runs across six human MDA-MB-231 breast cancer sublines selected in mice to metastasize to brain, lung, or bone in the Rodrigues panel (Hoshino et al., 2015; Rodrigues et al., 2019), alongside 108 human tumor and non-tumor EV cell-line profiles in the Hoshino compendium (Hoshino et al., 2020). In the Rodrigues panel, the first principal component (PC1) of EV protein ranks centered across runs explained 42.0% of total variance (Figure 4C). PC1 tracked proteome detection depth closely (*r* = +0.986, with detected protein count alone explaining 41.1% of centered rank variance) and correlated strongly with the mean within-sample rank of 16 canonical core-EV markers from our 17-marker panel (including CD9, CD81, CD63, SDCBP, and PDCD6IP; full list in Materials and Methods; *r* = +0.900 across 18 runs, explaining 35.3% of total centered rank variance, and *r* = +0.906 across six subline means). Recomputing PC1 strictly on the 862 non-marker proteins preserved this trend (41.5% variance, *r* = +0.888 with the excluded marker score), and 2,230 of 5,000 random 16-gene panels (44.6%) matched or exceeded the canonical panel’s absolute correlation with full PC1 (Table S14). These measurements therefore capture a coupled detection-depth and core-EV trend rather than isolating vesicle purity or yield independently of depth. Across all 108 Hoshino lines, core-EV marker rank similarly tracked proteome detection depth (*r* = +0.47, *p* = 2.4 × 10^−7^; Figure 4D).

To control this coupled depth and core-EV variation in cross-line comparisons, we include each sample’s mean core-EV marker rank as a covariate in our two-group comparisons (Methods) and aggregate technical runs to independent cell lines. Ignoring either covariate or technical replication inflates apparent organ-tropism hits. Comparing the two brain-tropic versus four other sublines across the 18 Rodrigues samples (Rodrigues et al., 2019), an unadjusted protein-level test yielded 81 apparent brain-tropic EV proteins at 5% BH, whereas adjusting for core-EV marker rank cut that count to 8 proteins. Averaging triplicate runs within each of the six independent sublines left zero significant proteins under both an unadjusted *t* test (minimum BH-adjusted *q* = 0.233) and core-EV-adjusted linear regression (minimum *q* = 0.554; Figure 4E). With only six independent sublines (two brain-tropic versus four others), statistical power is limited and the zero discoveries leave brain-tropic differences unresolved (only 15 group assignments are possible, bounding exact permutation tests at *p* = 1*/*15 = 0.067). Applying EVChat to the same 18 runs likewise produced zero brain-tropic recipient hits. In the parallel contrast of two lung-tropic versus four other sublines, apparent EVChat hits dropped from 352 (18 runs unadjusted) and 331 (core-EV adjusted) to 5 of 656 recipient cell types passing 5% BH in the unadjusted subline-means *t* test (Section S6.1). We therefore apply bovine-homolog exclusion, core-EV covariate adjustment, and cell-line-level inference to all cross-line communication comparisons below (Section 2.4 and Table S15).

### 2.4 Solid-Tumor EVs Preferentially Favor Macrophages Over Endothelium

Applying this confounder-controlled EVChat pipeline, we next asked which recipient cell types solid-tumor EVs favor relative to non-tumor EVs (Figure 5 and Table S15).

We compared EVs from 56 distinct tumor cell lines against 11 primary or immortalized non-tumor human EV sources (including mammary and intestinal epithelial profiles, three fibroblast profiles, LP-9 mesothelial cells, and HEK293 cells) across the 656 healthy cell types (obtained by averaging duplicate runs across the 108 Hoshino profiles; Data S7). After bovine exclusion, 800 LR interactions and 10 core-EV markers remained (using all 17 markers as a sensitivity check left results virtually unchanged; Materials and Methods and Section S6.2). Because these lines are unpaired, we report core-EV-adjusted differences between tumor and non-tumor groups in standardized compatibility units (Δ*Z*) rather than scaling by within-line replicate noise. Relative to non-tumor EVs, pan-cancer tumor EVs showed significant enrichment (Bonferroni *p <* 0.05) toward tissue-resident phagocytes, led by central nervous system macrophages (Δ*Z* = +3.07), Kupffer cells (liver-resident macrophages, +2.10), and microglia (brain-resident macrophages, +2.04). In this 56-line contrast, lymphatic (−2.21) and blood-vessel (−0.88) endothelium scored lower than in non-tumor EVs (Figure 5A, left, and Table S15). Focusing on the 52 non-hematopoietic solid-tumor lines and contrasting each sender’s mean score across 20 macrophage-related cell types minus its mean across 33 endothelial cell types yielded an adjusted tumor-minus-control difference of +2.75 *Z*-units (*p* = 2.1 × 10^−5^; Figure 5A, right). When we restricted the comparison to the 16 core epithelial carcinoma lines versus the 11 non-tumor controls, predicted compatibility remained elevated for general macrophages (Δ*Z* = +2.15) and neutrophils (+2.35). Checking raw LR availability *A* confirmed that non-tumor EVs carried higher total ligand–receptor availability overall, so tumor EVs shift their relative ligand mix toward phagocytes rather than exporting more total ligands. Merging same-donor non-tumor profiles (11 to 8 distinct sources) left all 656 healthy-atlas contrasts virtually unchanged (*ρ* = +0.99; Section S6.2).

We next examined how changes in the target tissue could alter predicted EV communication axes by scoring EVs from the seven human non-small-cell lung carcinoma (NSCLC) cell lines in this dataset against the 11 non-tumor sources using single-cell data from 47 primary lung adenocarcinoma (LUAD) cell types from the tumor microenvironment (TME) (CZI Cell Science Program et al., 2025) (Data S7b). In unadjusted comparisons, predicted communication differed across 55% of TME cell types (26 of 47 at 5% BH: 13 gains and 13 losses). Alongside myeloid dendritic cells, NSCLC EVs gained strong unadjusted compatibility with TME NK cells (Δ*Z* = +7.39, *q* = 0.0079) and infiltrating CD8^+^ T cells (+6.72, *q* = 0.014), whereas endothelial and smooth-muscle compartments declined (Figure 5B). The top NSCLC-to-TME lymphocyte drivers included inhibitory checkpoint pairs (HLA-E–CD94/NKG2A and PVR/NECTIN2–TIGIT; Figure 5D) alongside ICAM1 and HLA class I ligands. Adjusting for core-EV marker rank preserved the overall rank order (*ρ* = +0.953, 42 of 47 [89.4%] matching sign), but cut BH discoveries from 26 to 2. Both remaining discoveries were negative: lymphatic vessel endothelial cells ( −1.92) and tracheobronchial smooth muscle ( −3.28, both *q* = 0.043). By contrast, NK cells (+6.74, *p* = 0.047, *q* = 0.125) and CD8^+^ T cells (+5.39, *p* = 0.107, *q* = 0.194) lost BH significance (Table S15). Moreover, running the same unadjusted seven-NSCLC versus 11-control contrast on the healthy-lung reference (191 lung cell types) already produced BH-significant gains for NK cells (+7.73, *q* = 0.0096) and CD8^+^ T cells (+7.22, *q* = 0.019), with positive HLA-E–CD94/NKG2A and PVR/NECTIN2–TIGIT contributions in both atlases (Figure 5D). These cell-line checkpoint compatibilities are therefore not unique to the tumor-state atlas.

Third, we matched tumor and non-tumor EVs within the same organ and patient without cell-line passaging or culture serum. We scored 14 paired EV samples from resected LUAD and adjacent-normal surgical lung explants collected from serum-free medium across the same 47 LUAD TME cell types (Data S8). For these paired patient samples, we computed within-patient LR log-specificity shifts (*S*) summarized by the paired standardized effect size (*d_z_*, mean tumor-minus-normal difference divided by patient-to-patient SD). At *n* = 14 patients, zero of 47 individual cell types passed a 5% BH threshold (*q ≥* 0.33), so we examined exploratory directional trends. Elicited macrophages ranked highest (*d_z_* = +0.64, elevated in 12 of 14 patients [86%]), followed by B cells (+0.58), conventional dendritic cells (+0.57), and alveolar macrophages (+0.56) in tumor versus adjacent-normal tissue EVs. By contrast, pulmonary artery endothelium (−0.60) and alveolar type 1 fibroblasts (−0.62) declined (Figure 5C). Directly contrasting the three macrophage-related cell types against the six endothelial cell types across the 14 patient pairs yielded *d_z_*= +0.53 (9 of 14 positive, *p* = 0.0675). Although non-significant, this trend aligns directionally with the cell-line macrophage-over-endothelium shift. Explant shifts for NK cells (*d_z_* = +0.31, 9 of 14 positive, *q* = 0.48) and CD8^+^ T cells (*d_z_* = +0.25, 9 of 14 positive, *q* = 0.55) were weak and non-significant (Figure 5C–D).

**Figure 4:**
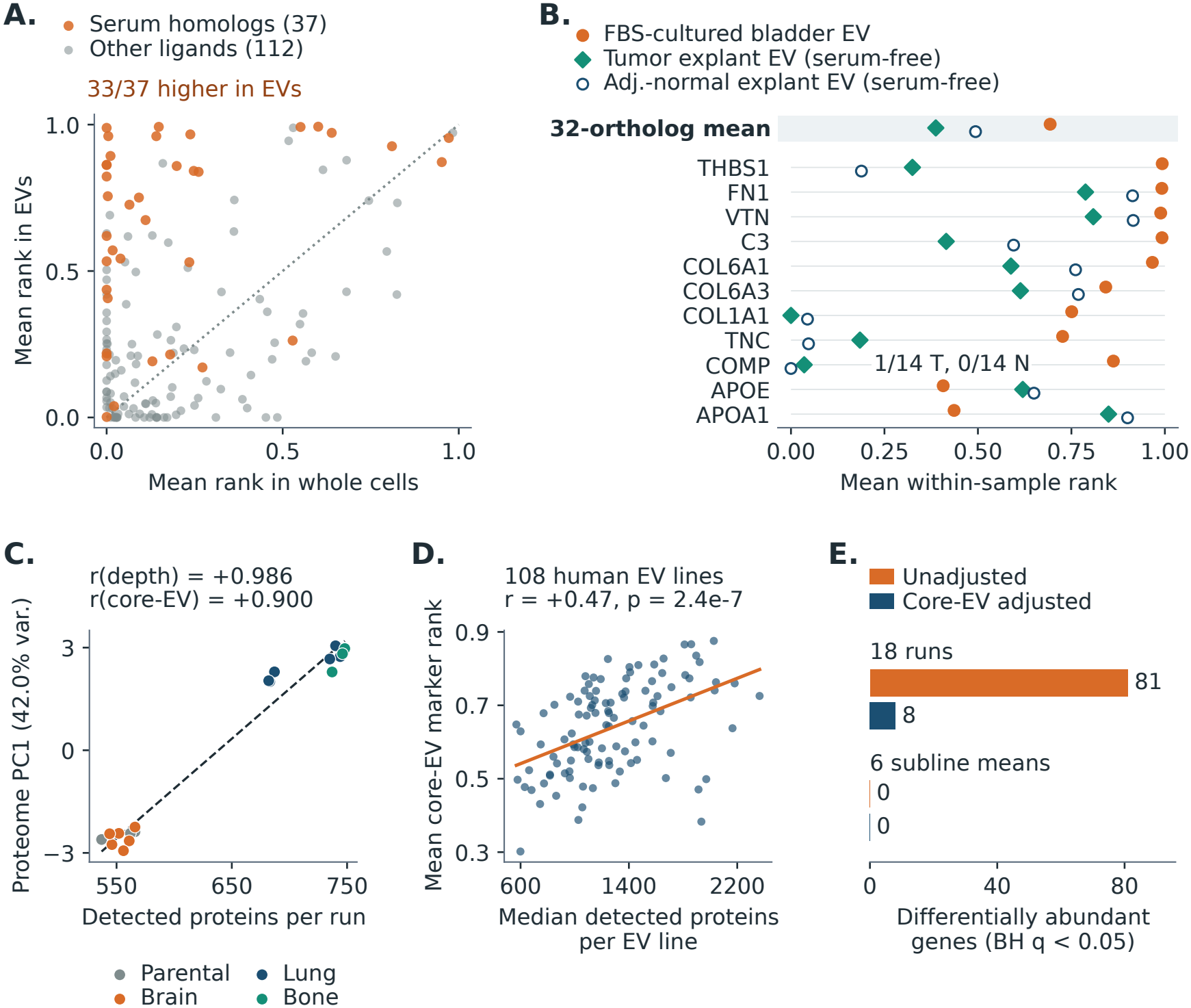
Fetal bovine serum homologs and a proteome detection-depth / core-EV axis confound uncorrected EV communication analyses. **A.** Mean within-sample abundance rank of 149 detected CellChatDB ligands in Lourenço bladder EV preparations versus paired whole cells; 37 ligands overlap the experimental bovine serum catalog of Morales-Sanfrutos et al. (2026) (orange; mean rank 0.66 in EVs versus 0.20 in cells, with 33 of 37 ranking higher in EVs) despite ultracentrifugal EV depletion of FBS. **B.** Mean within-sample abundance ranks of major ECM, complement, and apolipoprotein bovine-homologous ligands—plus the separated mean across all 32 detected orthologs (top shaded row)—comparing FBS-cultured bladder EV preparations (orange circles), serum-free Hoshino human surgical lung-adenocarcinoma tumor explant EVs (teal diamonds; *n* = 14, PXD018301), and paired serum-free adjacent-normal lung explant EVs (navy open circles; *n* = 14). Endogenous human orthologs remain detected without the 0.99 serum-culture ceiling (32-ortholog mean 0.39 in tumor versus 0.49 in adjacent normal; COMP detected in 1/14 tumor and 0/14 adjacent-normal explants). **C.** Across 18 Rodrigues organotropic MDA-MB-231 breast cancer EV runs spanning six sublines (PXD015210), proteome PC1 (42.0% of centered rank variance) tracks proteome detection depth tightly (*r* = +0.986, dashed linear fit; depth alone explains 41.1% of rank variance, core-EV marker rank *r* = +0.900 and 35.3%). **D.** Across 108 Hoshino human EV cell-line profiles (PXD018301), canonical core-EV marker rank correlates with median detected proteome depth (*r* = +0.47, *p* = 2.4 × 10*^−^*^7^; solid orange fit). **E.** Apparent brain-tropic differentially abundant EV genes in the Rodrigues panel at 5% BH FDR under 18-run testing (81 unadjusted, 8 core-EV adjusted) versus six-subline means (0 unadjusted, 0 core-EV adjusted; 15-allocation permutation floor *p* = 0.067).

### 2.5 Primary Human T-Cell EVs Predict Dendritic-Cell Docking, Opposite to Solid-Tumor EVs

To test how EVChat predicts communication produced from widely disparate cell types with diverse ligand–receptor pairs, we applied bovine-excluded EVChat to eight deposited mass-spectrometry runs of primary human T-cell EVs (four T-cell receptor [TCR]-activated and four non-activated) (Hu et al., 2026) and compared them against the 52 non-hematopoietic solid-tumor cell lines from the Hoshino compendium profiled on the same Orbitrap mass-spectrometer platform (Figure 6, Table S16, and Data S9). Because the T-cell and solid-tumor EVs come from two separate studies and laboratories, we interpret this cross-study contrast cautiously as predicted docking patterns. Initial quality-control (QC) filtering screened for a pre-specified nine-marker panel spanning T-cell identity and adhesion, antigen presentation, cytolytic cargo, and EV-associated proteins (including CD3E, LFA-1, CD81, and PDCD6IP; full list in Materials and Methods and Section S6.3). One shallow activated run lacked all nine markers, so we report primary results on the seven QC-passing runs (three activated, four non-activated) alongside an all-eight-run sensitivity analysis (Section S6.3).

Because T-cell EVs carry surface docking receptors (such as CD4, CD28, and LFA-1) that engage partner ligands on antigen-presenting cells (such as MHC-II, CD86, and ICAM1), we evaluated receptor-docking mode (750 LR pairs). Primary human T-cell EVs showed the opposite targeting pattern from solid-tumor EVs, strongly favoring professional antigen-presenting cells (APCs) that display MHC-II and costimulatory ligands (Figure 6A). T-cell EVs scored high on conventional dendritic cells (*Z* = +6.60 versus − 0.14 in solid-tumor EVs; between-study BH *q* = 0.021), ranking 17th of 656 healthy cell types (+5.95 across all eight runs), as well as plasmacytoid dendritic cells (+5.09 versus +0.11), B cells (+5.29 versus −0.07), and macrophages (+2.73 versus −0.13; parallel ligand-signaling results in Table S16). Conversely, relative to solid-tumor EVs, T-cell EVs scored lower on fibroblasts ( −1.85 versus −0.69) and lymphatic endothelium (−0.76 versus +0.14).

**Figure 5:**
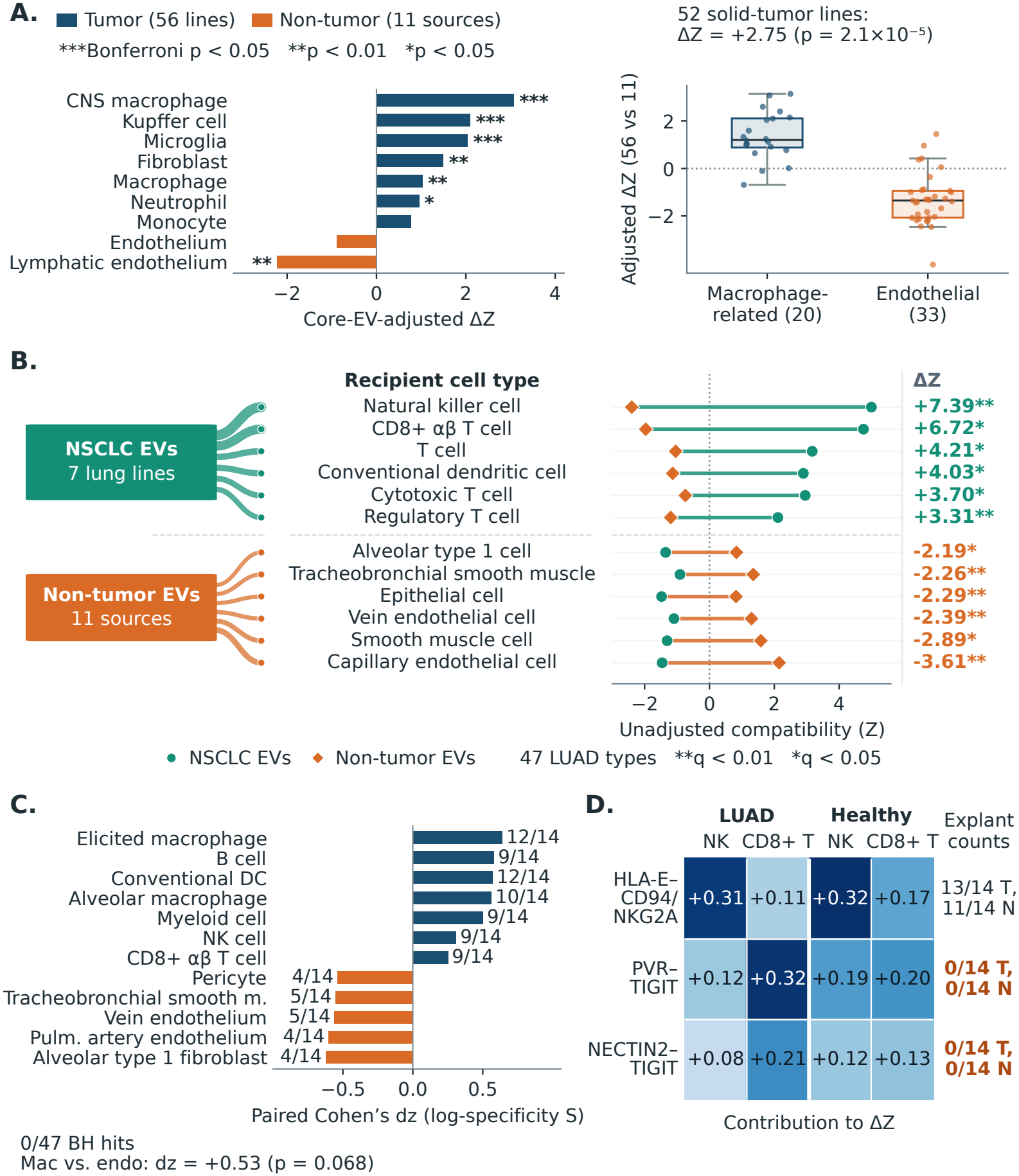
Solid-tumor EV panels favor macrophages over endothelium, with directional myeloid support but no TIGIT checkpoint replication in serum-free surgical lung explants. A. Healthy-atlas core-EV-adjusted differential compatibility (Δ*Z*^adj^, 800 bovine-excluded LR interactions; Hoshino panel, PXD018301). Left: 56 distinct tumor cell lines versus 11 non-tumor human sender profiles across representative phagocytic, stromal, and endothelial populations (*^∗∗∗^ p*_Bonf_ *<* 0.05, *^∗∗^ p <* 0.01, *^∗^ p <* 0.05). Right: distribution of Δ*Z*^adj^ across all 20 macrophage-related versus 33 endothelial healthy-atlas labels, annotated with the direct 52 solid-tumor versus 11 control contrast (Δ*Z* = +2.75, *p* = 2.1 × 10^−5^). **B.** Bipartite shift diagram of unadjusted compatibility scores (*Z*) comparing seven Hoshino human non-small-cell lung carcinoma (NSCLC) cell-line EVs against 11 non-tumor senders across the 47 lung-tissue lung-adenocarcinoma TME groups (top six gains and top six losses; 26 of 47 pass unadjusted 5% BH: *^∗∗^q <* 0.01, *^∗^q <* 0.05; core-EV-adjusted OLS retains 2 of 47 at BH with *ρ* = +0.95 and 89.4% sign agreement, Table S15). **C.** Exploratory within-patient paired effect sizes (Cohen’s *d_z_* on LR log-specificity *S* across the 47 lung-tissue LUAD TME groups; 0 of 47 pass 5% BH; fractions denote patients with tumor *>* adjacent normal) across 14 serum-free surgical lung-adenocarcinoma versus adjacent-normal explants (PXD018301), displaying the five largest positive shifts, NK (*d_z_* = +0.31, 9/14) and CD8^+^ T cells (+0.25, 9/14), and the five largest negative shifts, together with the three-macrophage versus six-endothelial patient contrast (*d_z_* = +0.53, 9/14 positive, *p* = 0.0675). **D.** Signed additive Δ*Z* contributions of the three headline inhibitory checkpoint LR pairs (HLA-E–CD94/NKG2A, PVR–TIGIT, and NECTIN2–TIGIT) to unadjusted NSCLC EV gains on NK and CD8^+^ T cells across both the LUAD TME and healthy-lung atlases, paired with surgical explant ligand detection counts (right: HLA-E detected in 13/14 tumor and 11/14 adjacent-normal explants; PVR and NECTIN2 detected in 0/14 tumor and 0/14 adjacent-normal explants).

We next asked whether activating T cells through the TCR alters predicted docking within the Hu cohort of EV proteomic profiles. Relative to non-activated T-cell EVs, TCR activation raised predicted conventional dendritic-cell docking by +7.21 *Z*-units (+10.72 activated versus +3.51 non-activated across the seven QC-passing runs; 1.91 pooled within-group run SDs and 3.69-fold higher raw availability *A*; Figure 6C–D and Section S6.3). This gain reached nominal significance by Welch’s *t* test (*p* = 0.049) but not after atlas-wide BH correction (*q* = 0.169; exact permutation *p* = 3*/*35 = 0.086 across the 35 possible 3-versus-4 group splits). Moreover, this within-cohort activation signal is sensitive to proteome detection depth and sample inclusion: activated runs averaged 962 detected genes versus 472 in resting runs (Figure 6D). Adjusting for detected-gene count reduced the contrast to +3.23 *Z*-units (*p* = 0.555), while restoring the eighth run gave +4.88 *Z*-units (*p* = 0.197; Figure 6C and Table S16).

Within the EV proteomes, TCR activation elevated expected cytolytic and synapse cargo (Figure 6B), raising mean within-sample percentile ranks for granzyme B (0.94 versus 0.23), CD2 (0.89 versus 0.32), ITGAL (0.86 versus 0.36), ICAM1 (0.77 versus 0.17), and ITGB2 (0.89 versus 0.51). Crucially, because ITGB2 matches the 642-symbol bovine-serum homolog catalog, the complete LFA-1 (ITGAL+ITGB2)– ICAM1 complex contributes zero eligible docking pairs to the bovine-filtered EVChat score. Only a single ITGAL–ICAM1 pair remains, and omitting it slightly increases the activation contrast from +7.21 to +7.26 *Z*-units (*p* = 0.049). By contrast, omitting the 13 CD4 docking pairs cuts the activation contrast from +7.21 to +2.79 *Z*-units (*p* = 0.028; Figure 6C). Notably, primary human T cells express abundant endogenous LFA-1 even without FBS, and inspecting the 34 raw ITGB2 peptides in the Hu workbook confirms 20 peptides matching human ITGB2 and differing from its bovine ortholog (18 at PEP ≤ 0.01; Section S6.4). Nevertheless, we tested three tiered and donor-aware bovine sensitivity policies: restoring ITGB2 alone (757 pairs; Δ*Z* = +6.84), rescuing 18 T-cell-expressed conserved membrane receptors from Tier 2 of the 642-symbol catalog using CELLxGENE donor expression (951 pairs; Δ*Z* = +6.02), and retaining all 104 Tier-2 membrane and core-EV proteins (1,032 pairs; Δ*Z* = +6.15). Across all three policies, CD4 docking pairs still drove the predicted dendritic-cell activation score (with ITGB2 alone restored, additive contributions were +5.12 for the 13 CD4 pairs versus +0.025 for complete LFA-1–ICAM1; Section S6.4, Table S18, and Figure S1).

## 3 Discussion

Across the cohorts analyzed, whole-cell proteomes cannot substitute for measured EV proteomes when predicting intercellular communication. EVChat translates bulk EV proteomes into recipient-cell hypotheses adjusted for baseline receptor breadth and, in paired designs, scaled to replicate noise. Replacing a parent cell’s proteome with its measured EV protein content altered predicted compatibility across roughly three-quarters of human cell types (73% in bladder carcinoma and 77% in single-line AML), far exceeding within-line replicate noise. In the multi-line bladder cohort, these EV-versus-cell shifts also exceeded variation between distinct cell lines, even across clinically distinct non-invasive luminal papillary and muscle-invasive subtypes. Comparing epithelial carcinomas, myeloid leukemia, and primary human T lymphocytes shows how both biology and analytical choices shape predicted EV targeting. On each cohort’s full set of tested interactions, bladder and colorectal carcinoma EV pellets shifted away from T and NK lymphocytes ( −8.41 and −5.12 replicate SD), whereas single-line SEC-purified AML EVs shifted strongly toward them (+11.04 SD).

Restricting all three cohorts to their 27 shared interactions reversed colorectal direction to +5.59 SD while keeping bladder negative (*−*2.96 SD) and AML positive (+14.83 SD). Because the AML cohort comes from a single SEC-purified line, producer lineage and isolation method also vary together across studies. Likewise, in bladder carcinoma, reverse receptor-docking yielded zero discoveries under *Z* but 332 under log-specificity *S*, cautioning against attributing EV-versus-cell shifts to EV ligands alone. Primary human T-cell EVs predicted strong docking onto antigen-presenting dendritic and B cells (+6.60 versus−0.14 in solid-tumor EVs). Within that cohort, TCR activation raised conventional dendritic-cell docking by +7.21 *Z*-units (1.91 pooled within-group run SDs). That gain was driven by CD4 docking pairs—both after full bovine-homolog exclusion and in tiered sensitivity analyses restoring endogenous ITGB2—and attenuated to +3.23 (*p* = 0.555) after adjusting for detection depth (Céspedes et al., 2022; Hu et al., 2026).

**Figure 6:**
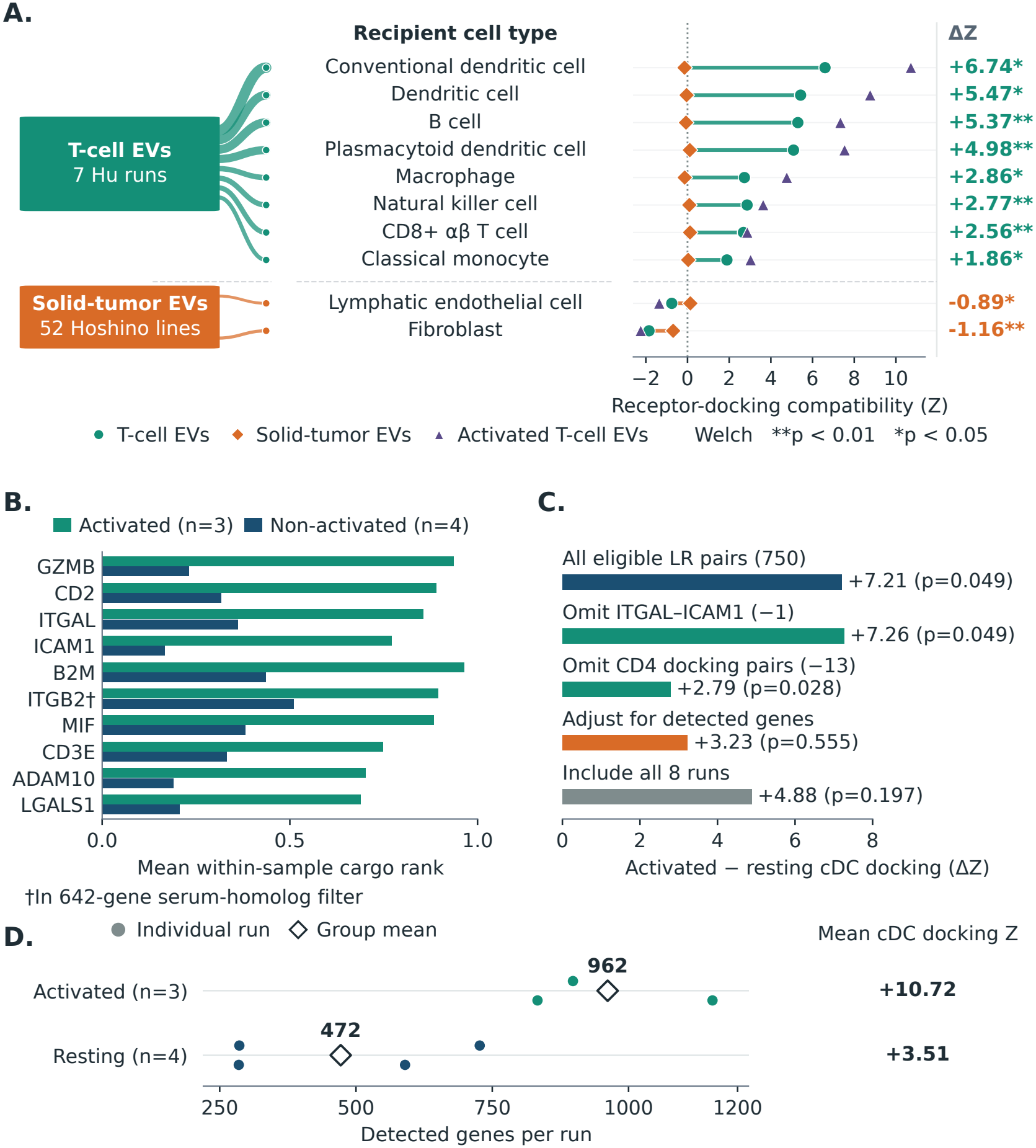
Primary human T-cell EVs predict antigen-presenting-cell docking, with activation gains driven by CD4 docking pairs and sensitive to detection depth. A. Bipartite shift diagram of receptor-docking LR compatibility score *Z* (750 bovine-excluded LR interactions) comparing primary human T-cell EVs (teal circles, 7 QC-passing runs, Hu cohort, PXD075986) against EVs from 52 distinct solid-tumor cell lines profiled on the same mass-spectrometry platform (orange diamonds, Hoshino panel, PXD018301; study and lineage coincide), with anti-CD3/CD28-plus-IL-2-activated T-cell EVs overlaid (purple triangles; Welch’s *t* test: *^∗∗^ p <* 0.01, *^∗^ p <* 0.05). **B.** Mean within-sample abundance percentile ranks of cytolytic, adhesion, and immunological-synapse proteins in QC-passing activated (*n* = 3) versus non-activated (*n* = 4) primary human T-cell EVs; † denotes ITGB2, which is measured in the sender proteome but excluded by the 642-gene bovine-serum homolog filter. **C.** Pair-removal sensitivity analysis of the activated-minus-resting conventional dendritic-cell docking contrast (Δ*Z*): all 750 eligible LR pairs (+7.21, *p* = 0.049), omitting the single ITGAL–ICAM1 pair (+7.26, *p* = 0.049; complete LFA-1 has zero eligible pairs), omitting the 13 CD4 docking pairs (+2.79, *p* = 0.028), adjusting for detected-gene count (+3.23, *p* = 0.555), and including all eight runs (+4.88, *p* = 0.197). **D.** Individual run proteome detection depths across the seven QC-passing Hu runs (activated *n* = 3, mean 962 genes; resting *n* = 4, mean 472 genes; open diamonds mark group means) aligned with each group’s mean conventional dendritic-cell docking score (+10.72 versus +3.51), illustrating the depth gap underlying the attenuated depth-adjusted estimate in panel C.

Separating integral membrane proteins from soluble cargo in bladder dUC pellets also clarified extracellular-matrix and surface-corona effects. Removing the 183 ECM-class pairs cut epithelial gains sharply (+5.96 to +1.87 SD) while moderating endothelial gains (+6.23 to +5.04 SD). Full membrane restriction lowered endothelial gains further (+3.31 SD) while preserving stromal gains and T and NK avoidance (− 6.81 SD). This separation aligns with studies of adsorbed EV protein coronas (external proteins clinging to vesicle surfaces) (Tóth et al., 2021; Wolf et al., 2022; Lee et al., 2025) and non-transmembrane surface cytokine cargo (Bunn et al., 2025).

Comparing tumor EVs directly against non-tumor EVs changes both the reference baseline and confounder controls relative to paired EV-versus-parent-cell tests. Pan-cancer tumor EVs (56 lines) scored higher than non-tumor EVs on tissue-resident macrophages, microglia, and Kupffer cells. Directly contrasting 20 macrophage-related cell types minus 33 endothelial cell types across the 52 solid-tumor lines versus 11 controls yielded an adjusted difference of +2.75 *Z*-units (*p* = 2.1 ×10^−5^). Paired serum-free surgical lung explants showed a non-significant directional trend in the same direction (*d_z_* = +0.53, 9 of 14 positive, *p* = 0.0675). These patterns align with studies showing that recipient-cell identity and EV outer-surface protein composition (surfaceome) govern EV internalization (Meng et al., 2023; Mamand, 2026) and post-uptake intracellular trafficking (Brøchner et al., 2026), as well as hepatic and phagocytic clearance in vivo (Charoenviriyakul et al., 2017). In cultured NSCLC cell lines, unadjusted comparisons against non-tumor EVs showed strong NK and CD8^+^ T-cell compatibility in both the lung-TME and healthy-lung atlases, with HLA-E–CD94/NKG2A and PVR/NECTIN2–TIGIT among top pair contributors. However, those aggregate NK and CD8^+^ T-cell scores lost BH significance in the LUAD reference after core-EV adjustment (*q* = 0.125 and 0.194). In the 14 paired surgical explants, NK (*q* = 0.48) and CD8^+^ T-cell (*q* = 0.55) shifts were non-significant and PVR and NECTIN2 were undetected in all 28 preparations, so the explants do not replicate the cell-line TIGIT pairings.

Our confounder audit establishes three practical safeguards for EV communication studies. First, 37 signaling ligands overlapping the experimental bovine serum catalog showed elevated EV ranks in FBS-cultured bladder EVs (mean 0.66, ceiling 0.99; 33 of 37 higher in EVs) despite ultracentrifugal serum depletion. In serum-free surgical explants, 32 endogenous human orthologs remained detected without that serum-culture ceiling (aggregate mean 0.39 in tumor versus 0.49 in normal; COMP 0.035 versus 0.000). Homology screening therefore acts as a working safeguard rather than peptide-level proof of bovine origin. EVChat also provides an optional donor-aware filter that uses CELLxGENE donor-cell expression to rescue conserved Tier-2 membrane receptors genuinely expressed by the producer cell type (such as ITGB2 in T cells) while keeping unexpressed soluble serum proteins masked. For hepatocytes or blood plasma, where human cells synthesize the same circulating proteins found in FBS, species-resolved peptide searches remain essential. Prospective serum-cultured EV studies should combine species-resolved database searches and unconditioned-medium controls with explicit bovine-serum homolog exclusion (Pham et al., 2021; Urzì et al., 2022; Urzì et al., 2024; Morales-Sanfrutos et al., 2026; Pittalà et al., 2026). Second, applying the run-specific High identification flag and complete replicate detection excludes lower-evidence entries, including cross-run MS1 peak transfers (Cox et al., 2014), raising cross-laboratory carcinoma concordance from *ρ* = +0.65 to +0.77. Third, tracking the coupled proteome detection-depth and core-EV marker axis is essential: PC1 explained 42.0% of rank variance (*r* = 0.986 with depth; 41.1% explained by depth alone). Assessing this axis alongside aggregating technical runs to independent biological lines helps prevent technical replication and depth variation from masquerading as organotropic cargo (Jeppesen et al., 2019; Kugeratski et al., 2021; Rai et al., 2025). At the same time, six-subline designs (two versus four lines) allow only 15 group assignments, preventing exact permutation tests from falling below *p* = 1*/*15 = 0.067.

Several limitations and future directions merit note. EVChat pairs bulk EV protein ranks with single-cell receptor transcripts rather than recipient surface-protein copy numbers and subunit ratios (Bausch-Fluck et al., 2015; Cvjetkovic et al., 2016; Mathieu et al., 2019). In addition, healthy bladder groups in the current CELLxGENE Census derive from a single donor across three studies, and cross-study comparisons can confound producer lineage with isolation method or proteome depth. Bulk dUC and SEC also co-isolate heterogeneous vesicle subsets, protein coronas, and non-vesicular particles (Buzas, 2022; Jeppesen et al., 2023; Tutanov et al., 2025; Werle et al., 2026), while proteolytic treatment can strip surface-exposed EV proteins (Choi et al., 2020). Combining density-gradient fractionation with surface-mapping assays such as protease protection or engineered ascorbate peroxidase (APEX2) proximity labeling will sharpen surface-ligand resolution (Morales-Sanfrutos et al., 2026; Zheng et al., 2026; Menaceur Vandenbroucke et al., 2026). Donor-matched T-cell lysates with matched proteome depth will also help separate activation-induced cargo sorting from whole-cell abundance changes. Future extensions of EVChat could integrate downstream recipient target-gene networks (Browaeys et al., 2020; Torrejón et al., 2026; Asiaee et al., 2026a) alongside spatial tissue-transport models and methods that separate shifts in cell-type proportions from gene-expression changes within a cell type under explicit causal assumptions (Cang et al., 2023; Asiaee et al., 2026b). Pairing these methods with single-vesicle surface proteomics will help map individual EV subpopulations to organ biodistribution (Fong et al., 2026).

In summary, EVChat provides a hypothesis-generating platform for EV communication (Rontogianni et al., 2019; Novikova et al., 2020; Carvalho et al., 2021; Hutson et al., 2026). Its nominated macrophage, tumor-microenvironment, and dendritic-cell interactions invite direct testing by EV uptake and receptor-blocking co-culture assays (Bachurski et al., 2025; Yu et al., 2026; Ripoll et al., 2026). By combining measured EV proteomes with serum-homolog masking and design-specific depth and core-EV controls, EVChat moves intercellular communication inference beyond whole-cell proxies and clarifies how producer lineage, isolation workflow, and tissue state shape EV targeting.

## 4 Materials and Methods

### 4.1 Public Proteomic Cohorts and Operational Nomenclature

Following MISEV2023 guidelines (Welsh et al., 2024), we use the operational term “EV preparation” to denote vesicular and co-isolating extracellular material recovered from conditioned medium or biofluids by differential ultracentrifugation (dUC) or size-exclusion chromatography (SEC) in each source study. All proteomic datasets were obtained from public ProteomeXchange/PRIDE deposits (summarized in Table 4) and processed under each source study’s published identification rules (Section S2 and Tables S10 and S13).

For the Lourenço bladder carcinoma panel (Lourenço et al., 2026), we analyzed 36 runs spanning six human bladder lines (253J, J82, RT112, SW780, T24, and UMUC3) profiled in triplicate dUC EV preparations (12,000× *g* for 20 min, then 100,000 ×*g* for 70 min from 72 h medium containing in-house 100,000× *g* EV-depleted FBS) and triplicate whole-cell RIPA lysates. Applying the published rules (1% protein FDR, contaminant removal, two or more unique peptides, zeroing positive abundances whose run-specific Found in Sample flag differed from High, and requiring quantification across all three replicates of at least one condition) converted 7,876 rows into 6,616 human gene entries (mean depth 2,012 in EVs versus 4,988 in whole cells; omitting the High identification flag and completeness filters left 6,889 genes as a sensitivity control). For the Heck colorectal carcinoma panel (Heck et al., 2023), we processed 18 runs across three lines (HCT116, HT-29, and SW620) in triplicate dUC small-EV preparations and whole-cell lysates cultured in commercial EV-depleted FBS, retaining high-confidence, non-contaminant rows with valid HGNC symbols (2,682 EV and 6,399 whole-cell rows; mean depth 2,322 versus 4,083).

For the Blöchl AML panel (Blöchl et al., 2025), we analyzed replicate-paired triplicate proteomes of SEC-purified EVs, parent MOLM-14 MLL-AF9 suspension cells, and unfractionated conditioned medium. Retaining non-contaminant human-annotated entries and excluding the external bovine list yielded 1,656 gene symbols (Section S6.1). For the Rodrigues organotropic breast cancer panel (Hoshino et al., 2015; Rodrigues et al., 2019), we analyzed triplicate EV preparations across parental MDA-MB-231 and five organotropic sublines (brain-tropic 831 and 231BR, lung-tropic 4173 and 4175, and bone-tropic 1833; 18 runs across six sublines, 878 retained human gene rows with 856 detected in at least one run).

For the Hoshino multi-tumor, surgical-explant, and plasma cohorts (Hoshino et al., 2020), we included 108 human EV cell-line profiles ( ≥ 500 detected proteins per run), averaged per label and collapsed across 59 eligible tumor labels into EVs from 56 distinct tumor cell lines (including 16 core epithelial carcinomas, 7 NSCLC lines, and 52 non-hematopoietic solid-tumor lines) alongside 11 primary or immortalized non-tumor human sender profiles. We also analyzed 14 paired resected lung adenocarcinoma and adjacent-normal explants from 14 patients conditioned in serum-free RPMI medium, alongside 18 single-batch plasma EV samples (median 328.5 detected proteins overall; 16 tested runs comparing 13 mesothelioma versus 3 healthy controls at median 346.5 detected proteins, plus 2 asbestos-exposed non-mesothelioma runs; Section S6.2). For the Hu primary human T-cell EV cohort (Hu et al., 2026), primary inspection of embedded search parameters in the deposited spreadsheets confirmed that the human EV workbook searched primary human non-activated and anti-CD3/CD28-plus-IL-2-activated T-cell EVs against a human proteome reference (1,314 non-contaminant human genes with at least two unique peptides), whereas a companion file mislabeled as human whole-cell lysate in community metadata actually searched murine T-cell EVs against a mouse proteome and was excluded from human atlas scoring (Section S6.3). Quality-control (QC) filtering across nine expected T-cell and core-EV markers (HLA-A, B2M, CD3E, ITGAL, ITGB2, GZMB, PDCD6IP, SDCBP, and CD81) flagged one shallow activated run (249 retained human genes across 332 positive-abundance rows on the filtered workbook sheet, versus 18,222 on the unfiltered sheet; zero preset markers detected), leaving seven QC-passing runs (three activated, four non-activated; HLA-A, CD3E, and PDCD6IP in all seven, ITGB2 in six). We report primary seven-run results alongside an all-eight-run sensitivity analysis throughout (Table S16).

For every cohort, positive normalized abundances were collapsed to gene symbols by retaining the maximum abundance per symbol within each sample and converted to within-sample percentile ranks *a_sg_ ∈* (0, 1] among detected genes (using average ranks for ties and *a_sg_* = 0 for non-detections).

### 4.2 Single-Cell Recipient Atlases and Curated Ligand–Receptor Pairs

Healthy human recipient profiles were constructed from the CELLxGENE Census (version 2025-11-08) (CZI Cell Science Program et al., 2025), restricted to primary non-malignant human tissue cells (query predicates recorded in Section S3.2). Cells were grouped by tissue and Cell Ontology label, dropping groups with fewer than 100 cells and subsampling up to 300 cells per group across the 1,594-gene ligand–receptor union. Mean normalized counts *w_hg_* were transformed as *b_hg_* = log(1 + *w_hg_*), yielding *H* = 2,113 healthy tissue-cell groups across 30 tissues and *J* = 656 cell-type categories (655 named categories plus an unclassified category across 21 groups; Data S4). Disease-state recipient profiles were built identically from non-normal tissue slices (3,953 groups), including the 47 lung-tissue lung-adenocarcinoma groups spanning 47 TME cell types. Human protein–protein interactions were taken from CellChatDB (Jin et al., 2021, 2025) across secreted signaling, ECM–receptor, and cell–cell contact classes. Heteromeric complexes were represented by their limiting subunit, *λ_sp_* = min*_g∈_*_Λ_*_p_ a_sg_* and *η_hp_* = min*_g∈_*_Γ_*_p_ b_hg_*. In primary ligand-signaling mode (*L_s_ → R_h_*), the EV or cell supplies the ligand (Λ*_p_*) and the recipient cell supplies the receptor (Γ*_p_*); in complementary receptor-docking mode (*R_s_↔ L_h_*), the EV supplies the surface receptor or adhesion complex and the recipient dUC Hu et al. (2026) cell supplies the counter-ligand.

**Table 4:** Proteomic cohorts and study designs analyzed across the manuscript. Complete processing rules, raw file provenance, and per-run metadata are archived in Sections S2 and S6.

| Cohort name | PRIDE ID | Biological system | Separation | Reference |
|---|---|---|---|---|
| Lourenço bladder panel | PXD071837 | 6 bladder lines (EV vs. cell, 36 runs) | dUC (EV-dep. FBS) | Lourenço et al. (2026) |
| Heck colorectal panel | PXD037651 | 3 colorectal lines (EV vs. cell, 18 runs) | dUC (EV-dep. FBS) | Heck et al. (2023) |
| Blöchl AML panel | PXD061404 | MOLM-14 EV, cell, CM (triplicate, 9 runs) | SEC | Blöchl et al. (2025) |
| Rodrigues breast panel | PXD015210 | MDA-MB-231 parental + 5 sub-lines (18 runs) | dUC | Rodrigues et al. (2019) |
| Hoshino tumor & explants | PXD018301 | 56 tumor + 11 non-tumor EVs; 14 paired LUAD/normal explants (14 patients); 18 plasma EVs (16 tested) | dUC (serum-free explants) | Hoshino et al. (2020) |
| Hu T-cell EV cohort | PXD075986 | Primary human non-activated vs. activated T-cell EVs (7/8 runs) | dUC | Hu et al. (2026) |

### 4.3 LR Compatibility, Availability, Log-Specificity, and Group Inference

Complete mathematical derivations, calibration checks, and sensitivity equations are detailed in Section S1. For the LR compatibility score (*Z*), limiting availabilities *λ_sp_* and *η_hp_* were standardized across samples within each cohort and across recipient groups, respectively, and clipped to [*−*3, 3] to give *α_sp_* and *β_hp_*. Referencing the inner product 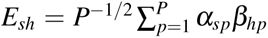 against uniform permutations 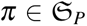 of receptor profiles across interaction slots yields exact analytical moments 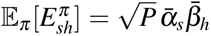 and 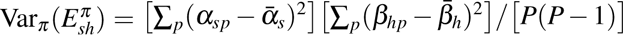, reducing exactly to

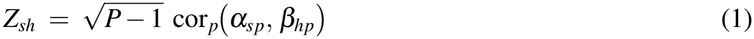

(*r* = 0.9998 against 2,000-draw Monte Carlo standardization; Section S1.5). For portable single-sample evaluation without cohort recalibration, parameters fixed on the 108-profile Hoshino EV reference and 2,113 healthy Census groups (799 non-degenerate interactions) were also evaluated alongside a deduplicated ligand-balanced baseline (Section S1.7 and Table S17). To separate total cargo breadth from relative preference without rewarding shared absence, receptor profiles were scaled by their maximum across groups 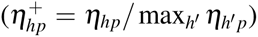, defining uncentered LR availability 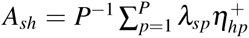 and signed two-way centered LR log-specificity 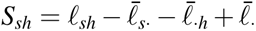 where 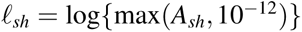 (so 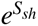 gives fold availability relative to the sender–recipient baseline). Group-level scores were averaged unweighted across tissue groups sharing each cell-type label *j*.

In paired cell-line designs, replicate scores were averaged per cell line *i* and compartment (*V* for EV preparation, *W* for whole cell or conditioned medium) to form line contrasts 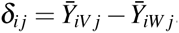 , panel mean 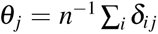, and pooled within-group replicate variance 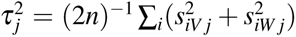, yielding the EV communication shift 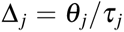. Line contrasts (and replicate-paired AML triplicate contrasts on two degrees of freedom) were tested against zero by two-sided paired *t* tests on *n−* 1 degrees of freedom with nominal 5% BH adjustment (Benjamini and Hochberg, 1995), alongside Benjamini–Yekutieli adjustment (Benjamini and Yekutieli, 2001) and exact 2*^n^* sign-flip tests under independent symmetric line signs. Unpaired multi-tumor versus non-tumor EV comparisons in the Hoshino cohort fit score-level ordinary least-squares models estimating differential compatibility 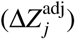 while controlling for core-EV marker rank (*m_s_*) across distinct cell lines (with both unadjusted two-sided *t* tests and core-EV-marker-adjusted OLS models reported for lung-TME contrasts, plus an 8-source donor-collapsed sensitivity; Table S15), primary human T-cell EV comparisons against solid-tumor EV lines and by activation state used two-sided Welch’s *t* tests across fixed-calibration 7-run, complete 115-profile 7-run refit, and all-8-run specifications (Table S16), and paired surgical lung explants (*n* = 14 patients) used paired one-sample *t* tests and paired specificity shift Cohen’s *d_z_* = *d̄*/*s_d_*.

### 4.4 Bovine-Serum, Core-EV Marker, Depth, and Membrane-Topology Controls

The external bovine-serum homolog exclusion list comprised 642 symbols experimentally assigned bovine serum origin in Morales-Sanfrutos et al. (2026) (Data S3); because standard human database searches map conserved tryptic peptides onto human gene symbols, this filter excludes bovine-serum homologs operationally rather than assigning individual peptide species. To separate soluble serum carryover from conserved endogenous EV proteins, we also partitioned the 642 symbols into Tier 1 (538 catalog symbols lacking a UniProt transmembrane or GPI-anchor annotation and outside the core-EV panel) and Tier 2 (104 transmembrane/GPI surface receptors and canonical core-EV markers, including ITGB2 and the seven overlapping core-EV markers CD9, CD63, SDCBP, FLOT1, FLOT2, HSP90AB1, and MSN). Using this partition, we evaluated per-tier continuous sensitivity sweeps *A_sh_*(*γ*_1_*, γ*_2_) across *γ*_1_*, γ*_2_ *∈* [0, 1], native-*Z* tiered policies, and an optional donor-aware filter (donor_aware_bovine_mask) that rescues Tier-2 genes expressed in the specified CELLxGENE donor cell type (≥ 0.1 log(1 + CP10K), where CP10K denotes counts per 10,000 transcripts; Section S6.4, Table S18, and Figure S1). Canonical core-EV marker rank (*m_s_*) was defined per EV profile as the mean within-sample rank (including zero for non-detections) across represented members of a literature-curated 17-marker canonical core-EV panel (CD9, CD81, CD63, SDCBP, PDCD6IP, TSG101, FLOT1, FLOT2, IST1, HSP90AB1, VPS4B, CHMP4B, RAP1B, HSPA8, MSN, ANXA2, and ACTB; 16 represented in the Rodrigues panel, all 17 in the Hoshino depth check, and 10 non-bovine markers in the score-level healthy-atlas and LUAD-TME regressions; the full 17-marker and 10-marker scores correlated at *r* = 0.931 across 108 Hoshino profiles and yielded nearly identical solid-tumor macrophage-over-endothelium shifts, Δ*Z* = +2.64 versus +2.75, Table S18). Whole-cell depth thinning removed detected proteins uniformly at random (or, in a cross-cohort sensitivity check, with retention probability proportional to positive abundance rank) from each whole-cell replicate to match its cell line’s integer mean EV depth across 20 independent seeds before recomputing ranks (Table S5). Membrane-topology controls restricted interactions to those whose sender subunits all carried UniProt reviewed human transmembrane spans or GPI-anchor flags. Within-class receptor-slot randomizations permuted recipient profiles across eligible interactions strictly within secreted, ECM–receptor, and cell–cell contact classes over 499 draws—both as independent slots and as intact receptor-complex bundles preserving multiplicity—reporting plus-one-corrected upper-tail probabilities.

### 4.5 Software and Reproducibility

All analyses, exploratory walkthroughs, and vector figures were implemented in Python 3.10 (NumPy, pandas, SciPy, Matplotlib) and R Markdown. The complete EVChat package, public-data download scripts, exploratory walkthroughs, and reproducible figure pipelines are available at https://github.com/AsiaeeLab/ev-chat.

### 4.6 Use of Large Language Models

Large language models (Anthropic Claude, Google Gemini, and OpenAI GPT) were used under the authors’ direction to assist with debugging, analysis script refactoring, and manuscript editing. All proteomic processing, statistical outputs, citations, and scientific interpretations were verified by the authors, who take full responsibility for the content of the article.

## Acknowledgements

We thank the investigators who generated and deposited the public mass-spectrometry datasets analyzed here (PRIDE PXD071837, PXD037651, PXD061404, PXD015210, PXD018301, and PXD075986) and the CELLxGENE Census and CellChatDB teams for maintaining open reference resources.

## Author Contributions

**Amir Asiaee**: conceptualization, methodology, software, formal analysis, data curation, visualization, writing – original draft, writing – review and editing. **James P. Long**: methodology, formal analysis, statistical validation, writing – review and editing. **Heather H. Pua**: conceptualization, immunological interpretation, supervision, writing – review and editing.

## Data Availability Statement

All proteomic and single-cell datasets analyzed in this study are publicly available: PRIDE PXD071837 (Lourenço et al., 2026), PRIDE PXD037651 (Heck et al., 2023), PRIDE PXD061404 (Blöchl et al., 2025), PRIDE PXD015210 (Rodrigues et al., 2019), PRIDE PXD018301 (Hoshino et al., 2020), PRIDE PXD075986 (Hu et al., 2026), the CELLxGENE Census release 2025-11-08 (CZI Cell Science Program et al., 2025), CellChatDB (Jin et al., 2021), and the species-resolved bovine serum reference proteomes of Morales-Sanfrutos et al. (2026). Derived numerical results for every cohort, recipient category, and sensitivity control are provided in Supporting Information Data S1–S9, together with complete reproducible Python scripts and exploratory walkthroughs at https://github.com/AsiaeeLab/ev-chat. In accordance with computational EV reuse guidelines (Welsh et al., 2024; EV-TRACK Consortium et al., 2017; Larsen et al., 2024; Miceli et al., 2024), the isolation parameters and EV characterization metrics reported by the paired carcinoma source studies are documented in Table S13, with extended cohorts detailed in Section S6.

