## Supporting Information for "Mapping Extracellular Vesicle Communication Across Human Single-Cell Atlases with EVChat"

- S6.4 Tiered bovine-serum sensitivity, per-tier continuous sweep, and endogenous ITGB2 verification 25

**S7 Supplementary data files** **27**

### S1 Notation and formal definition of the score

The main text states the score in the compact form needed to read the results. This section gives the complete definition, so that the analysis can be reimplemented from the paper alone.

#### S1.1 Indices and notation

Table S1: **Notation.**

| Symbol | Range | Meaning |
| --- | --- | --- |
| $d$ | 2 deposits | bladder (PXD071837), colorectal (PXD037651) |
| $i$ | $1,\ldots,n_d$ | cell line; $n_d = 6$ bladder, $n_d = 3$ colorectal |
| $k$ | $\{\mathrm{V},\mathrm{W}\}$ | sample type: EV preparation, whole-cell proteome |
| $r$ | $1,\ldots,n_{\mathrm{rep}}$ | deposited measurement of a line and sample type, $n_{\mathrm{rep}} = 3$ |
| $s$ | $(i,k,r)$ | sample; $N_d = 2n_d n_{\mathrm{rep}}$ samples per deposit |
| $g$ | $\mathscr{G}$ | gene symbol |
| $h$ | $1,\ldots,H$ | tissue-specific group of candidate recipient cells, $H = 2{,}113$ |
| $j$ | $1,\ldots,J$ | reference category, a cell-type label of the groups, $J = 656$ |
| $p$ | $\mathscr{P}_d$ | retained interaction; $P_d = \lvert\mathscr{P}_d\rvert$ |
| $o_{sg}$ | $\{0,1\}$ | detection indicator for gene $g$ in sample $s$ |
| $a_{sg}$ | $[0,1]$ | sender availability (within-sample rank) |
| $b_{hg}$ | $\geq 0$ | recipient availability, from receptor transcript abundance |
| $\Lambda_p, \Gamma_p$ | $\subseteq \mathscr{G}$ | required ligand and receptor subunits of $p$ |
| $\lambda_{sp}, \eta_{hp}$ | $\geq 0$ | limiting-subunit availabilities |
| $\alpha_{sp}, \beta_{hp}$ | $[-3,3]$ | clipped standardized availabilities |
| $E_{sh}$, $Z_{sh}$ | $\mathbb{R}$ | unstandardized ligand–receptor product, and LR compatibility score |
| $A_{sh}$, $S_{sh}$ | $\geq 0$, $\mathbb{R}$ | uncentered LR availability, signed two-way centered LR log-specificity |
| $\delta_{ij}$, $\theta_j$ | $\mathbb{R}$ | per-line and panel-mean contrast |
| $\tau_j$ | $> 0$ | pooled replicate standard deviation |
| $\Delta_j$ | $\mathbb{R}$ | EV communication shift (replicate-standardized EV-minus-cell difference) |

#### S1.2 Sender availability

Let $o_{sg} \in \{0,1\}$ record whether gene $g$ was quantified in sample $s$ under the deposit's own search, normalization and identification rules (Section S2), and let $\mathscr{D}_s = \{g : o_{sg} = 1\}$. For $g \in \mathscr{D}_s$ the sender availability is the percentile rank of the gene among the sample's own detected abundances, with tied abundances receiving the average of the ranks they span,

$$a_{sg} = \frac{\mathrm{rank}_{h \in \mathscr{D}_s}(x_{sg})}{|\mathscr{D}_s|}, \qquad a_{sg} = 0 \ \text{ for } g \notin \mathscr{D}_s. \tag{S1}$$

A zero denotes non-detection under the acquisition and processing pipeline.

This transform is invariant to any strictly increasing transformation of a sample's detected abundances, provided the detected set is unchanged, so it assumes no common abundance scale or dynamic range between an EV preparation and a whole-cell sample. It discards abundance ratios and absolute abundance. Its reference distribution is the sample's own detected proteome, so the same protein can receive different values in two samples because other proteins entered or left that set. The transform therefore changes the form of the depth difference between the two sample types rather than removing it, which is why the depth-thinning and common-gene controls in the main text exist. It also does not express an identification rule that depends on a flag outside the abundance column, which is what matters for the bladder deposit (Section S2).

#### S1.3 Recipient availability

Within each tissue, cell-type and disease group $h$, let $w_{hg}$ be the mean normalized transcript abundance of $g$ over the cells sampled from that group. Recipient availability is the logarithm of that mean, rather than the mean of the logarithm,

$$b_{hg} = \log\left(1 + w_{hg}\right). \tag{S2}$$

The reference is single-cell RNA, so $b_{hg}$ is receptor transcript abundance and not surface protein. Thirty tissues contribute the $H = 2{,}113$ tissue-specific healthy groups, which carry $J = 656$ distinct cell-type labels. Scoring happens at the level of the 2,113 groups, and the value of a reference category is the unweighted mean of the scores of the groups sharing its label, which gives each retained tissue context equal weight within a category.

#### S1.4 Interactions and the limiting-subunit rule

An interaction $p$ carries a required ligand subunit set $\Lambda_p$ and receptor subunit set $\Gamma_p$. Each side is represented by its least available required subunit,

$$\lambda_{sp} = \min_{g \in \Lambda_p} a_{sg}, \qquad \eta_{hp} = \min_{g \in \Gamma_p} b_{hg}. \tag{S3}$$

This is a scoring convention for required complexes, and it leaves the assembly, co-localization and orientation of the subunits open. An interaction is retained when every required subunit on both sides appears in the respective table; the LR compatibility score ($Z$) additionally requires positive variance in both $\lambda_{\cdot p}$ and $\eta_{\cdot p}$, and uncentered LR availability ($A$) requires a positive maximum on both sides. Eligibility is a property of the tables, while a given sample's availability for a retained interaction can still be zero.

#### S1.5 The LR compatibility score ($Z$) and its closed form

With $h_3(z) = \max\{-3, \min(z, 3)\}$, and sample and recipient means and standard deviations taken per interaction,

$$\alpha_{sp} = h_3\left(\frac{\lambda_{sp} - \bar{\lambda}_p}{s_p^{\lambda}}\right), \qquad \beta_{hp} = h_3\left(\frac{\eta_{hp} - \bar{\eta}_p}{s_p^{\eta}}\right), \qquad E_{sh} = \frac{1}{\sqrt{P_d}} \sum_{p \in \mathscr{P}_d} \alpha_{sp} \beta_{hp}. \tag{S4}$$

Clipping means these columns no longer have exactly zero mean and unit variance, so we call them clipped standardized availabilities.

We reference $E_{sh}$ against a correspondence-randomization distribution in which the assignment of recipient interaction profiles to ligand-side slots is uniform over $\mathfrak{S}_{P_d}$,

$$E_{sh}^{\pi} = \frac{1}{\sqrt{P_d}} \sum_{p} \alpha_{sp} \beta_{h,\pi(p)}, \qquad \pi \sim \mathrm{Uniform}(\mathfrak{S}_{P_d}). \tag{S5}$$

The null being referenced is that, conditional on the sender profiles and on the multiset of recipient interaction profiles, the curated ligand-to-receptor correspondence is uninformative. The curated database is a fixed object, so this is a randomization reference rather than a generative model of the biology.

The moments of that reference are available in closed form. Suppressing $s$ and $h$,

$$\mathbb{E}_\pi\left[E^\pi\right] = \sqrt{P}\,\bar{\alpha}\,\bar{\beta}, \qquad \mathrm{Var}_\pi\left(E^\pi\right) = \frac{\left[\sum_p (\alpha_p - \bar{\alpha})^2\right]\left[\sum_p (\beta_p - \bar{\beta})^2\right]}{P(P-1)}, \tag{S6}$$

so that whenever both sums of squares are positive the LR compatibility score $Z_{sh}$ reduces to a scaled Pearson correlation across interactions,

$$Z_{sh} = \frac{E_{sh} - \mathbb{E}_\pi[E_{sh}^\pi]}{\sqrt{\mathrm{Var}_\pi(E_{sh}^\pi)}} = \sqrt{P_d - 1}\,\mathrm{cor}_p\left(\alpha_{sp}, \beta_{hp}\right). \tag{S7}$$

All primary and sensitivity analyses and figures evaluate $Z_{sh}$ directly from the closed form in Equation S7, which eliminates Monte Carlo simulation variance. Direct comparison against finite-permutation draws on the bladder deposit confirms exact numerical agreement up to sampling variance: 300-draw permutation scores correlate with Equation S7 at $r = 0.9989$ and 2,000-draw scores at $r = 0.9998$. The closed form is recommended for reimplementation because it removes both a tuning parameter and simulation noise from score calibration.

Equation S7 has mean zero and unit variance under the stated reference. It is not normally distributed, and we do not use it as a test statistic. Interactions share subunits, repeat ligands and run along correlated pathways. That dependence leaves the moments above unchanged, since they are combinatorial identities, and it does mean that uniform correspondence randomization gives related interactions disproportionate weight and preserves the structure of the curated graph only in its degree multiset.

#### S1.6 Uncentered LR availability ($A$) and signed two-way centered LR log-specificity ($S$)

Standardizing both sides rewards joint absence: an interaction at $\alpha = -2$ and $\beta = -2$ contributes $+4$ exactly as one at $+2$ and $+2$ does. We therefore also compute uncentered LR availability ($A$), which accumulates only where both sides are present, and its signed two-way centered LR log-specificity ($S$). With $\eta_{hp}^+ = \eta_{hp} / \max_{h'} \eta_{h'p}$ and $\ell_{sh} = \log\{\max(A_{sh}, 10^{-12})\}$,

$$A_{sh} = \frac{1}{P_d} \sum_p \lambda_{sp}\, \eta_{hp}^+ \geq 0, \qquad S_{sh} = \ell_{sh} - \bar{\ell}_{s\cdot} - \bar{\ell}_{\cdot h} + \bar{\ell}_{\cdot\cdot}. \tag{S8}$$

When $A_{sh} > 0$ (so the $10^{-12}$ floor is inactive and $\ell_{sh} = \log A_{sh}$), $S_{sh}$ has a direct multiplicative interpretation in terms of geometric means. Letting $\tilde{A}_{s\cdot} = \left(\prod_{h'=1}^{H} A_{sh'}\right)^{1/H}$ denote the geometric mean availability of sender $s$ across all $H$ recipient groups (sender ligand depth), $\tilde{A}_{\cdot h} = \left(\prod_{s'=1}^{N} A_{s'h}\right)^{1/N}$ the geometric mean availability of recipient $h$ across all $N$ senders (recipient receptor breadth), and $\tilde{A}_{\cdot\cdot}$ the grand geometric mean,

$$S_{sh} = \log\left(\frac{A_{sh}}{\tilde{A}_{s\cdot}\tilde{A}_{\cdot h}/\tilde{A}_{\cdot\cdot}}\right), \qquad e^{S_{sh}} = \frac{A_{sh}}{\tilde{A}_{s\cdot}\tilde{A}_{\cdot h}/\tilde{A}_{\cdot\cdot}}. \tag{S9}$$

Thus $e^{S_{sh}}$ is the fold-enrichment (multiplicative lift) of observed ligand–receptor availability between sender $s$ and recipient $h$ relative to the baseline expected from sender depth and recipient receptor breadth alone ($S_{sh} = 0$ at baseline, $S_{sh} > 0$ for selective enrichment, $S_{sh} < 0$ for selective depletion). Together, $Z$ and $S$ are complementary: $Z$ serves as the primary LR compatibility score because per-interaction standardization equalizes variance across all $P_d$ pairs (preventing ubiquitously expressed high-baseline receptors from drowning out rare cell-type-specific receptors), whereas $S$ provides a signed two-way centered LR log-specificity derived from the non-negative availability $A_{sh} \geq 0$, confirming that observed shifts are driven by jointly present ligand–receptor pairs rather than shared absence. The signed LR log-specificity $S$ is a two-way centered residual over the $H = 2{,}113$ tissue-specific groups, so $\sum_h S_{sh} = 0$ for every $s$ and $\sum_s S_{sh} = 0$ for every $h$, exactly. Averaging groups within a reference category preserves that identity in group-count-weighted form: the sum of category-level residuals weighted by the number of groups carrying each label is zero, while the unweighted sum over the 656 reference categories is not. A gain for one group of candidate recipients is therefore arithmetically tied to a loss elsewhere, and statements about two recipient classes moving in opposite directions under $S$ are one statement rather than two. The main text reports uncentered LR availability ($A$) alongside $S$ for that reason.

#### S1.7 Estimand, replicate variability, portability, and degree-balanced baseline

Let $Y_{sj}$ be the prespecified score (a placeholder for either $Z_{sj}$ or $S_{sj}$, obtained by averaging $Z_{sh}$ or $S_{sh}$ across tissue-specific groups $h$ carrying cell-type label $j$). Write $\bar{Y}_{ikj} = n_{\mathrm{rep}}^{-1} \sum_r Y_{(i,k,r)j}$ and $\widehat{v}_{ikj} = (n_{\mathrm{rep}} - 1)^{-1} \sum_r (Y_{(i,k,r)j} - \bar{Y}_{ikj})^2$. The per-line contrast, the panel estimand and the pooled replicate standard deviation are

$$\widehat{\delta}_{ij} = \bar{Y}_{i\mathrm{V}j} - \bar{Y}_{i\mathrm{W}j}, \qquad \widehat{\theta}_j = \frac{1}{n_d} \sum_i \widehat{\delta}_{ij}, \qquad \widehat{\tau}_j^2 = \frac{1}{2n_d} \sum_i \sum_k \widehat{v}_{ikj}, \tag{S10}$$

and the reported EV communication shift is $\widehat{\Delta}_j = \widehat{\theta}_j / \widehat{\tau}_j$. We test $\widehat{\theta}_j$ across the $n_d$ lines with a one-sample $t$ statistic on $n_d - 1$ degrees of freedom and adjust the $J$ tests by the Benjamini–Hochberg step-up procedure at a nominal 5% level (Benjamini and Hochberg, 1995).

Three properties of this choice should be stated plainly.

First, $\widehat{\tau}_j$ is a root-mean-square within-line, within-sample-type replicate standard deviation. It measures the variability of a single deposited measurement, which is a different quantity from the standard error of a difference between means and from the standard error of $\widehat{\theta}_j$. The EV arm is the more variable of the two in this deposit: under the primary source-complete input with the bovine-reference exclusion, the median within-sample-type scale is 0.567 for the EV preparation and 0.377 for the whole-cell proteome, against a pooled 0.485, and in the unfiltered analysis the three quantities are 0.567, 0.391 and 0.493. Pooling therefore sits between standardizing by the EV arm and standardizing by the whole-cell arm, since $|\theta_j|/\tau_{\mathrm{V}j} \leq |\theta_j|/\tau_j \leq |\theta_j|/\tau_{\mathrm{W}j}$ whenever the EV arm is the more variable. We report the pooled scale because it is symmetric in the two sample types, and we give both sample-type-specific scales in Table S3.

Second, the estimand is a finite-panel quantity. It is the average EV-minus-whole-cell difference over the lines studied, relative to replicate variability within those lines. These lines are not a probability sample of bladder or colorectal cancer, and we make no population statement. The $n_d$ cell lines are the sample size of the test; the 2,113 groups, the retained interactions and the permutation draws are not replicates of it.

Third, the number of reference categories passing the multiple-testing threshold depends on effect magnitude, between-line variation, sample size and the assumptions of the statistical model. The $t$ test on $n_d - 1$ degrees of freedom has no positive minimum attainable $p$ value; for $n_d = 3$, $p = 1 - |t|/\sqrt{t^2 + 2}$, whose infimum is zero. What three lines cost is power rather than reachable significance. The exact two-sided sign-flip test over the line contrasts does have a positive minimum, $2/2^6 = 0.031$ for the six bladder lines and $2/2^3 = 0.25$ for the three colorectal lines, the latter beyond the reach of any multiplicity correction at the 5% level. We therefore report the $t$ test throughout, and the sign-flip test where it bounds what a panel can establish (Section S4.3). Benjamini–Hochberg requires valid marginal $p$ values and a dependence condition that we have not established for correlated recipient scores, and two-way centering can induce negative dependence, so we report BH-adjusted values at a nominal 5% threshold rather than claiming a guaranteed false discovery rate.

#### Frozen-reference single-sample portability and degree-balanced ligand baseline

Within-cohort sender centering ($\alpha_{sp}$) ensures near-zero-mean sender slots inside a balanced multi-sample panel, whereas scoring a single newly acquired EV mass-spectrometry proteome in isolation requires a fixed external calibration so that adding one sample never alters previously computed scores. We therefore lock a frozen reference calibration (frozen_reference_calibration.npz, frozen_reference_manifest.json, and frozen_reference_interactions.tsv; exposed via `evchat_score_new_sample` and scripts/04_score_new_sample.py) constructed from the 108-profile Hoshino human EV sender panel (Hoshino et al., 2020) paired with the 2,113-group healthy CELLxGENE Census across the $P = 799$ non-degenerate bovine-excluded signaling slots (from 800 detected interactions), storing the frozen sender mean $\bar{\lambda}_p^{\text{ref}}$, sender scale $s_p^{\lambda,\text{ref}}$, and clipped standardized recipient slot matrix $\beta_{hp}^{\text{ref}}$. A single new EV proteome is ranked over $[0, 1]$ on its non-bovine detected human genes (zero for undetected symbols), projected onto the frozen 799-slot universe via $\alpha_{sp}^{\text{new}} = h_3\big((\lambda_{sp} - \bar{\lambda}_p^{\text{ref}})/s_p^{\lambda,\text{ref}}\big)$, and evaluated by Equation S7 without refitting reference moments. Scoring Lourenço bladder profiles individually produces scores identical to joint 36-sample batch evaluation to machine precision (maximum single-vs-batch difference $|\Delta Z| = 6.66 \times 10^{-15}$), and out-of-cohort Lourenço EV-minus-cell category contrasts under the frozen Hoshino calibration agree closely with within-cohort calibration across all 656 recipient categories (Spearman $\rho = +0.940$, 91.6% sign agreement, 392 nominal 5% BH discoveries, median EV communication shift $|\Delta| = 3.06$ replicate SDs; Heck colorectal $\rho = +0.717$, 73.3% sign agreement; Table S17).

To verify that multi-receptor fan-out and repeated database entries in CellChatDB do not drive EVChat's biological conclusions, we also evaluate a deduplicated degree-balanced ligand baseline. Collapsing exact duplicate ligand–receptor subunit rows ($455 \rightarrow 451$ unique pairs across $|U| = 109$ unique sender ligand complexes $u \in U$ in the primary bladder cohort) and averaging recipient expression equally across each sender ligand's distinct partner receptors $\mathscr{R}(u)$,

$$B_{sh} = \frac{1}{|U|} \sum_{u \in U} \lambda_{su} \bar{\eta}_{hu}, \qquad \bar{\eta}_{hu} = \frac{1}{|\mathscr{R}(u)|} \sum_{r \in \mathscr{R}(u)} \eta_{hr}, \tag{S11}$$

yields an uncentered ligand-balanced availability $B_{sh}$ and a slot-standardized LR compatibility counterpart $Z_{\text{bal},sh}$ (applying Equation S7 over the $|U|$ deduplicated sender ligands) in which every detected sender ligand carries equal $1/|U|$ weight regardless of receptor degree. Across all 36 Lourenço profiles, per-sample recipient rankings correlate strongly between EVChat and the degree-balanced baseline (median Spearman $\rho = +0.923$ for $B$ versus $A$, interquartile range 0.916–0.929; median $\rho = +0.856$ for $Z_{\text{bal}}$ versus $Z$), and paired six-line EV-minus-whole-cell category contrasts preserve lineage polarity across the 656 cell types ($\rho = +0.889$ for $B$ versus $A$; $\rho = +0.855$, 86.1% sign agreement, and 439 nominal 5% BH discoveries for $Z_{\text{bal}}$ versus $Z$; Table S17).

### S2 Source identification rules and protein eligibility

Each deposit was processed under the identification rules its own source article describes. We report the rule set, the row counts at every step, and the points at which our implementation differs from the source, so that the eligible protein set behind every result is reconstructible.

#### S2.1 Rules applied

**Bladder, PXD071837.** The source retained proteins at 1% false discovery rate, absent from the contaminant list, and with at least two unique peptides (Lourenço et al., 2026). The deposited table arrives restricted to the high-confidence category. We removed contaminant-flagged rows (7,876 to 7,736) and required at least two unique peptides (7,736 to 6,902), which collapsed to 6,889 gene-level entries.

The source states two further steps: zeroing abundances for proteins with fewer than two peptide spectrum matches—approximated in the deposited table by setting positive entries whose run-specific `Found in Sample` column differs from `High` (`Peak Found` or `n/a`) to zero—and retaining only proteins present in all three replicates within at least one condition. The deposited spreadsheet does not pre-apply either step: those non-`High` entries carry a positive normalized abundance alongside the `Peak Found` or `n/a` flag, so ranking positive values without inspecting the flag column retains MS1 chromatographic peak-transfer entries. Across the 6,902 master protein rows retained after requiring at least two unique peptides ($80,245$ positive EV-preparation values and $113,507$ positive whole-cell values), $43,106/80,245$ (53.7%) positive EV values and $22,736/113,507$ (20.0%) positive whole-cell values carry the explicit `Peak Found` label; including the additional 664 EV (0.83%) and 212 whole-cell (0.19%) positive entries marked `n/a` yields $43,770/80,245$ (54.5%) EV and $22,948/113,507$ (20.2%) whole-cell non-`High` entries ($66,718$ zeroed positive entries in total; provenance/filter_ledger_stepwise.csv). Because the `High` identification flag does not itself certify two spectra in every retained run, 195 protein rows have fewer protein-level total PSMs than twice their positive `High` run count (for example, SHROOM3 has 32 total PSMs across 22 positive `High` runs; provenance/bladder_psm_bound.csv); only two eligible sender ligands are affected (COL4A3 and IL6), and removing their 13 interactions leaves 442 interactions, 107 eligible ligands, and 472/656 BH discoveries.

Our primary analysis applies the source study’s `High` identification flag and replicate-completeness rule. Zeroing those 66,718 non-`High` positive abundances and requiring presence across all three replicates of at least one condition retains 6,629 master protein rows (compared with the 6,613 proteins reported in the source article text); removing 10 rows without an HGNC gene symbol and collapsing 3 shared-symbol isoforms by per-sample maximum leaves 6,616 unique human gene-level entries (identical whether replicate completeness is enforced before or after gene-symbol collapse), and 6,177 human genes after excluding the 642 bovine-serum homolog symbols. To evaluate sensitivity to omitting both the `High` identification flag and replicate-completeness steps, we also report throughout a labeled sensitivity input that stops after the contaminant and two-unique-peptide filters at 6,889 gene-level entries.

**Colorectal, PXD037651.** The source reports a 1% false discovery rate at both peptide and protein level, uses unique peptides only without a minimum count, removes potential contaminants, and drops accessions without an HGNC symbol (Heck et al., 2023). We retained the rows that the deposited table places in its high protein-confidence category and removed contaminant-flagged rows: the EV table fell from 3,119 rows to 2,822 and then 2,682, and the whole-cell table from 6,890 to 6,487 and then 6,399. We applied no unique-peptide threshold because the source states none, keeping each deposit under its own published identification protocol.

Before these rules were applied, the colorectal EV table retained 297 rows outside the high-confidence category and 146 contaminant-flagged rows, including TGFB1, ICAM1 and TNXB at medium confidence and COL3A1 under a contaminant flag. Because those proteins can influence ligand–receptor scoring directly, explicit eligibility filtering is documented here.

#### S2.2 Consequences for depth

The primary and sensitivity bladder inputs differ mainly in apparent EV proteome depth. Measured after the bovine-reference exclusion, the mean number of gene-level entries with a positive abundance is 1,665.8 per EV preparation against 4,702.7 per whole-cell sample under the primary input (a 2.82-fold whole-cell-to-EV ratio), compared with 4,042.0 against 5,912.3 under the sensitivity input (a 1.46-fold ratio). The gene universe is 6,177 under the primary input and 6,444 under the sensitivity input. Before the bovine-reference exclusion the corresponding counts are 2,012 against 4,988 under the primary input (Table S7) and 4,449 against 6,294 under the sensitivity input; colorectal depth is 2,322 against 4,083. Applying the source study’s `High` identification flag and replicate-completeness rule removes non-`High` and MS1 peak-transfer entries that disproportionately inflate sparse EV runs.

Eligible interactions follow the same pattern. Under the primary input 455 interactions are eligible with all retained ligands and 144 under the restriction to ligands annotated as membrane-anchored, compared with 474 and 149 under the sensitivity input; the colorectal counts are 266 and 93.

Scored with the exact permutation moments, the bladder LR compatibility score ($Z$) across all 455 bovine-excluded interactions returns 478 of the 656 reference categories past the nominal 5% BH threshold at a median absolute EV communication shift ($|\Delta|$) of 4.830 pooled replicate standard deviations under the primary input, compared with 498 categories at a median $|\Delta|$ of 6.059 under the sensitivity input omitting the `High` identification flag and completeness filters. The direction of the compartment contrast is preserved across both inputs while its magnitude is more conservative under the source-complete rule.

#### S2.3 What the sources report about their preparations

Table S13 records the culture, separation, characterization and proteomic processing of both deposits, distinguishing what each source reports from what it leaves unstated. We made no new EV preparations and performed no new characterization, so this table documents what the source data can support (Welsh et al., 2024; EV-TRACK Consortium et al., 2017). Both studies conditioned their cells in EV-depleted fetal bovine serum, prepared in house by ultracentrifugation in the bladder study and purchased in the colorectal study, and both separated EVs by differential ultracentrifugation with the same two-step g-force and duration. They differ in temperature, in the clearing steps, in whether a wash is described, and in how EV and non-EV markers were assessed.

### S3 Data considered and data used

#### S3.1 Why these two deposits

The design the primary multi-line carcinoma question requires is narrow: paired EV-preparation and whole-cell proteomes across multiple human cancer lines, with repeated measurements on both sides, acquired in one laboratory, with a usable protein-level matrix in a public repository. We surveyed the paired-proteome deposits available to us and two epithelial carcinoma cohorts met that multi-line design (complemented by the single-line replicate-paired SEC AML cohort PXD061404 and extended EV cohorts in Section S6). Table S10 lists what was considered and why each was kept or set aside.

#### S3.2 Recipient reference

The candidate recipient side is the CELLxGENE Census, version 2025-11-08, restricted to primary data (`is_primary_data == True`) and primary tissue (`tissue_type == "tissue"`, with queries iterated by `tissue_general` and split into `disease == "normal"` for the healthy reference and non-normal disease slices—including `tissue_general == "lung"` and `disease == "lung adenocarcinoma"` for the 47 primary lung-TME groups, excluding extrapulmonary metastatic sites—for the disease reference). Cells were grouped by tissue, cell type and disease state; groups below 100 cells were dropped, and up to 300 cells were sampled from each larger group, so the transcript abundance estimates come from the sampled cells rather than from every eligible cell in the Census. Genes were restricted to the ligand–receptor union, 1,594 symbols. The healthy subset used here is 2,113 tissue-specific groups over 30 tissue labels, carrying $J = 656$ distinct cell-type labels, the reference categories of every result. One of the 656 labels is `unknown` and covers 21 groups; it is retained so that the multiplicity correction is taken over the reference as built rather than over a reference pruned after seeing results.

##### Donor provenance

Donor depth is uneven across the reference. The median group draws on 17 donors, while 78 of the 2,113 groups draw on one. Urinary bladder is the only one of the 30 tissues in which every group is single-donor: all 14 healthy bladder groups come from one donor, a 21-year-old male profiled on 10x $3'$ v3, spread over three dataset identifiers, with each of the 14 cell types contributed by exactly one of those identifiers and no cell type shared between them.

Three things follow, and they apply wherever a bladder-specific reference profile is used. Cell type and source dataset are perfectly confounded within bladder, so no contrast between two bladder cell types can be separated from a difference between datasets. Leaving out a dataset deletes whole cell types rather than perturbing them. And there is no donor-level replication, so a bladder-specific result does not generalize across people.

Re-drawing the 300-cell sample per group across 10 fresh random seeds, and rebuilding the profiles from all 29,498 eligible cells under the primary input, leaves the contrast direction of all 14 bladder groups unchanged across every rebuild (with 10 of the 11 primary-significant groups passing nominal BH 5% in all 11 rebuilds; fibroblast remains positive at $+0.54$ to $+2.47$ and passes BH 5% in 1 of 11 rebuilds, while the T cell group stays negative at $-6.75$ to $-5.16$ and passes BH 5% in all 11). This check establishes stability to cell subsampling within the Census release, while donor-level generalization awaits multi-donor bladder atlases.

### S4 Secondary analyses

These are analyses of the same question that bear on how the main result should be read.

#### S4.1 The reverse direction

The primary paired carcinoma analysis evaluates the ligand-signaling mode ($L_s \rightarrow R_h$), in which the sender supplies the ligand and the candidate recipient cell type supplies the receptor transcript abundance. The complementary receptor-docking mode ($R_s \leftrightarrow L_h$) is also biologically plausible (and is evaluated for primary human T-cell EVs in Section S6), since an EV preparation displaying an integrin or another adhesion receptor could engage a counter-ligand or matrix protein presented by a recipient cell. We repeated the bladder analysis in that reverse direction under the primary input and exact closed-form LR compatibility score ($Z$) with the bovine-reference exclusion (Table S11). In the reverse direction the membrane-anchoring restriction is applied to the receptor side, which is the side the EV preparation supplies there, so the two restricted rows filter different molecules.

Under the primary input, when the EV preparation supplies the receptor on identical slot sets, no reference category passes the nominal BH 5% threshold under standardized $Z$ either across all 390 eligible interactions (median $|\Delta| = 2.15$, T and NK median $-1.86$) or across the 377 membrane-anchored receptor interactions (median $|\Delta| = 2.26$, T and NK median $-2.36$), compared with 478 and 308 categories when the EV preparation supplies the ligand (median $|\Delta| = 4.83$ and 3.51). However, on the exact same 390 and 377 receptor-docking interaction slots, complementary log-specificity $S$ yields 332 and 352 discoveries (median $|\Delta| = 3.14$ and 3.27; T and NK medians $-6.27$ and $-6.45$; Table S11). Under the sensitivity input omitting the `High` flag and completeness filters, reverse docking yields 82 and 91 categories under $Z$ versus 402 and 398 under $S$. Thus, while primary ligand-signaling ($L_s \rightarrow R_h$) is consistent across both $Z$ and $S$, reverse-docking significance depends on the scoring rule, so a ligand-only attribution is not supported under $S$.

#### S4.2 Uncentered LR availability ($A$)

Uncentered LR availability ($A$) is higher in the EV preparation than in the whole-cell proteome for 645 of the 656 reference categories, 575 of them past the nominal threshold at a median absolute EV communication shift ($|\Delta|$) of 6.47 pooled replicate standard deviations. Interaction-entering ligands are detected in 0.537 of sample-by-interaction slots on the EV side against 0.405 on the whole-cell side, and where detected their mean ranks are 0.540 and 0.438. Omitting the source study's `High` identification flag and completeness steps gives 656 of 656 categories, 641 past the threshold at 14.9, with detected fractions of 0.766 and 0.778 and mean ranks of 0.617 and 0.379. A near-uniform shift of that kind may arise from the composition of what a shallower preparation misses.

Under $A$ the two sample types order the candidate recipients similarly. Taking the median over cell lines, the Spearman correlation between the EV-preparation and the whole-cell ordering of the 655 named reference categories is $+0.937$ in bladder and $+0.834$ in colorectal, with top-10 overlaps of 0.90 and 0.80 and a median absolute rank change of 27.5 positions in bladder. The centered scores reverse the ordering: $-0.548$ for the LR compatibility score ($Z$) and $-0.242$ for the signed LR log-specificity ($S$) in bladder, and $-0.662$ for $Z$ in colorectal, with a top-10 overlap of 0.00 in each. Replicate-to-replicate correlations within a sample type stay high throughout, from 0.871 to 0.998 across the scores and deposits, so the reversal is not measurement noise.

The reversal follows from the construction of the centered scores, and the mechanism is an identity rather than an empirical tendency. Write $\ell_{sh} = \log A_{sh}$ and let $\delta$ denote the EV-minus-cell mean contrast. At group level with common calibration the signed two-way centered LR log-specificity ($S$) satisfies

$$\delta S_h \;=\; \delta \ell_h \;-\; \mathrm{mean}_{h'}\, \delta \ell_{h'},$$

so a contrast that is constant across groups gives $\delta S_h = 0$ exactly. A shift shared by all categories therefore vanishes under centering. What produces the reversal is that subtracting each group's mean across samples removes the midpoint of the two sample-type means whenever the panel contains equal numbers of each, which makes the two sample-type profiles exact negatives of one another up to an additive constant. On these data the mean LR log-specificity profile of the 18 EV samples and that of the 18 whole-cell samples have Spearman and Pearson correlation $-1.0000$ and sum to zero to machine precision, against a profile standard deviation of $9.5 \times 10^{-2}$. The per-line correlations above are diluted versions of that identity. The log-$A$ contrast is itself not constant across categories, with mean 0.602 and standard deviation 0.188. The negative correlations are therefore a statement about score-dependent relative ordering, and centering changes the estimand rather than revealing a physical recipient preference. Consistent with this identity, holding the 375 shared cohort/frozen bladder slots and recipient calibration fixed while switching only sender calibration from within-cohort to the frozen Hoshino reference shifts the median within-line EV–cell rank correlation across the 655 named categories from $-0.476$ to $+0.139$ (bladder_fixed_slot_calibration.csv).

Uncentered LR availability ($A$) has one distinct role: its non-negative level orders candidate recipient cell types by total rank-weighted ligand–receptor availability rather than isolating selective reallocation. By contrast, signed EV-minus-cell differences in $A$ remain non-trivial: under the primary input, $A$ is higher in the EV preparation than in whole cells for 645 of 656 categories with 575 past the nominal threshold, while under the sensitivity input the corresponding counts are 656 and 641. Treating uncentered LR availability ($A$) as a descriptive cargo-breadth and magnitude check alongside centered $Z$ and signed $S$ is therefore informative.

##### S4.3 The colorectal membrane-restricted count

In the colorectal deposit with the restriction to ligands annotated as membrane-anchored, the LR compatibility score ($Z$) returns 393 of the 656 reference categories past the nominal threshold from 93 retained interactions (Table S9), far above the counts its neighboring settings return and above the colorectal counts with all retained ligands.

The count is correctly computed, and replicate variability cannot explain it. The pooled replicate SD $\widehat{\tau}_j$ scales the reported EV communication shift $\widehat{\Delta}_j$ and does not enter the test statistic, which divides the mean of the three cell-line contrasts by the between-line standard deviation of those same three contrasts. What produces the count is that the three cell-line contrasts are close to one another: the median between-line standard deviation is 0.368 among the categories that pass the threshold against 0.871 among the rest. A $t$ test on two degrees of freedom turns three similar numbers into a small $p$ value, so this count reports the agreement of three cell lines rather than the size of the difference. The exact two-sided sign-flip test over the three cell-line contrasts, whose minimum attainable $p$ is 0.25, declares no category significant. The per-category line contrasts, between-line standard deviations, degrees of freedom and raw and adjusted $p$ values are in `DataS1_per_label_effects.csv`.

### S5 Supplementary tables

Table S2: **Replicate agreement in the bladder deposit, summarized by comparison.** Pearson correlation between samples, computed on the within-sample abundance ranks used by the score, under the primary source-complete input of Section S2. The EV arm is the less reproducible of the two sample types, which is why the pooled replicate SD is weighted toward it.

| Comparison | Sample pairs | Mean $r$ | Minimum $r$ |
|---|---:|---:|---:|
| EV-preparation measurements, same line | 18 | 0.879 | 0.779 |
| Whole-cell measurements, same line | 18 | 0.978 | 0.969 |
| Different lines, same sample type | 270 | 0.769 | 0.563 |

Table S3: **Replicate agreement per cell line, and the sample-type-specific replicate SDs.** Top, Pearson correlation between the three deposited measurements of each line and sample type, on the same within-sample rank matrix used by the score. Bottom, the median within-sample-type standard deviation of the exact closed-form LR compatibility score ($Z$) across the 656 reference categories, given separately for each sample type and pooled, under the unfiltered analysis and under the bovine-reference exclusion. Both panels use the primary source-complete input of Section S2.

| | EV preparation | | Whole-cell proteome | |
|---|---:|---:|---:|---:|
| Cell line | Mean $r$ | Minimum $r$ | Mean $r$ | Minimum $r$ |
| 253J | 0.833 | 0.779 | 0.981 | 0.980 |
| J82 | 0.852 | 0.833 | 0.976 | 0.973 |
| RT112 | 0.901 | 0.893 | 0.977 | 0.970 |
| SW780 | 0.897 | 0.870 | 0.979 | 0.978 |
| T24 | 0.901 | 0.893 | 0.980 | 0.977 |
| UMUC3 | 0.889 | 0.875 | 0.974 | 0.969 |
| *Median within-sample-type standard deviation of the score* | | | | |
| Analysis | EV only | Whole cell only | Pooled | |
| Unfiltered | 0.567 | 0.391 | 0.493 | |
| Bovine-reference exclusion | 0.567 | 0.377 | 0.485 | |

Table S4: **Ligand–receptor interactions entering each analysis, by class.** Bladder deposit under the primary source-complete input of Section S2, scored against the reference of 2,113 tissue-specific groups carrying 656 category labels. An interaction is retained when every subunit of its ligand is present in the sender table and every subunit of its receptor is present in the recipient reference with positive profile variation. Restricting to ligands annotated as membrane-anchored removes the ECM–receptor class entirely and almost all of the secreted-signaling class.

| Interaction set | Secreted signaling | Cell–cell contact | ECM–receptor | Total |
| --- | ---: | ---: | ---: | ---: |
| All proteins | 141 | 186 | 311 | 638 |
| Bovine-reference exclusion | 112 | 160 | 183 | 455 |
| Detected in all 36 runs (strict) | 3 | 0 | 13 | 16 |
| Detected per line & arm ($\geq 1$ rep.) | 3 | 7 | 14 | 24 |
| Membrane-anchored ligands only | 2 | 142 | 0 | 144 |

Table S5: **The twenty depth-matched down-sampling runs.** Each run removes detected proteins at random from every whole-cell sample until it matches the mean depth of that line's EV preparations, recomputes within-sample ranks, and repeats the exact closed-form LR compatibility ($Z$) analysis under the primary source-complete input of Section S2 with the bovine-reference exclusion. Counts are reference categories of 656 with a nominal BH-adjusted $p < 0.05$ (range 306 to 435, median 390.5), and the effect $|\Delta|$ is the median absolute EV-minus-whole-cell difference in pooled replicate standard deviations over all 656 categories (overall median 2.58).

| Run | Categories | Median $\lvert\Delta\rvert$ | Run | Categories | Median $\lvert\Delta\rvert$ |
| ---: | ---: | ---: | ---: | ---: | ---: |
| 1 | 390 | 2.69 | 11 | 418 | 2.79 |
| 2 | 435 | 2.93 | 12 | 357 | 2.41 |
| 3 | 417 | 2.56 | 13 | 306 | 2.11 |
| 4 | 340 | 2.21 | 14 | 369 | 2.37 |
| 5 | 355 | 2.55 | 15 | 360 | 2.76 |
| 6 | 312 | 2.48 | 16 | 425 | 2.61 |
| 7 | 393 | 2.74 | 17 | 420 | 3.10 |
| 8 | 363 | 2.48 | 18 | 422 | 2.86 |
| 9 | 411 | 2.69 | 19 | 428 | 2.86 |
| 10 | 381 | 2.48 | 20 | 391 | 2.19 |

Table S6: **The 37 CellChatDB ligands that overlap the external bovine reference, and where they sit in each sample type.** Mean within-sample abundance rank over the 18 samples of each sample type, on a scale from 0 to 1, under the primary source-complete input of Section S2, for the detected CellChatDB ligands whose gene symbol appears in the published catalog of proteins reported in fetal bovine serum of Morales-Sanfrutos et al. (2026). Rows are ordered by EV-preparation rank. Nine ligands exceed a mean EV rank of 0.95, and 33 of 37 rank higher in EV preparations than in whole-cell samples (exceptions: ITGB1, ANXA1, F11R, CD55). The full 642-gene list is archived in Data S3.

| Gene | EV | Cell | Gene | EV | Cell | Gene | EV | Cell |
| --- | --- | --- | --- | --- | --- | --- | --- | --- |
| THBS1 | 0.99 | 0.60 | C3 | 0.99 | 0.15 | FN1 | 0.99 | 0.55 |
| VTN | 0.99 | 0.00 | AGRN | 0.97 | 0.64 | COL6A1 | 0.97 | 0.24 |
| F2 | 0.96 | 0.00 | C4A | 0.96 | 0.14 | ITGB1 | 0.95 | 0.97 |
| LAMB1 | 0.93 | 0.81 | THBS4 | 0.89 | 0.01 | ANXA1 | 0.87 | 0.95 |
| PLG | 0.86 | 0.00 | COMP | 0.86 | 0.00 | APOB | 0.86 | 0.20 |
| COL6A3 | 0.84 | 0.25 | ITGB3 | 0.84 | 0.26 | CNTN1 | 0.82 | 0.00 |
| C5 | 0.76 | 0.00 | COL1A1 | 0.75 | 0.09 | TNC | 0.73 | 0.06 |
| COL6A2 | 0.67 | 0.11 | RBP4 | 0.62 | 0.00 | COL1A2 | 0.57 | 0.02 |
| POSTN | 0.54 | 0.04 | VWF | 0.53 | 0.00 | PTPRS | 0.53 | 0.23 |
| APOA1 | 0.44 | 0.00 | APOE | 0.41 | 0.00 | F11R | 0.26 | 0.53 |
| COL6A6 | 0.22 | 0.00 | VCAM1 | 0.21 | 0.18 | PTPRC | 0.21 | 0.00 |
| PROS1 | 0.19 | 0.13 | CD55 | 0.17 | 0.27 | THY1 | 0.04 | 0.02 |
| PDGFC | 0.00 | 0.00 | | | | | | |

Table S7: **Proteins detected per sample in the bladder deposit.** Gene-level entries with a positive normalized abundance under the primary source-complete input of Section S2, before the bovine-reference exclusion, over the three deposited measurements of each line and sample type, with the ratio of the whole-cell to EV-preparation means within each line. Per-sample values for both deposits are archived in `TableS7_depth_per_sample.csv`.

| | EV preparation | | | Whole-cell proteome | | | |
| --- | --- | --- | --- | --- | --- | --- | --- |
| Cell line | Mean | Minimum | Maximum | Mean | Minimum | Maximum | Ratio |
| 253J | 1,886 | 1,765 | 1,949 | 5,122 | 5,088 | 5,187 | 2.72 |
| J82 | 1,561 | 1,505 | 1,644 | 4,979 | 4,951 | 5,030 | 3.19 |
| RT112 | 2,101 | 1,870 | 2,238 | 4,726 | 4,643 | 4,788 | 2.25 |
| SW780 | 2,452 | 2,172 | 2,601 | 4,940 | 4,875 | 5,039 | 2.02 |
| T24 | 1,924 | 1,858 | 2,002 | 5,091 | 5,064 | 5,105 | 2.65 |
| UMUC3 | 2,148 | 1,998 | 2,315 | 5,067 | 5,033 | 5,111 | 2.36 |
| All | 2,012 | | | 4,988 | | | 2.48 |

Table S8: **Recipient lineage medians under each analysis and both deposits.** Median paired EV-minus-whole-cell difference in pooled replicate standard deviations, by lineage of the candidate recipient cell type, under the primary source-complete input of Section S2 and exact closed-form $Z$. The common-gene column is the relaxed 820-protein depth control requiring at least one positive replicate per line and compartment (24 interactions; retaining 1,400 zero entries across runs); every other column applies the bovine-reference exclusion. $Z$ is the LR compatibility score and $S$ is the signed two-way centered LR log-specificity. Lineages are assigned by regular expression match on the Cell Ontology label, and the number of reference categories carrying each lineage is given in the last column. Under the sensitivity input the bladder all-ligand $Z$ column reads, in the same row order, +9.9, +7.9, +5.9, −3.0, −5.5, +1.6, −1.0 and −9.3.

| | Bladder | | | | | Colorectal | | |
|---|---|---|---|---|---|---|---|---|
| Recipient lineage | Common | All, $Z$ | Memb., $Z$ | All, $S$ | Memb., $S$ | All, $Z$ | Memb., $Z$ | Categories |
| Endothelial cells | −0.4 | +6.2 | +3.3 | +4.3 | +4.9 | +3.9 | +4.7 | 39 |
| Epithelial cells | +6.8 | +6.0 | +1.8 | +5.4 | +1.6 | +7.6 | +10.4 | 131 |
| Fibroblast, stromal and muscle | +0.2 | +4.0 | +5.5 | +3.9 | +5.2 | +0.9 | +7.7 | 65 |
| Myeloid cells | +0.6 | −2.8 | +0.8 | +0.4 | +0.4 | −5.2 | −3.3 | 62 |
| B and plasma cells | +0.1 | −4.7 | −1.4 | −1.3 | −0.8 | −2.4 | +0.9 | 32 |
| Other | +2.8 | +2.9 | +1.5 | +4.1 | +1.8 | +3.2 | +7.4 | 164 |
| Neural and glial cells | +6.9 | +3.7 | +4.2 | +4.7 | +4.2 | +6.7 | +5.6 | 86 |
| T and NK cells | −4.5 | −8.4 | −6.8 | −7.7 | −5.8 | −5.1 | −7.0 | 77 |

Table S9: **The colorectal replication, beside the bladder deposit.** Both deposits under both scores and both interaction sets, with the bovine-reference exclusion applied throughout and the exact permutation moments used for the LR compatibility score ($Z$). The primary columns apply the bladder source study's complete identification rule; the sensitivity columns omit its `High` identification flag and completeness steps. The colorectal rows are unaffected by that choice. Counts are reference categories of 656 with a nominal BH-adjusted $p < 0.05$, and the effect $|\Delta|$ is the median absolute difference in pooled replicate standard deviations over all 656 categories. With three cell lines the colorectal paired test has two degrees of freedom, so its counts are bounded by panel size. The membrane-restricted colorectal count under the LR compatibility score ($Z$), in italics, is examined in Section S4.3, where an exact sign-flip test declares no category significant.

| | | Primary input | | | Sensitivity input | | |
|---|---|---|---|---|---|---|---|
| Deposit | Score and interaction set | Int. | Cat. | Median $\lvert\Delta\rvert$ | Int. | Cat. | Median $\lvert\Delta\rvert$ |
| Bladder, 6 lines | LR compatibility ($Z$), all retained | 455 | 478 | 4.83 | 474 | 498 | 6.06 |
| Bladder, 6 lines | LR log-specificity ($S$), all retained | 455 | 447 | 4.51 | 474 | 426 | 4.43 |
| Bladder, 6 lines | LR compatibility ($Z$), membrane-only | 144 | 308 | 3.51 | 149 | 232 | 2.26 |
| Bladder, 6 lines | LR log-specificity ($S$), membrane-only | 144 | 364 | 3.17 | 149 | 157 | 2.12 |
| Colorectal, 3 lines | LR compatibility ($Z$), all retained | 266 | 4 | 5.26 | 266 | 4 | 5.26 |
| Colorectal, 3 lines | LR log-specificity ($S$), all retained | 266 | 0 | 8.75 | 266 | 0 | 8.75 |
| Colorectal, 3 lines | LR compatibility ($Z$), membrane-only | 93 | *393* | *6.73* | 93 | *393* | *6.73* |
| Colorectal, 3 lines | LR log-specificity ($S$), membrane-only | 93 | 4 | 4.67 | 93 | 4 | 4.67 |

Table S10: **Public EV and paired whole-cell proteome deposits assessed across the study.** “Usable” indicates a protein-level matrix with an interpretable sample-to-condition map and repeated measurements supporting the relevant estimand.

| Deposit | Used | Role and design |
| --- | --- | --- |
| PXD071837, bladder, 6 lines | yes | Triplicate dUC EV preparations and whole-cell lysates per line in one laboratory (Lourenço et al., 2026). Primary paired line-level analysis. |
| PXD037651, colorectal, 3 lines | yes | Same paired dUC versus whole-cell design in an independent carcinoma lineage and laboratory (Heck et al., 2023). Cross-cohort replication. |
| PXD061404, acute myeloid leukemia | yes | Triplicate SEC-purified EVs, parent MLL-AF9 suspension cells, and unfractionated conditioned medium (Blöchl et al., 2025). Orthogonal SEC isolation and hematopoietic contrast (Section S6). |
| PXD015210, breast sublines | yes | Triplicate EV proteomes across parental and five organotropic MDA-MB-231 sublines (Hoshino et al., 2015; Rodrigues et al., 2019). Proteome detection-depth / core-EV PC1 audit. |
| PXD018301, multi-tumor & surgical explants | yes | 108 human cell-line EVs, 14 paired serum-free human surgical lung-adenocarcinoma versus adjacent-normal explants, and 16 plasma EVs (Hoshino et al., 2020). Multi-tumor and matched-TME analysis. |
| PXD075986, primary human T-cell EVs | yes | Non-activated and anti-CD3/CD28-activated primary human T-cell EVs (Hu et al., 2026). Primary lymphocyte EV signaling and APC docking contrast. |
| PXD043959, microglia | no | Murine proteome; the single-cell recipient reference analyzed here is human. |
| Haraszti and colleagues, three lines | no | The three mesenchymal stromal cell EV replicate columns are byte-identical in the deposited file. |
| PXD024304 and PXD024300, breast | no | Deposited EV columns lack a cell-line map and quantify only 389 proteins. |
| PXD012162, breast | no | Deposited matrices are pre-imputed, preventing separation of non-detections from low abundances. |

Table S11: **The EV-minus-whole-cell difference in both interaction directions under both $Z$ and $S$.** Bladder deposit, bovine-reference exclusion, evaluated on identical slot identities under standardized LR compatibility ($Z$) and two-way centered log-specificity ($S$), for both the primary source-complete input and the sensitivity input omitting the `High` identification flag and completeness filters of Section S2. The membrane-anchoring restriction is applied to whichever side the EV preparation supplies, so it retains a different interaction set in each direction.

| | | | Primary input | | | | Sensitivity input (no High/comp.) | | | |
| --- | --- | --- | --- | --- | --- | --- | --- | --- | --- | --- |
| Restriction | EV mode | Score | Slots | BH | Med. $\lvert\Delta\rvert$ | T/NK | Slots | BH | Med. $\lvert\Delta\rvert$ | T/NK |
| None | Signal | $Z$ | 455 | 478 | 4.83 | −8.41 | 474 | 498 | 6.06 | −9.28 |
| None | Signal | $S$ | 455 | 447 | 4.51 | −7.69 | 474 | 426 | 4.43 | −6.88 |
| None | Dock | $Z$ | 390 | 0 | 2.15 | −1.86 | 432 | 82 | 1.58 | −1.24 |
| None | Dock | $S$ | 390 | 332 | 3.14 | −6.27 | 432 | 402 | 3.66 | −4.00 |
| Membrane-anchored | Signal | $Z$ | 144 | 308 | 3.51 | −6.81 | 149 | 232 | 2.26 | −3.53 |
| Membrane-anchored | Signal | $S$ | 144 | 364 | 3.17 | −5.78 | 149 | 157 | 2.12 | −2.53 |
| Membrane-anchored | Dock | $Z$ | 377 | 0 | 2.26 | −2.36 | 419 | 91 | 1.74 | −1.51 |
| Membrane-anchored | Dock | $S$ | 377 | 352 | 3.27 | −6.45 | 419 | 398 | 3.60 | −4.21 |

Table S12: **Computational methods related to EV communication, grouped by the task each one performs.** A conceptual comparison of what each family takes as input and what it returns. The named examples are illustrative, and no external method in the table was evaluated on these data.

| Method family | Typical input | Intended output | Relationship to this study |
| --- | --- | --- | --- |
| Cellular ligand–receptor inference, e.g. CellChat, CellPhoneDB, LIANA | Sender and recipient cell profiles, usually RNA | Candidate cellular signaling relationships | Supplies the interaction resource and scoring context; applying it to an EV preparation is an additional choice of input sample type |
| Ligand-to-response inference, e.g. NicheNet | Candidate sender ligands and recipient responses | Ligands associated with recipient programs | A different output from receptor-based compatibility |
| Spatial and transport methods, e.g. COMMOT | Spatial profiles and interaction priors | Spatially constrained signaling relationships | Adds geometry; the cargo is still inferred from the sender cell |
| Multimodal frameworks, e.g. LIANA+, SingleCellSignalR | Protein or multimodal sender and recipient profiles | Candidate signaling relationships | Accepts a measured protein profile, which is the input used here |
| Measured EV-preparation proteins with recipient context, e.g. Raju and colleagues, Ziglari and colleagues | EV proteins and recipient molecular profiles | Candidate EV-related communication | The nearest substantive precedents, performed as analyses rather than released as tools |
| EV cargo-to-response and miRNA inference, e.g. EV-Net, miRTalk, mirCCC | Measured EV cargo or scRNA-seq miRNA proxies and recipient targets (Torrejón et al., 2026; Shao et al., 2025; Chen et al., 2026) | Candidate cargo-associated response genes or miRNA–target axes | Complementary downstream or transcript-based tools (alongside curated EV interaction databases such as EV-COMM (Chen et al., 2024)); none test paired EV-versus-cell protein substitution or serum/core-EV proteomics confounders |
| Present study | Paired EV and whole-cell proteomes (dUC & SEC), multi-tumor and serum-free surgical-explant EVs, primary human T-cell EVs, fixed healthy and TME atlases | Replicate-scaled communication divergence, confounder resolution, and lineage-specific recipient targeting | Direct proteomic substitution with closed-form standardization, depth thinning, and experimental confounder controls |

Table S13: **Source characterization of the two deposits.** What each source article reports about the material analyzed here. “Not stated” means the relevant methods section carries no such statement.

| Item | Bladder, PXD071837 (Lourenço et al., 2026) | Colorectal, PXD037651 (Heck et al., 2023) |
| --- | --- | --- |
| Medium and serum | Per-line ATCC-recommended medium with 10% EV-depleted fetal bovine serum, depleted in house by ultracentrifugation at 100,000 g for 70 min | RPMI 1640 with 10% commercial EV-depleted fetal bovine serum; depletion protocol not stated |
| Conditioning | 72 h, five 150 mm dishes of 20 mL each, 100 mL carried into isolation, 80–90% confluence at harvest, viability above 90% | 72 h, eight 175 $cm^2$ flasks of 23 mL each per line, with per-line harvest counts of 25–$42 \times 10^6$ cells per flask; viability not stated |
| Clearing | 500 g for 10 min then 3,000 g for 20 min at 10 °C; no filtration of the medium | 500 g for 5 min; no filtration of the medium |
| Separation | Differential ultracentrifugation, 12,000 g for 20 min then 100,000 g for 70 min, Optima XE-100 with a 45Ti rotor, at 10 °C | Differential ultracentrifugation, 12,000 g for 20 min then 100,000 g for 70 min, Optima XE-90, rotor not stated, at 4 °C |
| Wash or further separation | None described; the source names the absence of a wash as a purity limitation | A 21 mL phosphate-buffered saline wash is described for the particle-analysis aliquot; its application to the proteomics aliquot is not stated |
| Particle measurement | Nanoparticle tracking analysis, size mode 100–160 nm; transmission electron microscopy | Nanoparticle tracking analysis, mean sizes 109–158 nm and concentrations $2.6 \times 10^8$–$2.1 \times 10^9$ particles per mL; transmission electron microscopy |
| EV and non-EV markers | Scored from the LC-MS/MS data for conventional EV and non-EV markers; no immunoblot performed | Immunoblot for ALIX and TSG101, negative for GM130; markers also confirmed in the mass-spectrometry data |
| Whole-cell comparator | Cells washed in phosphate-buffered saline after trypsinization, lysed in RIPA buffer with protease inhibitors, cleared by centrifugation | Cells washed in cold phosphate-buffered saline, trypsinized, pelleted and lysed in RIPA buffer with protease and phosphatase inhibitors, collected at the same time as the EV medium |
| Mass spectrometry | Vanquish Neo chromatography with an Orbitrap Eclipse and FAIMS; acquisition mode deferred to a prior methods report; Proteome Discoverer 3.1 against the reviewed human proteome with the MaxQuant contaminant list | Easy-nLC 1000 with a Q Exactive HF, top-15 data-dependent acquisition, label-free quantification; Proteome Discoverer 2.3; sequence database not stated |
| Identification filtering | 1% false discovery rate, contaminant list excluded, at least two unique peptides; abundances zeroed for proteins with fewer than two peptide spectrum matches; proteins kept when quantified in all replicates of at least one condition | 1% false discovery rate at peptide and protein level, unique peptides only with no minimum count, potential contaminants removed, accessions without an HGNC symbol dropped |
| Replicate structure | Three deposited measurements per cell line and sample type. The source Results call them biological replicates, reporting proteins “consistently present across all biological replicates of at least one cell lysate or derived EV condition”; the source Methods state only “Three replicates from cell line-derived samples” and never state the culture, isolation and injection hierarchy | Three biological replicates and one technical measurement per condition, one isolation per replicate from eight pooled flasks; what makes the three independent is not stated |
| Reporting frameworks | MISEV2023 cited, with compliance claimed; no EV-TRACK identifier reported | MISEV2018 cited in support of the observed particle sizes; no compliance claim; no EV-TRACK identifier reported |

### S6 Extended multi-cohort proteomics, confounder controls, and immunological contrasts

#### S6.1 SEC-purified myeloid EVs (PXD061404) and proteome detection-depth / core-EV PC1 across breast cancer sublines (PXD015210)

To evaluate EV-versus-cell communication divergence under size-exclusion chromatography (SEC) in a non-adherent hematopoietic malignancy, we analyzed replicate-paired triplicate proteomes of SEC-purified EVs (`G3_EV_1..3`), parent MOLM-14 MLL-AF9 acute myeloid leukemia suspension cells (`G2_Cells_1..3`), and unfractionated conditioned medium (`G1_CM_1..3`) from Blöchl et al. (2025) (PRIDE PXD061404). Retaining non-contaminant `_HUMAN` entries and excluding the 642-symbol bovine serum list yielded 1,656 human-annotated gene symbols and 62 eligible CellChatDB signaling interactions across the 2,113 healthy CELLxGENE tissue-cell groups. Mean EV-minus-comparator differences were divided by pooled within-compartment replicate standard deviations to yield EV communication shifts ($\Delta$), and tested against zero by two-sided paired $t$ tests across matched replicates ($\mathrm{df} = 2$; Table S14 and DataS6_blochl_sec_hematopoietic.csv). On each cohort's full eligible interaction set, SEC-purified myeloid EVs shifted strongly toward T and NK lymphocytes relative to both parent suspension cells ($\Delta = +11.04$ replicate SD under $Z$, $+25.67$ under $S$) and unfractionated conditioned medium ($\Delta = +4.63$ under $Z$, $+6.95$ under $S$). However, restricting bladder, colorectal, and AML EV-minus-cell comparisons strictly to their 27 common interactions (matching pair, class, sender subunits, and recipient subunits, recalculated including centering and scale; three_cohort_T_NK.csv) gives T and NK medians of $-2.96$ (244/656 BH) for bladder, $+5.59$ (5/656 BH) for colorectal, and $+14.83$ (539/656 BH) for AML (Table S14). Thus, colorectal polarity depends on interaction coverage, and AML contributes a single MOLM-14 line in which lineage and SEC isolation vary together.

To test how coupled proteome detection depth and core-EV marker enrichment shape proteome-wide variation in an independent conditioned-medium EV panel, we next analyzed triplicate EV preparations from parental MDA-MB-231 and five organotropic breast cancer sublines in PRIDE PXD015210 (Hoshino et al., 2015; Rodrigues et al., 2019) ($n = 18$ runs spanning 6 sublines; 878 human genes, 16 represented canonical core-EV markers). In this panel, proteome PC1 explains 41.99% of centered rank variance and tracks proteome detection depth tightly ($r = +0.986$; detected protein count alone explains 41.06% of centered rank variance) alongside canonical core-EV marker rank ($m_s$, defined as the mean within-sample rank across the 16 represented markers; $r = +0.900$, $p = 3.7 \times 10^{-7}$ across runs; $r = +0.906$, $p = 0.013$ across subline means; marker rank alone explains 35.28%; joint fit explains 49.07% partitioned into 13.79% unique to depth, 8.01% unique to marker rank, 27.27% shared, and 50.93% residual; Table S14). Recomputing PC1 strictly on the 862 non-marker genes explains 41.50% of variance and retains $r = +0.888$ ($p = 8.6 \times 10^{-7}$) with the excluded markers, yet 2,230 of 5,000 (44.6%) uniform random 16-gene panels match or exceed the canonical panel's absolute correlation with full PC1 (NumPy `default_rng` seed 76). These measurements therefore identify a proteome detection-depth / core-EV axis rather than resolving vesicle purity or yield independently of depth. Evaluating both run-level ($n = 18$ runs) and subline-level ($n = 6$ subline means) brain-tropic versus other-subline gene abundance tests (rodrigues_organotropism_checks.csv; ACTB has constant within-run rank across preparations and its undefined unadjusted $p$ value enters the 878-gene BH family as 1) shows 81 nominal 5% BH discoveries (18-run unadjusted $t$ test, $\min q = 6.3 \times 10^{-10}$), 8 (18-run OLS adjusting for $m_s$, $\min q = 2.7 \times 10^{-6}$), 0 (unadjusted $n = 6$ sublines, $\min q = 0.233$), and 0 ($m_s$-adjusted $n = 6$ sublines, $\min q = 0.554$). Separately, with two brain-tropic and four other sublines, there are only 15 label allocations and the exact label-permutation $p$-value floor is $1/15 = 0.0667$; neither six-subline zero establishes absence of organotropism. Likewise, EVChat LR compatibility ($Z$) across 151 bovine-excluded signaling interactions yields 0/656 brain-tropic BH discoveries under all specifications ($\min q = 0.976$ at $n = 6$) and reduces apparent lung-tropic EVChat hits from 352/656 (18-run unadjusted) and 331/656 (18-run $m_s$-adjusted OLS) to 5/656 at the $n = 6$ subline level ($\min q = 0.013$).

Table S14: **Lineage median EV communication shifts for SEC-purified human AML EVs (PXD061404), matched 27-slot cross-cohort sensitivity, and proteome detection-depth / core-EV PC1 diagnostics across organotropic breast cancer sublines (PXD015210).** Top: median EV communication shifts ($\Delta$, EV-minus-comparator difference in pooled replicate SDs) comparing SEC-purified MOLM-14 EVs against parent cells and unfractionated conditioned medium (CM), followed by the 27-common-interaction EV-minus-cell sensitivity across bladder, colorectal, and AML. Bottom: subline-mean PC1 coordinates (41.99% variance explained), canonical core-EV marker ranks ($m_s$, 16 markers), detected gene counts, and variance-decomposition diagnostics in PXD015210 (Hoshino et al., 2015; Rodrigues et al., 2019).

| *SEC-purified human AML EVs (PXD061404; 62 bovine-excluded human interactions)* | | | | | |
| --- | ---: | ---: | ---: | ---: | ---: |
| Recipient lineage | EV−Cell ($Z$) | EV−Cell ($S$) | EV−CM ($Z$) | EV−CM ($S$) | Cat. |
| T and NK cells | +11.04 | +25.67 | +4.63 | +6.95 | 77 |
| Neural and glial cells | +11.99 | +15.83 | −1.65 | −0.37 | 86 |
| Endothelial cells | +2.65 | +8.76 | −6.58 | +8.34 | 39 |
| Fibroblast, stromal and muscle | +1.20 | +5.48 | +0.66 | +6.62 | 65 |
| Epithelial cells | −1.49 | −15.29 | +2.37 | −3.29 | 131 |
| Other | −2.71 | −11.81 | +0.14 | −4.52 | 164 |
| Myeloid cells | −15.46 | −13.43 | −4.66 | −10.12 | 62 |
| B and plasma cells | −16.13 | −24.81 | −5.30 | −14.75 | 32 |
| Significant categories (BH 5%) | 506 | 600 | 375 | 518 | (of 656) |
| Overall median $\lvert\Delta\rvert$ (rep. SD) | 10.39 | 18.04 | 4.75 | 8.99 | |
| *Three-cohort EV−Cell T/NK sensitivity (77 T/NK labels; parenthetical counts are BH discoveries / 656)* | | | | | |
| Cohort | Full slots | Full T/NK (BH/656) | Common slots | Common T/NK (BH/656) | |
| Bladder (6 lines, dUC) | 455 | −8.41 (478) | 27 | −2.96 (244) | |
| Colorectal (3 lines, dUC) | 266 | −5.12 (4) | 27 | +5.59 (5) | |
| AML (MOLM-14, SEC) | 62 | +11.04 (506) | 27 | +14.83 (539) | |
| *Organotropic MDA-MB-231 breast EV sublines (PXD015210; $n = 3$ per subline; 878 genes)* | | | | | |
| Subline | Tropism | Mean PC1 | Core-EV rank ($m_s$) | Mean genes | |
| 1833 | Bone-tropic | +2.69 | 0.777 | 744 | |
| 4173 | Lung-tropic | +2.82 | 0.769 | 740 | |
| 4175 | Lung-tropic | +2.11 | 0.830 | 684 | |
| Parental MDA-MB-231 | Parental | −2.47 | 0.669 | 555 | |
| 231BR (Yoneda) | Brain-tropic | −2.37 | 0.558 | 554 | |
| 831 | Brain-tropic | −2.78 | 0.580 | 554 | |
| *PC1 variance decomposition (18 runs, 878 centered gene ranks; TableS14_variance_decomposition.csv)* | | | | | |
| PC1: 41.99% (non-marker 862 genes: 41.50%, $r = 0.888$); depth alone: 41.06% ($r = 0.986$ with PC1);<br>16-marker rank alone: 35.28% ($r = 0.900$); joint: 49.07% (13.79% depth, 8.01% marker, 27.27% shared);<br>random 16-gene panels with $\lvert r(\mathrm{PC1})\rvert \geq$ canonical panel: 2,230/5,000 (44.6%). | | | | | |

##### S6.2 EVs from multiple tumor cell lines, matched lung-adenocarcinoma TME, and serum-free surgical explants (PXD018301)

Across PRIDE PXD018301 (Hoshino et al., 2020), cell-line EV runs with $\geq 500$ detected proteins were converted to within-sample percentile ranks (zero for non-detections), averaged per deposit label (108 profiles, with median detection depth recorded per label), filtered to annotated tumor deposits of high or medium confidence (59 deposit profiles), and collapsed by canonical cell-line identifier into EVs from 56 distinct tumor cell lines (including 16 core epithelial carcinoma lines, 7 human non-small-cell lung carcinoma lines [H1975, H358, H2228, H1650, H292, A549, PC-9], and 52 distinct non-hematopoietic solid-tumor cell lines) alongside 11 non-tumor primary or immortalized human sender profiles. For the healthy-atlas comparison (DataS7_hoshino_tumor_vs_nontumor.csv), the LR compatibility score ($Z$) was computed on observed non-negative bovine-excluded ranks (800 eligible interactions) and evaluated by score-level ordinary least-squares regression adjusting linearly for core-EV marker rank ($m_s$, mean rank across the 10 non-bovine canonical core-EV markers) across distinct cell lines (collapsing repeated `N253_*` and `N274_*` non-tumor profiles from 11 profiles to 8 distinct non-tumor sources preserves adjusted differential compatibility $\Delta Z$ across all 656 categories at Spearman $\rho = +0.994$, including CNS macrophage $+2.89$ [$p = 2.1 \times 10^{-5}$], microglia $+2.03$ [$p = 2.3 \times 10^{-4}$], and Kupffer cell $+1.90$ [$p = 1.3 \times 10^{-3}$]). Directly contrasting each sender's mean score across 20 macrophage-related labels minus its mean across 33 endothelial labels across the 52 solid-tumor lines versus 11 controls gives an adjusted difference of $+2.754$ ($p = 2.11 \times 10^{-5}$). Matched lung-TME comparisons (DataS7b_luad_tme_engagement.csv) evaluated EVs from the seven lung carcinoma cell lines against the 11 non-tumor senders across the 47 lung-tissue lung-adenocarcinoma Census groups under both unadjusted two-sample $t$ tests (26/47 BH discoveries: 13 gains, 13 losses) and the aligned OLS model adjusting for $m_s$ (df $= 15$; 2/47 BH discoveries, both negative: lymphatic vessel endothelial cell $-1.92$ and tracheobronchial smooth muscle $-3.28$, both $q = 0.043$; unadjusted/adjusted Spearman $\rho = +0.953$ and $42/47 = 89.4\%$ sign agreement, with sign changes on bronchus fibroblast of lung, epithelial cell of lung, fibroblast, fibroblast of lung, and mesothelial cell; Table S15). In the same 7-versus-11 cell-line comparison on the healthy-lung reference (191 lung cell types), NK cells ($+7.73$, $p = 0.0020$, $q = 0.0096$) and $CD8^+$ $\alpha\beta$ T cells ($+7.22$, $p = 0.0093$, $q = 0.019$) already pass BH with positive HLA-E–CD94/NKG2A and PVR/NECTIN2–TIGIT contributions. For the surgical tissue-explant analysis (DataS8_surgical_explant_tme.csv), 14 patients had matched resected lung adenocarcinoma and adjacent non-malignant lung tissue explants conditioned in serum-free RPMI medium (six pairs in batch MS183871QEp_Goncalo_Lyden: 53_tumor/53_normal, 55_tumor/55_normal, 57_tumor/57_normal, 58_tumor/58_normal, 60_tumor/60_normal, and 62_tumor/62_normal, plus eight pairs in batch MS184454QEp_Goncalo_Lyden: 127_T_b/127_CN_b, 128_T_b/128_CN_b, 130_T_c/130_CN_b, 131_T_b/131_CN_b, 135_T/135_CN, 137_T/137_CN, 141_T/141_CN, and 142_T/142_CN), evaluated on signed two-way centered LR log-specificity ($S$) summarized by Cohen's $d_z$ (mean 2,119 detected proteins in tumor versus 2,052 in adjacent normal; 0/47 pass BH; three-macrophage versus six-endothelial contrast $d_z = +0.533$, 9/14 positive, $p = 0.0675$; Table S15). Crucially, `PVR` and `NECTIN2` had 0/14 positive tumor and 0/14 positive adjacent-normal detections (0/28 total before serum masking; explant_detection.csv), and explant NK ($q = 0.477$) and $CD8^+$ T-cell ($q = 0.554$) shifts were non-significant. In the shallow single-batch plasma EV cohort (18 runs total, median 328.5 detected proteins; 16 tested runs comparing 13 mesothelioma versus 3 healthy control samples, median 346.5 detected proteins, plus 2 asbestos-exposed non-mesothelioma runs), excluding the 642 bovine-reference symbols reduced nominal 5% BH discoveries from 9 to 0 ($\min q = 0.610$) under an equal-variance $t$ test and from 7 ($\min q = 1.8 \times 10^{-4}$) to 4 ($\min q = 0.039$; kidney proximal convoluted tubule epithelial cell, microglial cell, myelocyte, and pancreatic D cell, with only pancreatic D cell shared pre- and post-mask) under Welch's unequal-variance $t$ test (plasma_flip_mesothelioma_vs_control.csv).

Table S15: **Multi-tumor healthy-atlas contrasts, lung-tissue LUAD TME contrasts, and paired surgical lung-explant effects (Hoshino cohorts, PRIDE PXD018301).** Top: core-EV-marker-adjusted OLS differential compatibility ($\Delta Z$) comparing EVs from 56 distinct tumor cell lines (and 16 core epithelial carcinoma lines) against 11 non-tumor senders across healthy CELLxGENE categories (800 observed-rank bovine-excluded pairs; Bonferroni threshold $p < 7.6 \times 10^{-5}$; direct 52-solid-line 20-macrophage minus 33-endothelial contrast $+2.75$, $p = 2.1 \times 10^{-5}$). Middle: EVs from 7 NSCLC cell lines versus 11 non-tumor senders across the 47 lung-tissue LUAD TME cell types (26/47 unadjusted BH; 2/47 core-EV-adjusted BH; 89.4% sign agreement). Bottom: paired within-patient specificity shifts ($\Delta S$ and Cohen's $d_z$) across 14 serum-free surgical lung-adenocarcinoma versus adjacent-normal explants (0/47 BH; `PVR` and `NECTIN2` undetected in all 28 explants).

| *Healthy Census atlas: EVs from 56 tumor cell lines (raw mean vs 11 non-tumor) & 16 core carcinomas* | | | | |
| --- | --- | --- | --- | --- |
| Recipient category | Raw means | Adj. $\Delta Z$ (56 vs 11) | $p$ (56 vs 11) | Adj. $\Delta Z$ ($p$, 16 vs 11) |
| Central nervous system macrophage | $+1.10$ vs $-1.63$ | $+3.07$ | $5.4 \times 10^{-7}$ | $+3.50$ ($5.1 \times 10^{-4}$) |
| Microglial cell | $+0.71$ vs $-0.91$ | $+2.04$ | $3.2 \times 10^{-5}$ | $+1.94$ (0.0095) |
| Kupffer cell | $+0.51$ vs $-1.25$ | $+2.10$ | $6.8 \times 10^{-5}$ | $+3.80$ ($1.4 \times 10^{-4}$) |
| Macrophage | $+0.28$ vs $-0.51$ | $+1.03$ | 0.0063 | $+2.15$ (0.0016) |
| Neutrophil | $+0.13$ vs $-0.96$ | $+0.95$ | 0.021 | $+2.35$ ($3.9 \times 10^{-4}$) |
| Lymphatic endothelial cell | $-0.77$ vs $+1.75$ | $-2.21$ | $1.7 \times 10^{-4}$ | $-3.73$ ($2.5 \times 10^{-4}$) |
| Endothelial cell | $-0.45$ vs $+1.22$ | $-1.40$ | 0.0045 | $-2.65$ (0.0028) |
| Blood vessel endothelial cell | $-0.22$ vs $+1.01$ | $-0.88$ | 0.062 | $-2.17$ (0.0086) |
| Fibroblast | $+0.70$ vs $-0.34$ | $+1.50$ | 0.0092 | $+0.56$ (0.58) |
| *Matched lung-tissue LUAD TME (47 cell types; 7 NSCLC lines vs 11 non-tumor senders)* | | | | |
| TME category | Raw means ($Z$) | Unadj. $\Delta Z$ ($p$; $q$) | Core-EV $\Delta Z$ | Adj. $p$ ($q$) |
| Natural killer cell | $+4.99$ vs $-2.40$ | $+7.39$ (0.0022; 0.0079) | $+6.74$ | 0.047 (0.125) |
| $CD8^+$ $\alpha\beta$ T cell | $+4.75$ vs $-1.97$ | $+6.72$ (0.0050; 0.014) | $+5.39$ | 0.107 (0.194) |
| Conventional dendritic cell | $+2.90$ vs $-1.13$ | $+4.03$ (0.0093; 0.021) | $+5.95$ | 0.0092 (0.067) |
| Regulatory T cell | $+2.11$ vs $-1.19$ | $+3.31$ ($9.8 \times 10^{-4}$; 0.0057) | $+3.44$ | 0.016 (0.085) |
| $CD4^+$ $\alpha\beta$ T cell | $+2.06$ vs $-0.62$ | $+2.67$ (0.0057; 0.015) | $+2.08$ | 0.12 (0.22) |
| Classical monocyte | $+0.96$ vs $-0.68$ | $+1.63$ (0.042; 0.063) | $+2.07$ | 0.086 (0.17) |
| Pulmonary artery endothelial cell | $-0.82$ vs $+0.92$ | $-1.74$ ($8.7 \times 10^{-4}$; 0.0057) | $-1.48$ | 0.037 (0.12) |
| Lymphatic endothelial cell | $-1.15$ vs $+0.97$ | $-2.12$ ($7.3 \times 10^{-6}$; $3.4 \times 10^{-4}$) | $-1.92$ | 0.0016 (0.043) |
| Tracheobronchial smooth muscle | $-0.91$ vs $+1.35$ | $-2.26$ (0.0019; 0.0079) | $-3.28$ | 0.0018 (0.043) |
| *Paired serum-free surgical lung explants ($n = 14$ patients; exploratory LR log-specificity S on 47 TME types)* | | | | |
| TME category | Mean $\Delta S$ | Cohen's $d_z$ | Patients $> 0$ | Nominal $p$ (BH $q$) |
| Elicited macrophage | $+0.15$ | $+0.64$ | 12/14 | 0.032 (0.33) |
| B cell | $+0.18$ | $+0.58$ | 9/14 | 0.048 (0.33) |
| Conventional dendritic cell | $+0.20$ | $+0.57$ | 12/14 | 0.051 (0.33) |
| Alveolar macrophage | $+0.10$ | $+0.56$ | 10/14 | 0.055 (0.33) |
| Natural killer cell | $+0.11$ | $+0.31$ | 9/14 | 0.264 (0.48) |
| $CD8^+$ $\alpha\beta$ T cell | $+0.09$ | $+0.25$ | 9/14 | 0.361 (0.55) |
| Blood vessel endothelial cell | $-0.07$ | $-0.51$ | 5/14 | 0.080 (0.33) |
| Vein endothelial cell | $-0.17$ | $-0.56$ | 5/14 | 0.055 (0.33) |
| Pulmonary artery endothelial cell | $-0.13$ | $-0.60$ | 4/14 | 0.042 (0.33) |
| Alveolar type 1 fibroblast cell | $-0.16$ | $-0.62$ | 4/14 | 0.037 (0.33) |

##### S6.3 Primary FASTA curation and quality-control (QC) filtering of primary human T-cell EVs (PXD075986)

PRIDE PXD075986 (Hu et al., 2026) deposits two processed Proteome Discoverer spreadsheets: MS238258LUM_Mengying_Lyden.xlsx and MS227362_Mengying_Lyden.xlsx, alongside a community-generated SDRF file (PXD075986_community_annotated.sdrf.tsv) that labeled `MS227362` as human whole-cell lysate. Direct inspection of the embedded search parameter tables (`params` sheet in `MS227362`; `Parameters` sheet in `MS238258LUM`) established that `MS227362` was searched against MOUSE_CON_20200306.fasta (1,260 of 1,261 protein descriptions carrying `OS=Mus musculus`) and represents murine activated versus non-activated T-cell EVs ($n = 2$ per group), whereas `MS238258LUM` was searched against HUMAN_062722.fasta and represents primary human anti-CD3/CD28-plus-IL-2-activated (`hATexo1..4`) and non-activated (`hNTexo1..4`) pan-T-cell EVs ($n = 4$ runs per group). Retaining non-contaminant `OS=Homo sapiens` rows with $\geq 2$ unique peptides yielded 1,314 human gene symbols. Quality-control (QC) filtering across nine expected T-cell and core-EV markers flagged `hATexo1` (249 retained human genes out of 332 positive-abundance rows on the `Filtered` worksheet, versus 18,222 positive rows on the `Unfiltered` worksheet; absence of all nine preset markers HLA-A, B2M, CD3E, ITGAL, ITGB2, GZMB, PDCD6IP, SDCBP, and CD81), leaving seven QC-passing runs (`hATexo2..4` and `hNTexo1..4`) that expressed HLA-A, CD3E, and PDCD6IP in all seven runs and ITGB2 in six of seven. Across activated versus non-activated T-cell EVs, mean within-sample percentile ranks rose for GZMB (0.94 in QC-passing activated EVs [0.70 across all four activated runs] versus 0.23 in non-activated EVs), CD2 (0.89 versus 0.32), ITGAL (0.86 versus 0.36), ITGB2 (0.89 versus 0.51), ICAM1 (0.77 versus 0.17), and B2M (0.96 versus 0.44). In complementary receptor-docking mode ($R_s \leftrightarrow L_h$), conventional dendritic cells ranked 17th of 656 categories overall across the seven QC-passing runs ($Z = +6.60$ versus $-0.14$ across 52 Hoshino solid-tumor lines, between-study BH $q = 0.021$, where study and sender lineage coincide; primary ligand-signaling mode $L_s \rightarrow R_h$ also confirmed predicted dendritic-cell enrichment, Table S16). Excluding `hATexo1` prior to interaction eligibility and two-way sender standardization across a complete 115-profile refit (108 Hoshino EV profiles plus 7 QC-passing T-cell EV runs) retained the exact same 750 receptor-docking and 819 ligand-signaling pairs and preserved seven-run $Z$ rank ordering closely ($\rho = 0.99999$ docking, $\rho = 0.99997$ signaling; Table S16). Across the seven QC-passing runs, anti-CD3/CD28-plus-IL-2 TCR activation increased predicted conventional dendritic-cell LR compatibility in receptor-docking mode by $+7.21$ $Z$-units ($+10.72$ versus $+3.51$, equivalent to 1.91 observed pooled run SDs; Welch $p = 0.049$ in both fixed and refitted seven-run calibrations, atlas-wide $q = 0.169$, exact 3-of-7 label-permutation $p = 3/35 = 0.086$; 3.69-fold higher uncentered LR availability $A$, 0.0057 versus 0.0016, Welch $p = 0.037$), compared with $+4.88$ $Z$-units ($+8.39$ versus $+3.51$, Welch $p = 0.197$; 2.8-fold higher $A$, Welch $p = 0.19$) in the all-eight-run sensitivity analysis (Table S16 and DataS9_primary_human_tcell_ev.csv). Activated runs averaged 961.7 detected genes versus 472.0 in resting runs; adjusting for raw detected-gene count attenuated the activation contrast to $+3.23$ $Z$-units ($p = 0.555$). Moreover, because `ITGB2` is removed by the 642-symbol bovine-serum mask, the complete `ITGAL+ITGB2` (LFA-1) docking complex has zero eligible slots; omitting the single remaining `ITGAL-ICAM1` slot gave $+7.26$ ($p = 0.049$), whereas omitting the 13 `CD4` docking slots reduced the contrast to $+2.79$ ($p = 0.028$; tcell_dc_docking_sensitivity.csv).

Table S16: **Primary human T-cell EV predicted receptor-docking and ligand-signaling compatibility against EVs from 52 solid-tumor cell lines and across TCR activation states (Hu cohort, PRIDE PXD075986).** Two-sided Welch's $t$-test summaries across 750 receptor-docking pairs ($R_s \leftrightarrow L_h$) and 819 ligand-signaling pairs ($L_s \rightarrow R_h$), reported for the seven QC-passing runs under fixed 116-profile calibration, the complete 115-profile seven-run refit (`hATexo1` excluded before eligibility and standardization), and the all-eight-run sensitivity analysis, together with conventional dendritic-cell slot-ablation and depth-adjustment sensitivities (bottom; tcell_dc_docking_sensitivity.csv).

| *Primary human T-cell EVs versus EVs from 52 solid-tumor cell lines (study and lineage coincide)* | | | | | |
|---|---|---|---|---|---|
| Mode | Recipient category | Fixed-7 vs Tum. ($p$) | Refit-7 $Z$ ($p$) | All-8 $Z$ ($p$) | 7-run $S$ vs Tum. [illegible] |
| Dock | Conventional dendritic cell | +6.60 vs −0.14 (0.014) | +6.60 (0.014) | +5.95 (0.012) | +0.74 vs −0.02 (0.00[illegible] |
| Dock | Total dendritic cell | +5.43 vs −0.05 (0.013) | +5.43 (0.013) | +4.93 (0.011) | +0.55 vs −0.02 (0.00[illegible] |
| Dock | Plasmacytoid dendritic cell | +5.09 vs +0.11 (0.0067) | +5.09 (0.0067) | +4.77 (0.0040) | +0.46 vs +0.03 (0.0[illegible] |
| Dock | B cell | +5.29 vs −0.07 (0.0017) | +5.30 (0.0017) | +4.98 ($8.8 \times 10^{-4}$) | +0.58 vs −0.003 (0.00[illegible] |
| Dock | Macrophage | +2.73 vs −0.13 (0.021) | +2.73 (0.021) | +2.43 (0.020) | +0.26 vs −0.08 (4.0 × 10[illegible] |
| Dock | Classical monocyte | +1.89 vs +0.03 (0.011) | +1.89 (0.011) | +1.68 (0.013) | +0.31 vs −0.004 (8.1 × 10[illegible] |
| Dock | Fibroblast | −1.85 vs −0.69 (0.0093) | −1.85 (0.0096) | −1.93 (0.0028) | −0.06 vs −0.12 (0.[illegible] |
| Dock | Lymphatic endothelial cell | −0.76 vs +0.14 (0.031) | −0.76 (0.031) | −0.69 (0.025) | −0.14 vs −0.02 (0.[illegible] |
| Signal | Conventional dendritic cell | +2.05 vs +0.37 ($7.0 \times 10^{-4}$) | +2.05 ($7.0 \times 10^{-4}$) | +1.85 (0.0025) | +0.28 vs +0.02 (0.0[illegible] |
| Signal | Plasmacytoid dendritic cell | +1.78 vs +0.42 (0.0014) | +1.78 (0.0014) | +1.61 (0.0055) | +0.21 vs +0.03 (0.[illegible] |
| Signal | $CD8^+$ $\alpha\beta$ T cell | +5.06 vs +0.01 (0.0063) | +5.03 (0.0064) | +3.70 (0.081) | +1.40 vs +0.02 (2.7 × 10[illegible] |
| Signal | $CD4^+$ $\alpha\beta$ T cell | +1.83 vs +0.03 (0.0011) | +1.82 (0.0011) | +1.44 (0.027) | +0.50 vs −0.02 (1.6 × 10[illegible] |
| Signal | Natural killer cell | +4.48 vs +0.19 (0.010) | +4.45 (0.010) | +3.36 (0.082) | +1.33 vs +0.03 (3.4 × 10[illegible] |
| *Activated (`hATexo`) versus non-activated (`hNTexo`) primary human T-cell EVs (docking mode)* | | | | | |
| Mode | Recipient category | Fixed-7 $\Delta Z$ (means; $p$) | Refit-7 $\Delta Z$ ($p$) | All-8 $\Delta Z$ ($p$) | $A$ fold ($p$, 7 /[illegible] |
| Dock | Conventional dendritic cell | +7.21 (10.72 vs 3.51; 0.049) | +7.21 (0.049) | +4.88 (0.20) | 3.7×/2.8× (0.037/0.[illegible] |
| Dock | Total dendritic cell | +5.84 (8.76 vs 2.92; 0.044) | +5.84 (0.044) | +4.02 (0.18) | 3.7×/2.7× (0.034/0.[illegible] |
| Dock | Macrophage | +3.56 (4.76 vs 1.20; 0.033) | +3.56 (0.033) | +2.44 (0.17) | 3.2×/2.4× (0.027/0.[illegible] |
| Dock | Classical monocyte | +1.99 (3.03 vs 1.04; 0.042) | +1.99 (0.041) | +1.29 (0.22) | 2.9×/2.1× (0.035/0.[illegible] |
| *Within-Hu conventional dendritic-cell docking ablation and depth sensitivity (3 activated vs 4 resting runs)* | | | | | |
| Specification | | Eligible slots | Removed | $\Delta Z$ | Two-sided [illegible] |
| All eligible slots (1.91 pooled run SDs; perm. $p = 0.086$) | | 750 | 0 | +7.21 | 0.[illegible] |
| Omit complete ITGAL+ITGB2 complex (ITGB2 serum-masked) | | 750 | 0 | +7.21 | 0.[illegible] |
| Omit single ITGAL–ICAM1 slot | | 749 | 1 | +7.26 | 0.[illegible] |
| Omit 13 CD4 docking slots | | 737 | 13 | +2.79 | 0.[illegible] |
| Adjust for detected-gene count (962 vs 472 genes) | | 750 | 0 | +3.23 | 0.[illegible] |
| Include all eight runs (`hATexo1` restored) | | 750 | 0 | +4.88 | 0.[illegible] |

Table S17: **Frozen-reference single-sample portability (`evchat_score_new_sample`) and deduplicated degree-balanced ligand baseline concordance.** Top three rows evaluate the frozen 108-profile Hoshino human EV sender reference paired with the 2,113-group healthy CELLxGENE Census ($P = 799$ non-degenerate signaling slots). Bottom three rows compare EVChat uncentered LR availability ($A$) and LR compatibility ($Z$) scores against the deduplicated degree-balanced ligand baseline ($B$ and $Z_{\text{bal}}$, Equation S11; $|U| = 109$ unique sender ligands across 451 deduplicated pairs in Lourenço bladder).

| Portability or baseline check | Cohort | Slots / ligands | Spearman $\rho$ | Same sign | BH 5% / max $\lvert\Delta\rvert$ |
|---|---|---|---|---|---|
| Single-sample vs 36-sample batch invariance | Bladder (`253J_EV_0`) | 799 slots | +1.000 | 100.0% | $6.7 \times 10^{-15}$ |
| Frozen Hoshino-108 $Z$ vs within-cohort $Z$ (EV−cell) | Bladder (6 lines) | 799 slots | +0.940 | 91.6% | 392/656 |
| Frozen Hoshino-108 $Z$ vs within-cohort $Z$ (EV−cell) | Colorectal (3 lines) | 799 slots | +0.717 | 73.3% | 0/656 |
| Degree-balanced $B_{sh}$ vs EVChat $A_{sh}$ (per-sample) | Bladder (36 runs) | 109 ligands | +0.923 | — | 312/656 |
| Degree-balanced $B_{sh}$ vs EVChat $A_{sh}$ (EV−cell) | Bladder (6 lines) | 109 ligands | +0.889 | 93.3% | 312/656 |
| Standardized $Z_{\text{bal},sh}$ vs EVChat $Z_{sh}$ (EV−cell) | Bladder (6 lines) | 109 ligands | +0.855 | 86.1% | 439/656 |

##### S6.4 Tiered bovine-serum sensitivity, per-tier continuous sweep, and endogenous ITGB2 verification

Because binary exclusion of all 642 symbols in Morales-Sanfrutos et al. (2026) collapses dual-species detections onto bare human gene symbols, it removes both soluble serum carryover and conserved endogenous vesicular or immune-receptor proteins—notably seven canonical core-EV markers (`CD9`, `CD63`, `SDCBP`, `FLOT1`, `FLOT2`, `HSP90AB1`, and `MSN`) and the leukocyte $\beta_2$ integrin subunit `ITGB2` (part of LFA-1). To evaluate sensitivity to this trade-off without altering primary verified estimates, we partitioned the 642 symbols using UniProt membrane topology into **Tier 1** (538 catalog symbols lacking a UniProt transmembrane or GPI-anchor annotation and outside the core-EV panel; 35 in CellChatDB) and **Tier 2** (104 conserved transmembrane/GPI receptors and canonical core-EV markers; 29 in CellChatDB, including `ITGB2` and all seven overlapping core-EV markers; tiered_bovine_partition.csv).

On uncentered LR availability, we evaluated a per-tier continuous sensitivity sweep

$$A_{sh}(\gamma_1, \gamma_2) = \frac{\sum_{p=1}^{P} w_p(\gamma_1, \gamma_2)\, \lambda_{sp}\, \eta_{hp}^{+}}{\sum_{p=1}^{P} w_p(\gamma_1, \gamma_2)}, \tag{S12}$$

where $w_p = 1$ for unflagged pairs, $w_p = 1 - \gamma_1$ if any sender subunit lies in Tier 1, and $w_p = 1 - \gamma_2$ if any sender subunit lies in Tier 2 (and none in Tier 1), smoothly connecting unmasked $A$ ($\gamma_1 = \gamma_2 = 0$) to full binary exclusion ($\gamma_1 = \gamma_2 = 1$; tiered_bovine_gamma_sweep.csv and Figure S1). In Lourenço bladder EV-versus-cell comparisons, masking Tier 1 alone ($\gamma_1 = 1, \gamma_2 = 0$) accounted for essentially the entire shift from unmasked $A$ ($\rho = 0.948$, 9 sign changes), whereas masking Tier 2 alone ($\gamma_1 = 0, \gamma_2 = 1$) produced zero sign changes ($\rho = 0.999$).

In the Hu primary human T-cell EV workbook (MS238258LUM_Mengying_Lyden.xlsx), direct sequence comparison of the 34 distinct reported `ITGB2` peptides against human (`hsa:3689`) and bovine (`bta:281877`) orthologs (treating leucine and isoleucine as indistinguishable) confirmed 20 human-specific peptides differing from bovine `ITGB2` (18 at PEP $\leq 0.01$, detected across all three QC-passing activated runs and two resting runs; hu_itgb2_peptide_provenance.csv). We then re-ran native $Z$ docking across all five sender policies (Table S18 and Figure S1C): full 642-symbol exclusion (750 pairs), restoring `ITGB2` alone (757 pairs), an optional donor-aware filter (`donor_aware_bovine_mask`) rescuing Tier-2 genes expressed in CELLxGENE donor T cells at $\geq 0.1 \log(1 + \mathrm{CP10K})$ (where CP10K denotes counts per 10,000 transcripts), retaining all 104 Tier-2 proteins (1,032 pairs), and unmasked scoring (1,033 pairs). In T cells, the donor-aware filter rescued 18 Tier-2 LR genes (including `ITGB2`, `PTPRC`, `CD48`, `SPN`, and `CD55`) while keeping soluble serum proteins (`F2`, `C3`, `VTN`, `COMP`, `THBS1`, and `FN1`) masked (951 pairs, $\Delta Z = +6.02$, $p = 0.067$). Across every policy that restores the complete `ITGAL+ITGB2` (LFA-1) complex, the 13 `CD4` docking pairs still dominated the predicted conventional dendritic-cell activation contrast (additive $\Delta Z = +5.12$ versus $+0.025$ under `ITGB2` restoration, and $+4.78$ versus $+0.027$ under donor-aware filtering). Applying the same donor-aware filter to urothelial cells rescued 11 Tier-2 LR genes (462 bladder pairs, 500/656 BH hits, Heck $\rho = +0.76$; donor_aware_bovine_rescued_genes.csv). As a biological boundary check, hepatocytes express `ALB`, `F2`, `C3`, `VTN`, and `APOA1` above threshold when all tiers are eligible, confirming that liver- or plasma-derived EVs still require species-resolved peptide filtering. Likewise, across the 108 Hoshino profiles, the full 17-marker and non-bovine 10-marker core-EV scores correlated at $r = 0.931$ and yielded concordant solid-tumor macrophage-over-endothelium shifts ($\Delta Z = +2.64$, $p = 8.7 \times 10^{-5}$ versus $+2.75$, $p = 2.1 \times 10^{-5}$).

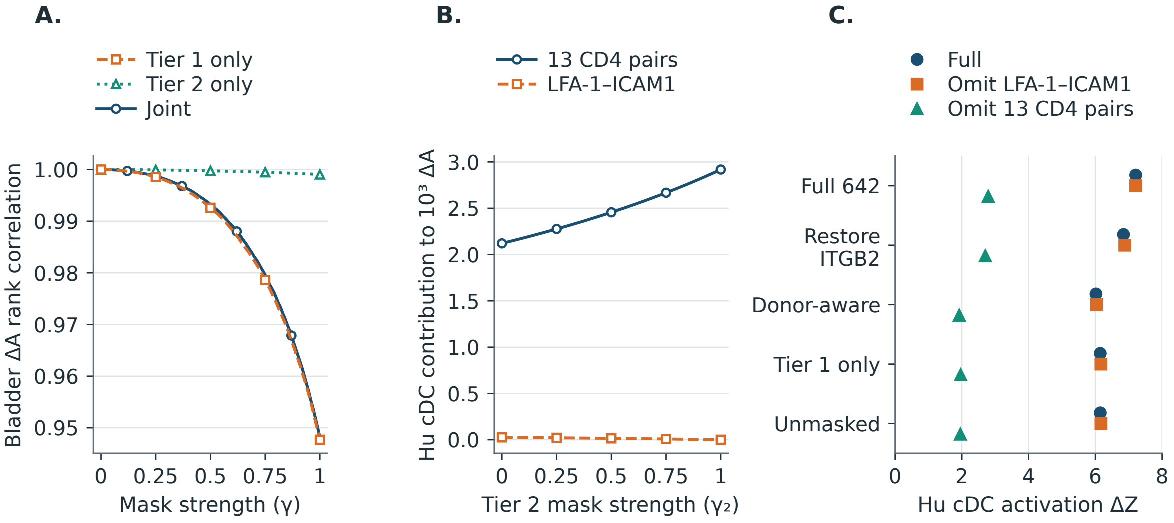

Figure S1: **Per-tier continuous bovine-serum sensitivity sweep and native-$Z$ docking robustness across sender-masking policies.** **A.** Lourenço bladder EV-versus-cell raw availability ($A$) shift rank correlation relative to unmasked scoring across mask strength $\gamma \in [0,1]$ for Tier 1 only (soluble serum/ECM, orange squares), Tier 2 only (conserved membrane receptors and core-EV markers, teal triangles; zero sign flips), and joint masking (navy circles). **B.** Hu primary human T-cell EV activated-versus-resting conventional dendritic-cell availability contributions ($10^3\,\Delta A$) for the 13 CD4 docking pairs (navy circles) versus complete LFA-1–ICAM1 (orange squares) across Tier-2 mask strength $\gamma_2 \in [0,1]$ with Tier 1 masked ($\gamma_1 = 1$). **C.** Native-$Z$ conventional dendritic-cell activation contrast ($\Delta Z$) across all five sender-masking policies (Full 642 excluded, Restore ITGB2 alone, Donor-aware T-cell filter, Tier 1 only excluded, and Unmasked), comparing full-panel scores (navy circles), omitting complete LFA-1–ICAM1 (orange squares), and omitting the 13 CD4 docking pairs (teal triangles).

Table S18: **Native-$Z$ sensitivity across tiered and donor-aware bovine-serum exclusion policies.** Comparison of full 642-symbol exclusion, `ITGB2` restoration (641 excluded), donor-aware CELLxGENE Tier-2 rescue (18 LR genes rescued for T cells, 11 for urothelial cells), Tier-1-only exclusion (538 excluded; all 104 Tier-2 membrane/core-EV proteins retained), and unmasked scoring across Hu primary human T-cell EV conventional dendritic-cell docking, Lourenço bladder EV-versus-cell contrasts, and Hoshino 52 solid-tumor versus 11 non-tumor macrophage-over-endothelium contrasts (tiered_bovine_native_Z_sensitivity.csv).

| Sender policy (excl.) | Hu pairs | Hu cDC $\Delta Z$ | Omit LFA-1 | Omit 13 CD4 | Bladder BH/656 | Heck $\rho$ | Hoshino 17m / 10m $\Delta Z$ |
|---|---|---|---|---|---|---|---|
| Full 642 excluded (642) | 750 | +7.21 | +7.21 | +2.79 | 478 (73%) | +0.77 | +2.64 / +2.75 |
| Restore ITGB2 (641) | 757 | +6.84 | +6.88 | +2.70 | 478 (73%) | +0.77 | +2.64 / +2.75 |
| Donor-aware (T / uro.) | 951 | +6.02 | +6.04 | +1.92 | 500 (76%) | +0.76 | — |
| Tier 1 only (538) | 1,032 | +6.15 | +6.17 | +1.96 | 486 (74%) | +0.75 | +2.83 / +2.97 |
| Unmasked (0) | 1,033 | +6.15 | +6.17 | +1.96 | 458 (70%) | +0.83 | +2.46 / +2.70 |

### S7 Supplementary data files

- `DataS1_per_label_effects.csv` – per-category contrasts, line-specific contrasts, between-line standard deviations, pooled replicate SDs, EV communication shifts ($\Delta$), test statistics, degrees of freedom, raw and adjusted $p$ values across the primary source-complete bladder and colorectal analyses, both LR compatibility ($Z$) and signed LR log-specificity ($S$) scores, both interaction sets, and the first depth-matched run.

- `DataS2_interactions_*.csv` – the retained bladder interactions for each set, with their classes, pathways and subunits.

- `DataS3_bovine_reference_gene_list.csv` and DataS3_bovine_serum_homolog_mask_642.tsv – the 642 human ortholog symbols of the experimental bovine serum carryover catalog.

- `DataS4_recipient_reference_provenance.csv` – dataset, assay and ontology summaries, donor counts (computed on eligible cells prior to the 300-cell cap), and sampled cell counts for all 2,113 healthy recipient groups.

- `DataS5_ligand_contributions.csv` – per-ligand contrast contributions and leave-one-ligand-out refits across the 14 bladder recipient groups.

- DataS6_blochl_sec_hematopoietic.csv – replicate-paired per-category contrasts and $p$ values for SEC-purified human AML EVs versus parent MOLM-14 suspension cells and conditioned medium (PXD061404).

- DataS7_hoshino_tumor_vs_nontumor.csv and DataS7b_luad_tme_engagement.csv – score-level core-EV-adjusted differential compatibility ($\Delta Z$) contrasts for EVs from 56 tumor cell lines (against both 11 non-tumor profiles and 8 collapsed non-tumor sources) across 656 healthy cell types, plus both unadjusted and core-EV-adjusted lung-carcinoma EV contrasts across 47 lung-tissue LUAD TME cell types (PXD018301).

- DataS8_surgical_explant_tme.csv – within-patient paired surgical lung-adenocarcinoma versus adjacent-normal tissue-explant EV contrasts across 47 lung-tissue LUAD TME cell types ($n = 14$ patients, serum-free medium).

- DataS9_primary_human_tcell_ev.csv – primary human non-activated and activated T-cell EV ligand-signaling ($L_s \rightarrow R_h$) and receptor-docking ($R_s \leftrightarrow L_h$) LR compatibility scores across fixed 116-profile seven-run QC-passing, complete 115-profile seven-run refit, and all-eight-run sensitivity specifications, plus comparisons against EVs from 52 distinct solid-tumor cell lines (PXD075986).

- provenance/sample_ledger.csv and provenance/filter_ledger_stepwise.csv – unified sample provenance ledger across all analyzed cohorts and stepwise row/abundance filter reconciliation ledgers.

- frozen_reference_calibration.npz, frozen_reference_manifest.json, frozen_reference_interactions.tsv, and TableS17_portability_and_baseline.csv – locked Hoshino-108 $\times$ healthy Census reference archive for `evchat_score_new_sample` and concordance benchmarks against within-cohort calibration and the degree-balanced ligand baseline.

- `TableS5_downsampling_runs.csv` – the twenty depth-matched runs as tabulated in Table S5.

- `TableS6_ligand_ranks.csv` – every detected CellChatDB ligand with its mean within-sample rank in each sample type and its membership in the external bovine reference list.

- `TableS7_depth_per_sample.csv` – proteins detected in every sample of both deposits.

- `TableS14_core_vesicle_pc1.csv` and rodrigues_organotropism_checks.csv – per-sample full and non-marker PC1 scores, canonical core-EV marker ranks ($m_s$), detected protein counts, and run-level ($n = 18$) alongside subline-level ($n = 6$) organotropism checks in PXD015210.

EV-TRACK Consortium, Jan Van Deun, Pieter Mestdagh, Patrizia Agostinis, Özden Akay, Sushma Anand, Jasper Anckaert, Zoraida Andreu Martinez, Tine Baetens, Els Beghein, Laurence Bertier, Geert Berx, Janneke Boere, Stephanie Boukouris, Michel Bremer, Dominik Buschmann, James B Byrd, Clara Casert, Lesley Cheng, Anna Cmoch, Delphine Daveloose, Eva De Smedt, Seyma Demirsoy, Victoria Depoorter, Bert Dhondt, Tom A P Driedonks, Aleksandra Dudek, Abdou Elsharawy, Ilaria Floris, Andrew D Foers, Kathrin Gärtner, Abhishek D Garg, Edward Geeurickx, Jan Gettemans, Farzaneh Ghazavi, Bernd Giebel, Tom Groot Kormelink, Grace Hancock, Hetty Helsmoortel, Andrew F Hill, Vincent Hyenne, Hina Kalra, David Kim, Joanna Kowal, Sandra Kraemer, Petra Leidinger, Carina Leonelli, Yaxuan Liang, Lien Lippens, Shu Liu, Alessandra Lo Cicero, Shaun Martin, Suresh Mathivanan, Prabhu Mathiyalagan, Támas Matusek, Gloria Milani, Marta Monguió-Tortajada, Liselot M Mus, Dillon C Muth, Andrea Németh, Esther N M Nolte-’t Hoen, Lorraine O’Driscoll, Roberta Palmulli, Michael W Pfaffl, Bjarke Primdal-Bengtson, Erminia Romano, Quentin Rousseau, Susmita Sahoo, Natalia Sampaio, Monisha Samuel, Benjamin Scicluna, Bieke Soen, Anneleen Steels, Johannes V Swinnen, Maarit Takatalo, Safia Thaminy, Clotilde Théry, Joeri Tulkens, Isabel Van Audenhove, Susanne van der Grein, Alan Van Goethem, Martijn J van Herwijnen, Guillaume Van Niel, Nadine Van Roy, Alexander R Van Vliet, Niels Vandamme, Suzanne Vanhauwaert, Glenn Vergauwen, Frederik Verweij, Annelynn Wallaert, Marca Wauben, Kenneth W Witwer, Marijke I Zonneveld, Olivier De Wever, Jo Vandesompele, and An Hendrix. EV-TRACK: transparent reporting and centralizing knowledge in extracellular vesicle research. *Nat Methods*, 14(3):228–232, 2017. doi: 10.1038/nmeth.4185.

Kathleen A. Heck, Håvard T. Lindholm, Barbara Niederdorfer, Eirini Tsirvouli, Martin Kuiper, Åsmund Flobak, Astrid Lægreid, and Liv Thommesen. Characterisation of Colorectal Cancer Cell Lines through Proteomic Profiling of Their Extracellular Vesicles. *Proteomes*, 11(1):3, 2023. doi: 10.3390/proteomes11010003.

Ayuko Hoshino, Bruno Costa-Silva, Tang-Long Shen, Gonçalo Rodrigues, Ayako Hashimoto, Milica Tesic Mark, Henrik Molina, Shinji Kohsaka, Angela Di Giannatale, Sophia Ceder, Swarnima Singh, Caitlin Williams, Nadine Soplop, Kunihiro Uryu, Lindsay Pharmer, Tari King, Linda Bojmar, Alexander E. Davies, Yonathan Ararso, Tuo Zhang, Haiying Zhang, Jonathan Hernandez, Joshua M. Weiss, Vanessa D. Dumont-Cole, Kimberly Kramer, Leonard H. Wexler, Aru Narendran, Gary K. Schwartz, John H. Healey, Per Sandstrom, Knut Jørgen Labori, Elin H. Kure, Paul M. Grandgenett, Michael A. Hollingsworth, Maria de Sousa, Sukhwinder Kaur, Maneesh Jain, Kavita Mallya, Surinder K. Batra, William R. Jarnagin, Mary S. Brady, Oystein Fodstad, Volkmar Muller, Klaus Pantel, Andy J. Minn, Mina J. Bissell, Benjamin A. Garcia, Yibin Kang, Vinagolu K. Rajasekhar, Cyrus M. Ghajar, Irina Matei, Hector Peinado, Jacqueline Bromberg, and David Lyden. Tumour exosome integrins determine organotropic metastasis. *Nature*, 527(7578): 329–335, 2015. doi: 10.1038/nature15756.

Ayuko Hoshino, Han Sang Kim, Linda Bojmar, Kofi Ennu Gyan, Michele Cioffi, Jonathan Hernandez, Constantinos P. Zambirinis, Gonçalo Rodrigues, Henrik Molina, Søren Heissel, Milica Tesic Mark, Loïc Steiner, Alberto Benito-Martin, Serena Lucotti, Angela Di Giannatale, Katharine Offer, Miho Nakajima, Caitlin Williams, Laura Nogués, Fanny A. Pelissier Vatter, Ayako Hashimoto, Alexander E. Davies, Daniela Freitas, Candia M. Kenific, Yonathan Ararso, Weston Buehring, Pernille Lauritzen, Yusuke Ogitani, Kei Sugiura, Naoko Takahashi, Maša Alečković, Kayleen A. Bailey, Joshua S. Jolissant, Huajuan Wang, Ashton Harris, L. Miles Schaeffer, Guillermo García-Santos, Zoe Posner, Vinod P. Balachandran, Yasmin Khakoo, G. Praveen Raju, Avigdor Scherz, Irit Sagi, Ruth Scherz-Shouval, Yosef Yarden, Moshe Oren, Mahathi Malladi, Mary Petriccione, Kevin C. De Braganca, Maria Donzelli, Cheryl Fischer, Stephanie Vitolano, Geraldine P. Wright, Lee Ganshaw, Mariel Marrano, Amina Ahmed, Joe DeStefano, Enrico Danzer, Michael H. A. Roehrl, Norman J. Lacayo, Theresa C. Vincent, Martin R. Weiser, Mary S. Brady, Paul A. Meyers, Leonard H. Wexler, Srikanth R. Ambati, Alexander J. Chou, Emily K. Slotkin, Shakeel Modak, Stephen S. Roberts, Ellen M. Basu, Daniel Diolaiti, Benjamin A. Krantz, Fatima Cardoso, Amber L. Simpson, Michael Berger, Charles M. Rudin, Diane M. Simeone, Maneesh Jain, Cyrus M. Ghajar, Surinder K. Batra, Ben Z. Stanger, Jack Bui, Kristy A. Brown, Vinagolu K. Rajasekhar, John H. Healey, Maria de Sousa, Kim Kramer, Sujit Sheth, Jeanine Baisch, Virginia Pascual, Todd E. Heaton, Michael P. La Quaglia, David J. Pisapia, Robert Schwartz, Haiying Zhang, Yuan Liu, Arti Shukla, Laurence Blavier, Yves A. DeClerck, Mark LaBarge, Mina J. Bissell, Thomas C. Caffrey, Paul M. Grandgenett, Michael A. Hollingsworth, Jacqueline Bromberg, Bruno Costa-Silva, Hector Peinado, Yibin Kang, Benjamin A. Garcia, Eileen M. O'Reilly, David Kelsen, Tanya M. Trippett, David R. Jones, Irina R. Matei, William R. Jarnagin, and David Lyden. Extracellular Vesicle and Particle Biomarkers Define Multiple Human Cancers. *Cell*, 182(4):1044–1061.e18, 2020. doi: 10.1016/j.cell.2020.07.009.

Mengying Hu, Di-Ao Liu, Inbal Wortzel, Paul Collier, Theodore M Nelson, Jonathan Foox, Guojie Zhong, Gabriel Tobias, Tetsuhiko Asao, Linda Bojmar, Candia M Kenific, Gang Wang, Simone Caielli, Zurong Wan, Sarah Qureshy, Max Reed, Richard Piszczatowski, Purnima Ravisankar, Julia A Brown, Sihan Xiong, Huajuan Wang, Pernille Lauritzen, Yael Aylon, Henrik Molina, William R Jarnagin, Moshe Oren, Ben Z Stanger, Jack Bui, Gabriele Bergers, Agnès Noël, Paul M Grandgenett, Michael A Hollingsworth, David Tuveson, Nancy Boudreau, Jacqueline Bromberg, David Kelsen, David R Jones, Laura Santambrogio, Melody Y Zeng, Virginia Pascual, Han Sang Kim, Christopher E Mason, Haiying Zhang, Irina R Matei, and David Lyden. Activated T cell extracellular vesicle DNA transfer enhances antigen presentation and anti-tumor immunity. *Cancer cell*, 44(5):965–982.e12, 2026. doi: 10.1016/j.ccell.2026.03.023.

Catarina Lourenço, Vera Constâncio, Nuno Tiago Tavares, Sara Monteiro-Reis, Rui Silva-Santos, João Lobo, Ângela Carvalho, and Carmen Jerónimo. From cell lines to the clinic: identifying a urinary BlCa-EV signature through comparative proteomics of bladder cancer lysates and extracellular vesicles. *Cell communication and signaling : CCS*, 24(1):317, 2026. doi: 10.1186/s12964-026-02868-2.

Julia Morales-Sanfrutos, Joanes Etxeberria-Ugartemendia, Orhi Barroso-Gomila, Esperanza González, Maria Sendino, Pilar Ximénez-Embún, Fernando García, Eduardo Zarzuela, Juan M Falcón-Pérez, Héctor Peinado, and Javier Muñoz. Defining the reference proteomes for small extracellular vesicles and non-vesicular components. *Nature cell biology*, 28(3):622–639, 2026. doi: 10.1038/s41556-026-01878-z.

Gonçalo Rodrigues, Ayuko Hoshino, Candia M. Kenific, Irina R. Matei, Loïc Steiner, Daniela Freitas, Han Sang Kim, Peter R. Oxley, Ilana Scandariato, Irene Casanova-Salas, Jinxiang Dai, Chaitanya R. Badwe, Brunilde Gril, Milica Tešić Mark, Brian D. Dill, Henrik Molina, Haiying Zhang, Alberto Benito-Martin, Linda Bojmar, Yonathan Ararso, Katharine Offer, Quincey LaPlant, Weston Buehring, Huajuan Wang, Xinran Jiang, Tyler M. Lu, Yuan Liu, Joshua K. Sabari, Sandra J. Shin, Navneet Narula, Paula S. Ginter, Vinagolu K. Rajasekhar, John H. Healey, Etienne Meylan, Bruno Costa-Silva, Shizhen Emily Wang, Shahin Rafii, Nasser Khaled Altorki, Charles M. Rudin, David R. Jones, Patricia S. Steeg, Héctor Peinado, Cyrus M. Ghajar, Jacqueline Bromberg, Maria de Sousa, David Pisapia, and David Lyden. Tumour exosomal CEMIP protein promotes cancer cell colonization in brain metastasis. *Nat Cell Biol*, 21(11):1403–1412, 2019. doi: 10.1038/s41556-019-0404-4.

Xin Shao, Lingqi Yu, Chengyu Li, Jingyang Qian, Xinyu Yang, Haihong Yang, Jie Liao, Xueru Fan, Xiao Xu, and Xiaohui Fan. Extracellular vesicle-derived miRNA-mediated cell-cell communication inference for single-cell transcriptomic data with miRTalk. *Genome Biol*, 26(1):95, 2025. doi: 10.1186/s13059-025-03566-x.

Estefania Torrejón, Joeri Sleegers, Rune Matthiesen, Maria Paula Macedo, Anaïs Baudot, and Rita Machado de Oliveira. EV-Net: A computational framework to model extracellular vesicles-mediated communication. *bioRxiv preprint doi:10.64898/2026.04.02.716053*, 2026.

Joshua A Welsh, Deborah C I Goberdhan, Lorraine O'Driscoll, Edit I Buzas, Cherie Blenkiron, Benedetta Bussolati, Houjian Cai, Dolores Di Vizio, Tom A P Driedonks, Uta Erdbrügger, Juan M Falcon-Perez, Qing-Ling Fu, Andrew F Hill, Metka Lenassi, Sai Kiang Lim, Mỹ G Mahoney, Sujata Mohanty, Andreas Möller, Rienk Nieuwland, Takahiro Ochiya, Susmita Sahoo, Ana C Torrecilhas, Lei Zheng, Andries Zijlstra, Sarah Abuelreich, Reem Bagabas, Paolo Bergese, Esther M Bridges, Marco Brucale, Dylan Burger, Randy P Carney, Emanuele Cocucci, Rossella Crescitelli, Edveena Hanser, Adrian L Harris, Norman J Haughey, An Hendrix, Alexander R Ivanov, Tijana Jovanovic-Talisman, Nicole A Kruh-Garcia, Vroniqa Ku'ulei-Lyn Faustino, Diego Kyburz, Cecilia Lässer, Kathleen M Lennon, Jan Lötvall, Adam L Maddox, Elena S Martens-Uzunova, Rachel R Mizenko, Lauren A Newman, Andrea Ridolfi, Eva Rohde, Tatu Rojalin, Andrew Rowland, Andras Saftics, Ursula S Sandau, Julie A Saugstad, Faezeh Shekari, Simon Swift, Dmitry Ter-Ovanesyan, Juan P Tosar, Zivile Useckaite, Francesco Valle, Zoltan Varga, Edwin van der Pol, Martijn J C van Herwijnen, Marca H M Wauben, Ann M Wehman, Sarah Williams, Andrea Zendrini, Alan J Zimmerman, MISEV Consortium, Clotilde Théry, and Kenneth W Witwer. Minimal information for studies of extracellular vesicles (MISEV2023): From basic to advanced approaches. *Journal of extracellular vesicles*, 13(2):e12404, 2024. doi: 10.1002/jev2.12404.
